# Ultrahigh-throughput screening and Low-N Machine Learning Deliver Comparable but Distinct Biocatalysts for Conjugation

**DOI:** 10.64898/2026.12.22.776246

**Authors:** Jacob F. Wardman, Yibo Wang, Keith Rickert, Marcello Marelli, Megan Rice

## Abstract

Directed evolution is a powerful approach for tailoring the properties of biocatalysts. However, conventional directed evolution workflows can be time-, labor- and resource-intensive. In recent years, ultrahigh-throughput screening (uHTS) and machine learning-assisted directed evolution (MLDE) have come to the forefront due to their ability to accelerate directed evolution efforts. These two approaches differ in that uHTS screens vast numbers of variants experimentally, whereas MLDE uses modest experimental data and *in silico* predictions to guide the search. While both methods have proven useful, their capabilities have not been compared on a common engineering task. Here, we employ these radically different approaches in a head-to-head comparison for the engineering of microbial transglutaminase (MTG) – an enzyme widely used in bioconjugation – for improved activity against a diverse set of peptide and protein targets. We found that the directed evolution campaigns arrived at distinct sets of mutations yet achieved highly comparable activity improvements, despite starting from a common library. Strikingly, our MLDE effort examined >2000-fold fewer clones compared to uHTS and enabled facile tuning of the substrate specificity of MTG through *in silico* screening. These results highlight the utility of MLDE for protein engineering, as it provides comparable results to much more extensive screening efforts while using more readily available high-throughput assays – vastly expanding the scope of proteins which can be engineered.

## Introduction

Antibody-drug conjugates (ADCs) are an important therapeutic modality for the treatment of cancer owing to their ability to selectively deliver a cytotoxic payload to tumor cells^1^. However, their efficacy can be limited by poor pharmacokinetics, insufficient stability, and off-target toxicity^1,2^. Site-specific conjugation is an important avenue for optimizing the properties of ADCs^1^. The site of conjugation can affect the targeting capabilities of the antibody, the stability of the ADC, and the exposure of the drug moiety (and thus non-specific cleavage/binding), all of which affect the potency and efficacy of these drugs^1–3^. Enzymatic bioconjugation is one approach to site-specific conjugation, offering efficient modification with a high degree of specificity under gentle conditions^1^.

Most enzymes have limited activity on native antibodies and so effective enzymatic bioconjugation often requires extensive engineering^2,4^. The most common method for directing the activity of enzymes for bioconjugation to different sites has been through integration of sequence tags that the WT enzyme is known to recognize^1,4^. However, such an approach is not without its difficulties. Foundational work by Strop *et al.* tested integration of the Q-tag (a short sequence (LLQG) which allows targeting of microbial transglutaminase from *Streptomyces mobaraensis* (MTG)) into ∼90 different sites and found that only 12 offered acceptable biophysical properties and conjugation efficiency^3^. Beyond difficulties *in vitro*, introduction of non-native sequences also raises the risk of immunogenicity and other unintended consequences for the ADC. To overcome such obstacles, there has been a push for smaller, less intrusive sequence tags that minimize disruptions to a protein’s structure and properties^5–7^. Innovative work by Fryszkowska *et al.* has shown that enzymes can be engineered to modify different sites in native proteins (that is, without any tags at all) with high specificity and activity^8^. However, these engineering campaigns can be labor- and resource-intensive with costs further compounded by a lack of reusability (i.e. a new directed evolution campaign must be conducted for each new target).

MTG is of particular interest for bioconjugation and has been widely used in ADC generation amongst other applications^9^. For ADCs, MTG is generally employed for site-specific modification of Gln residues on the antibody with a primary amine containing linker-payload. As previously noted, a common method for targeting the activity of MTG is through insertion of short amino acid sequences into the antibody^10,11^. However, WT MTG has also been shown to modify Q295 on the heavy chain (HC) of IgG1. It can carry out this modification with a wide variety of acceptors when the antibody is lacking glycosylation at the neighboring HC-N297^9^, and, as shown recently, with the native glycosylated antibody when certain positively charged peptide substrates are being conjugated^12^. There has also been work to impart MTG with broader activity for native antibodies through mutagenesis of the catalytic domain of MTG^13^, and to target other sites besides Q295 through fusion of targeting domains to MTG^14,15^. However, despite its utility, there has been limited work to enhance its activity against other native Gln in a controlled manner, and attempts at understanding its substrate specificity have provided mixed results^16^. Furthermore, engineering of MTG by directed evolution has long proven difficult as, despite multiple attempts, no work to date has achieved greater than 2-fold improvement in activity^13,16,17^.

One approach for accelerating and improving directed evolution efforts is through the use ultrahigh-throughput screening (uHTS). uHTS consists of a collection of techniques that allow for screening of libraries of >10^5^ clones in a single experiment^18^. For comparison, many conventional directed evolution campaigns will only examine 100s of clones per round of screening. The ability to screen multitudes more sequences, and combinations of mutations (which are generally difficult to examine at lower throughputs) enables rapid improvement of protein properties – often >100-fold for catalytic activities - with minimal rounds of screening^19–21^. Moreover, this large-scale exploration of sequence space allows uHTS to overcome the plateaus and highly epistatic fitness landscapes which can impede conventional directed evolution efforts^22,23^.

Machine learning (ML) has also proven to be a useful tool for protein engineering. ML-assisted directed evolution (MLDE) seeks to build and apply models of sequence-activity relationships to predict improvements *in silico*^24^. This shifts the burden from experimental screening to *in silico* exploration – generally allowing for a more thorough interrogation of sequence space compared to what can be achieved experimentally. Of particular interest and utility is low-N ML^25,26^ where, minimal experimental datasets, on the scale of 10s of clones, are used for building the ML models. Such an approach is especially useful where data is difficult to obtain at the scale required for other strategies^24^. While head-to-head comparisons are rare, in those that are available, MLDE has proven to provide comparable, if not better, results to conventional directed evolution with a substantially lower screening burden^26,27^. However, it remains an open question as to how well results from low-N MLDE compare when a much larger sequence space is explored and where many of the common pitfalls of directed evolution are avoided^23^.

Herein we show that both uHTS and low-N MLDE enable the rapid engineering of MTG. These distinct approaches yielded variants with similar activities. Such a result is remarkable as the ML-guided approach examined over 2000-fold fewer variants compared to uHTS. Moreover, the resultant hits produced by these two techniques differ greatly in terms of the identity and location of mutations. This suggests that different regions of sequence space are explored by these methods even when evolving for the same activity and being derived from the same common library. We further show that the specificity of MTG can also be tuned through MLDE even though deciphering the sequence specificity of MTG has long proven difficult^16^.

Importantly, through use of an experimentally driven uHTS approach we provide a true baseline to evaluate our MLDE. Given that proteins differ in their ability to be engineered/evolved for different purposes, this is necessary to truly compare the utility of different approaches. While previous efforts to engineer MTG have struggled to surpass 2-fold improvements in activity^13,16,17^, in both our uHTS and MLDE campaigns we break through this barrier and achieve up to ∼1100-fold improvement in our screening assay. Further, we demonstrate ∼4-fold improvement in activity against native glycosylated trastuzumab at HC-Q295 with enhanced specificity compared to the WT.

## Results

### Building effective libraries for engineering MTG activity

We designed our library guided by previous work which identified the key residues involved in substrate recognition^13,30^ in addition to examination of the crystal structure with a bound peptide substrate^31^. Based upon these data, 17 different residues were targeted for mutation. These residues line the substrate binding cleft of MTG and extend towards more distal sites, both on the surface and within the protein interior (Figure 2b, Supplementary Figure 1).

**Figure 1.**
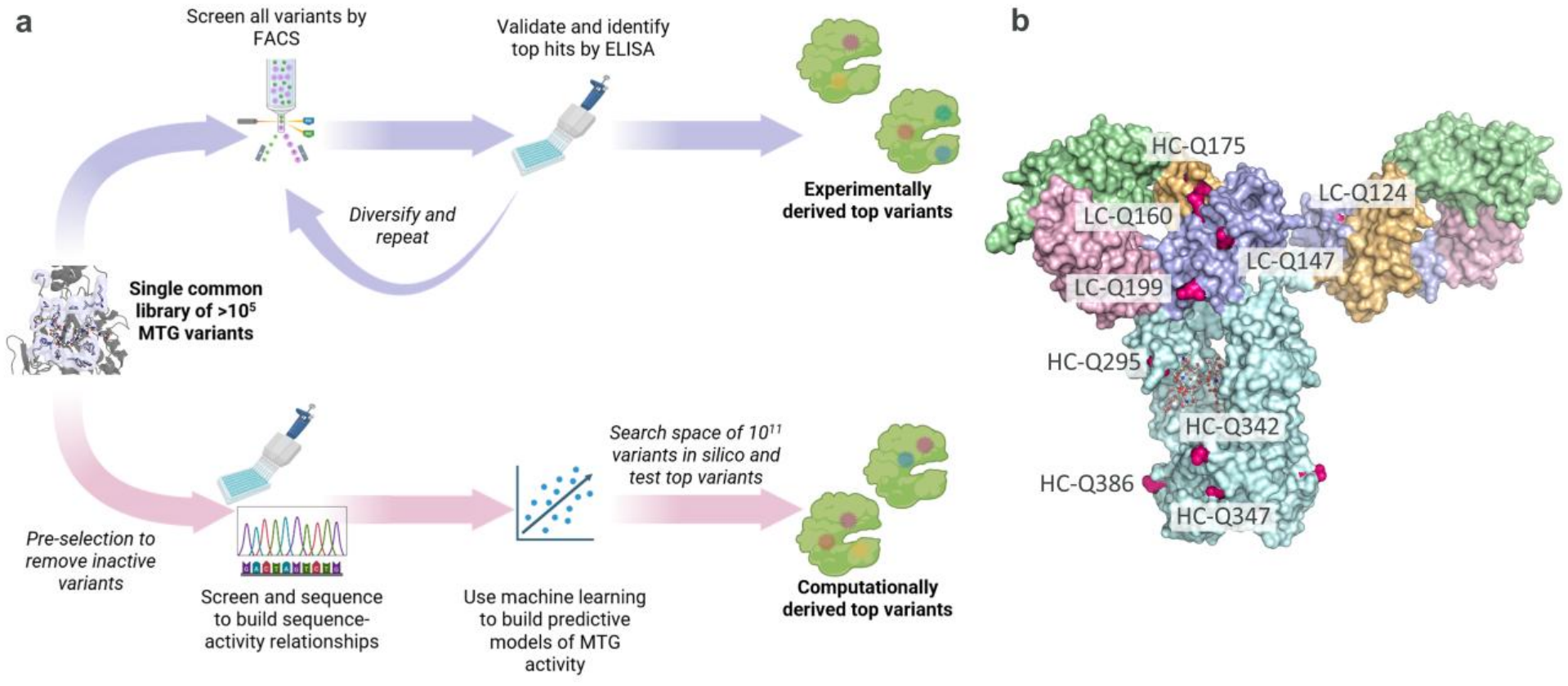
Overview of workflows for ultrahigh-throughput screening and Low-N machine learning to improve MTG activity. **a**, Two paths for engineering MTG starting from the same initial library. In the upper path, MTG is evolved using an experimentally-driven uHTS approach. While in the lower path, low-N MLDE is used for engineering. **b**, Gln-residues present on native IgG1 that have been selected as targets for modification by engineered MTG variants. Biotinylated 9 aa peptides were generated (4 aa on either side of the indicated Gln) and used for screening within this paper. See Supplementary Table 1 for sequences. PDBID: 1HZH.^28,29^

**Figure 2.**
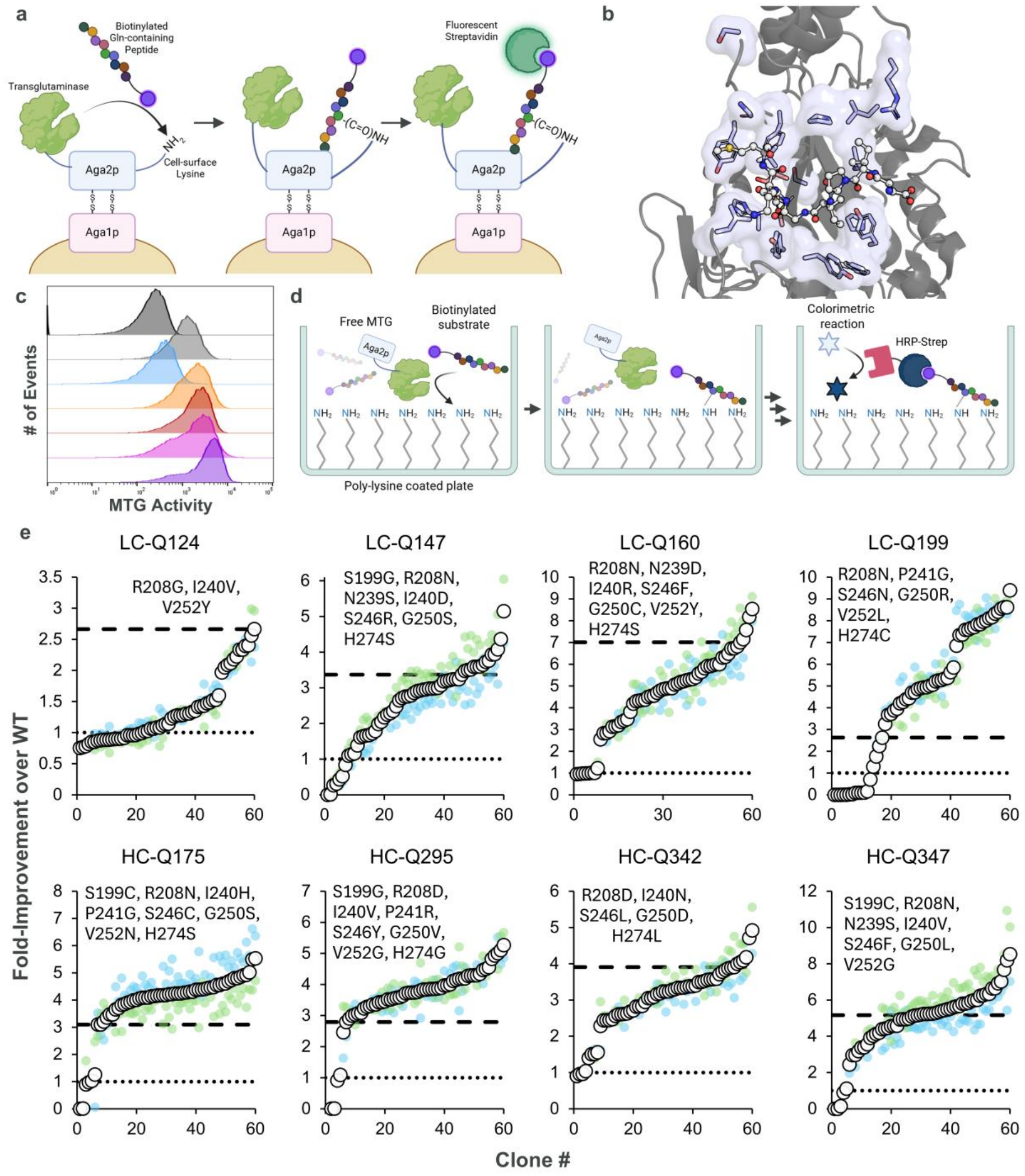
Development and application of a robust workflow for engineering microbial transglutaminase at ultrahigh-throughputs. **a,** Molecular basis for FACS-based screen for MTG activity against biotinylated peptides. **b,** Residues selected for mutagenesis within the initial common library. See Supplementary Figure 1 for further details. PDBID:6GMG^29,31^. **c,** Example sort showing change in observed activity by flow cytometry during the evolution of MTG against the HC-Q347 peptide. Samples analyzed are as follows: empty vector (black), WT MTG (gray), blue (naïve, initial common library before screening), library after one round of uHTS (orange), top clone after one round of uHTS (red), library after two rounds of uHTS (pink), top clone after two rounds of uHTS (purple). **d,** Mechanism for ELISA-based screen for MTG activity against peptides. **e**, Screening of libraries after two rounds of diversification and screening by uHTS. Blue and green dots indicate individual replicates; white dots are the average of the two. Sequence shown is the top clone within the library. Dotted line indicates WT-level activity while dashed line indicates activity of top clone from previous round of screening. Note that for LC-Q124, LC-Q160 and HC-Q342 the WT and empty vector controls show comparable signal and so indicated activity is relative to the WT without subtracting the blank. For all other samples, activity is relative to the WT with the blank subtracted.

To limit the size of the library while also identifying beneficial multi-residue combinations, the library was divided into a series of 6 partially overlapping sub-libraries (Supplementary Figures 1 and 2). In each sub-library, residues within 4 Å of each other were clustered together. Given that physical proximity is an important factor in epistasis^26^, the aim was to optimize these local interactions and iteratively improve different sets of interacting residues. Mutagenesis using NDT degenerate codons was then used to provide a small, non-redundant, and diverse codon set. With these parameters, the final designed library totaled 338,988 distinct clones.

For the substrate panel, we selected eight Gln residues present with diverse sequence contexts, secondary structure, and solvent exposure on IgG1 (Supplementary Table 1). Directed evolution, generally requires a starting point with some basal activity towards the substrate of interest^32,33^. Given that MTG essentially only shows activity against HC-Q295 in a protein format^9^, it seemed unlikely that screening against other sequences within a protein context would be successful. Therefore, 9-mer peptides were used as surrogate substrates for these positions as they may be more readily modified (Supplementary Table 1). Since MTG primarily recognizes its substrates via the 2-3 residues N-terminal to the Gln, these peptides should provide sufficient sequence context for engineering^34^. Promisingly, we observed activity of the WT against many of these peptides *in vitro* (Supplementary Table 2).

### Ultrahigh-throughput screening of MTG libraries delivers highly active variants across all peptide substrates

For the uHTS approach, we used a flow cytometry-based yeast surface display screen^17^. This screen relies upon the labeling of native cell surface yeast Lys residues with a biotinylated peptide by a displayed MTG variant. The panel of peptide substrates was then tested against yeast cells displaying WT MTG using this method. The response curves observed in the flow cytometry assay mimicked the observed activities of purified MTG, suggesting that these results may translate to results using the purified enzyme (Supplementary Figure 3).

The designed library was generated and screened by FACS against our peptide panel. The most active variants were sorted over two rounds. This yielded clones with high levels of improvement compared to the WT for 7/8 substrates (Supplementary Figure 4). Previous screening campaigns using the FACS assay described by Deweid and colleagues resulted in clones that had been optimized for intramolecular labeling (as is done in the screen) rather than intermolecular labeling (as is generally desired for bioconjugation)^17^. To address this, we re-assayed our clones using an ELISA-based validation assay that relies upon labeling of poly-lysine coated plates with a biotinylated peptide by MTG. This assay is similar in principle to the FACS assay – conjugation of Gln-containing peptides to Lys residues – but based upon an intermolecular reaction. This assay also showed good correlation with results using purified recombinant MTG (Supplementary Figure 5). Screening of the enriched libraries by this method showed clear improvement whereby the changes in activity generally correlated with the results from flow cytometry (Supplementary Figure 6).

Sequencing of various hits within each library showed that a variety of different mutational sets provided improvements (Supplementary Figure 7). While some mutations were common, many were unique to specific substrates – suggesting a certain level of specialization. All top hits derived from either sublibrary 4 (mutations to R208, N239, I240, P241, and V252) or sublibrary 6 (mutations to S199, S246, G250, and H274) (Supplementary Figures 8 and 9). Given the success of this first round, we selected the top hit from the ELISA screen for each substrate and then conducted simultaneous site saturation mutagenesis at the residues corresponding to the other sublibrary (i.e. if the top hit for a given substrate was derived from sublibrary 4, then residues in sublibrary 6 were mutated and vice versa).

Screening of these new libraries again provided further improved clones for most substrates tested (Figure 2e). These clones show mutations throughout the substrate binding cleft (Supplementary Figure 8). Such results also demonstrate the utility of uHTS for identification of improved clones even where starting activity is low and hits are rare. In the case of LC-Q160, it seems that only a single clone in the entire initial library of >300,000 clones had sufficiently improved activity for enrichment (Supplementary Figure 7). Moreover, after two rounds of diversification and screening, the improvement in activity for the top variant amounted to ∼1100-fold compared to WT (Supplementary Table 3).

### Low-N Machine Learning Enables Prediction of Improved MTG variants with Minimal Screening Burden

Wittmann *et al.* proposed that highly efficient training datasets should be both diverse in sequence and activity but also should, ideally, contain minimal inactive variants as these provide little information on the location of fitness peaks^35^. Owing to the high mutational burden in our initial library, most clones seemed to have very low activity and so may not be ideal for training ML models (Figure 2c). We reasoned that one way to generate datasets enriched with active clones while maintaining library diversity was to use FACS to remove inactive and minimally active clones. In practice this is similar to the neutral drift approach that was previously developed by the laboratories of Dan Tawfik and Frances Arnold in the early 2000s^36–38^. In the neutral drift approach, mutagenesis of the protein of interest is followed by screening for wild-type-like function rather than enhanced activity^36,39^. The concept behind this approach is that proteins can evolve new promiscuous functions - or enhance existing promiscuous functions - while maintaining the protein’s primary function^36,39^ (Figure 3a). Owing to the high degree of promiscuous activities encoded within^36,39^ such libraries are highly reusable for screening against different substrates, making them ideal for our purposes.

**Figure 3.**
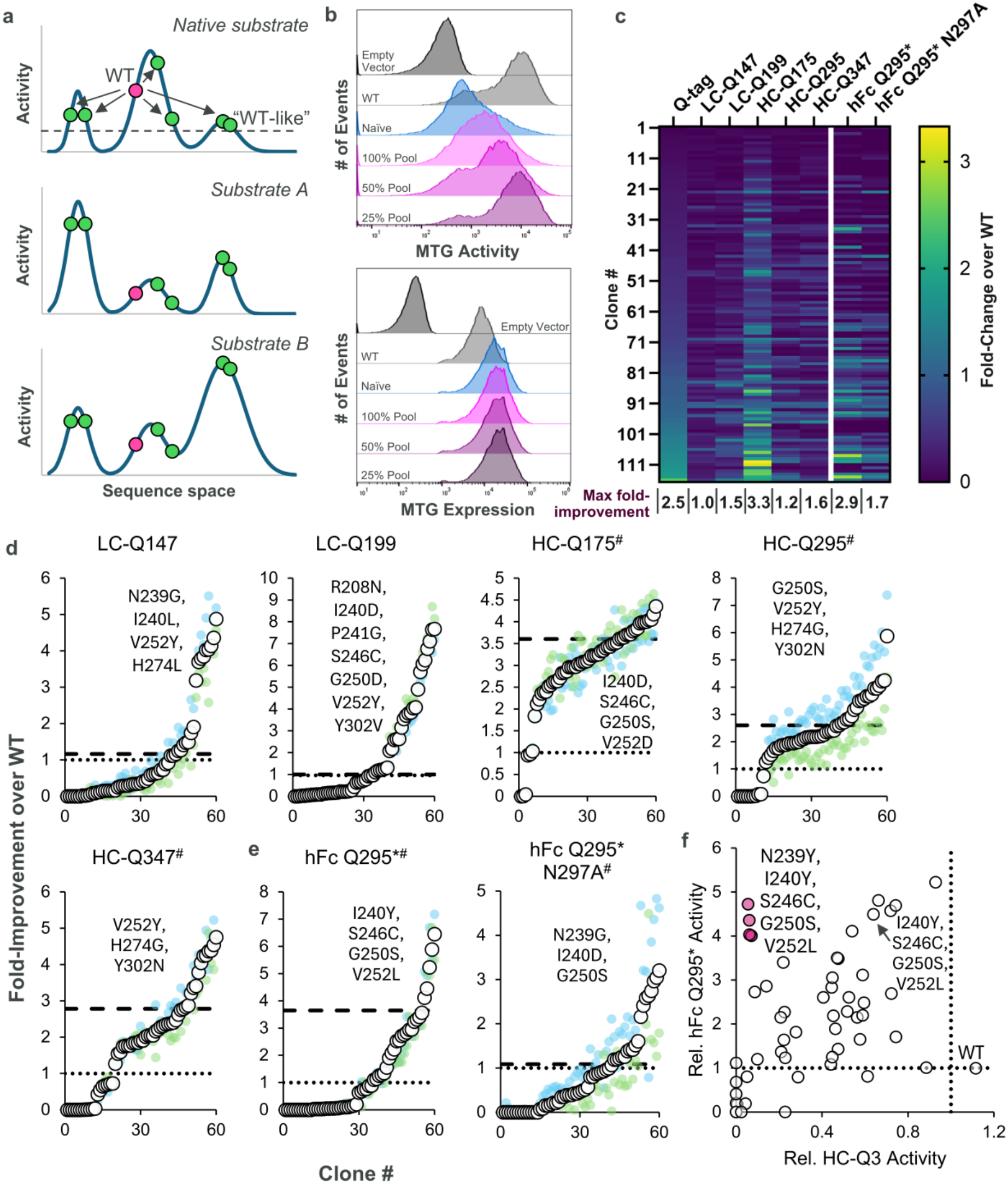
Low-N ML enables prediction of highly active MTG variants with minimal screening burden. **a**, Overview of neutral selection-like approach to pre-screening library to remove minimally active variants. In brief, libraries can be screened for WT-like activity. This results in a sorted library that is active and can contain diverse underlying activities as the fitness landscape is substrate-dependent. **b**, Change in activity of library against Q-tag and expression level before and after sorting. **c,** Activity profile of the training library used for low-N ML in this paper. A library of 111 clones was screened against six peptide and two protein substrates. Clones are ordered by observed activity against the Q-tag. Max-fold improvement indicates highest level of activity observed within the library. **d**, Screening of libraries generated based on ML predictions for activity against peptides. Blue and green dots indicate individual replicates; white dots are the average of the two. Sequence shown is the top clone within the library. Dotted line indicates WT-level activity while dashed line indicates activity of top clone from the training library. # indicates that library was constrained in the number of mutations. See Supplementary Figure 11 for initial predictions without constraints. **e,** Screening of libraries generated based on ML predictions for activity against human Fc variants. Note that for both of these protein substrates, Q295 is the only Gln in the construct and so observed activity is specific to Q295. **f,** Engineering MTG for high hFc Q295* activity and low HC-Q3 activity by combining ML models. Each data point indicates the average from two experiments.

We screened our initial library of >300,000 clones against a Q-tag-containing peptide and aimed to enrich clones which showed WT-like levels of activity (Figure 3b). Owing to differences between the FACS-based screen and the ELISA used for plate-based screening, three different bins of cells were sorted (either the top 100, 50, or 25% of streptavidin-labeled cells) to ensure that there would be variants active in the ELISA after sorting (Figure 3b).

112 colonies were arrayed from the sorted pools into 2 x 96-well plates and assayed against six peptide substrates by ELISA (Figure 3c). Screens were not carried out against the LC-Q124, LC-Q160 and HC-Q342 peptides as the WT level of activity is indistinguishable from the negative control against these sequences. As such, it would be difficult to build reliable activity datasets using this library, where high levels of improvement are not expected.

A diverse range of activities were observed within the training library (Figure 3c). While for some substrates we were able to observe notable improvements over WT, for others few improved/active clones were observed. Relatedly, even in this small, relatively naïve, library there are clear differences in variant specificity. This is evidenced in the modest Spearman correlations between the activity profiles for these substrates (Supplementary Table 4).

We further screened this training library against two protein substrates. These protein substrates were human Fc variants engineered to contain a single Gln residue (HC-Q295) with and without N-glycosylation at N297 (denoted as hFc Q295* and hFc Q295* N297A). Activity against protein substrates is of particular interest as these provide the most accurate surrogate to the desired modification on IgG1. We previously attempted to use an adapted version of our FACS assay to screen for such activities, but clones obtained by this method failed to show any activity upon validation - making low-N MLDE particularly attractive. To screen against these protein substrates in microtiter plates, a variation of the previously established ELISA was applied (Supplementary Figure 9). By screening the library with this assay, we observed a wide range of activities against these substrates. Notably, the activity profiles for these protein substrates were also only modestly correlated to those of the peptide substrates suggesting that different sets of adaptations may be necessary for these distinct substrates (Supplementary Table 4). However, the strongest peptide-protein substrate correlations were with the HC-Q295 peptide suggesting that some adaptations may be shared.

Functional differences observed in the library were driven by sequence diversity. Sequencing of all clones revealed that the library contained 111 unique clones with a relatively high mutational burden (4.4 ± 0.9 (min. 2, max. 5) mutations). These clones were attributable to sublibraries 4, and 6 (similar to our uHTS results) but also to sublibrary 3 (mutations to residues P241, V252, Y302, and F305). The use of a neutral drift-like screening approach may have allowed us to capture the activity of these sublibrary 3 variants which do not provide as much improvement as those in sublibrary 4 or 6 in isolation.

We then proceeded into training models on this sequence-activity dataset to predict the variants with improved activity. Given that it is difficult to know which models best represent the fitness landscape *a priori*^40^, we screened a series of different regressors (and simple combinations thereof) with multiple encodings to see which provided reasonable predictive results across all substrates (Supplementary Table 5, Supplementary Figure 10). An *in silico* directed evolution approach was taken to predict highly improved variants using the best performing model^25^. New libraries were then assembled based upon the top predicted clones.

Experimental validation of initial predictions provided substantial improvements for only 2/7 substrates tested (Figure 3D, Supplementary Figure 11). For most substrates, the predicted mutants either failed to improve upon the best in the training dataset (HC-Q295 and HC-Q347) or were dominated by entirely inactive mutants (HC-Q175, hFc Q295*, and hFc Q295* N297A) (Supplementary Figure 11). In these latter cases, the predicted variants tended to have a high mutational burden (8-10 mutations per clone). We suspected that our model was not accounting for the destabilizing effects of mutations and that combining so many mutations resulted in unstable, inactive clones. To address this, new predictions were generated with a four-mutation limit. From our training library it seemed likely that these clones would still be sufficiently stable. Through screening these new mutationally constrained libraries, we were able to identify highly improved clones for all five substrates tested where improved clones had not been identified before (Figure 3D). Notably for the peptide substrates tested where we had run a concurrent uHTS campaign (Figure 2) we were able to achieve near comparable results with respect to the activities of the top clones (Figure 4A).

**Figure 4.**
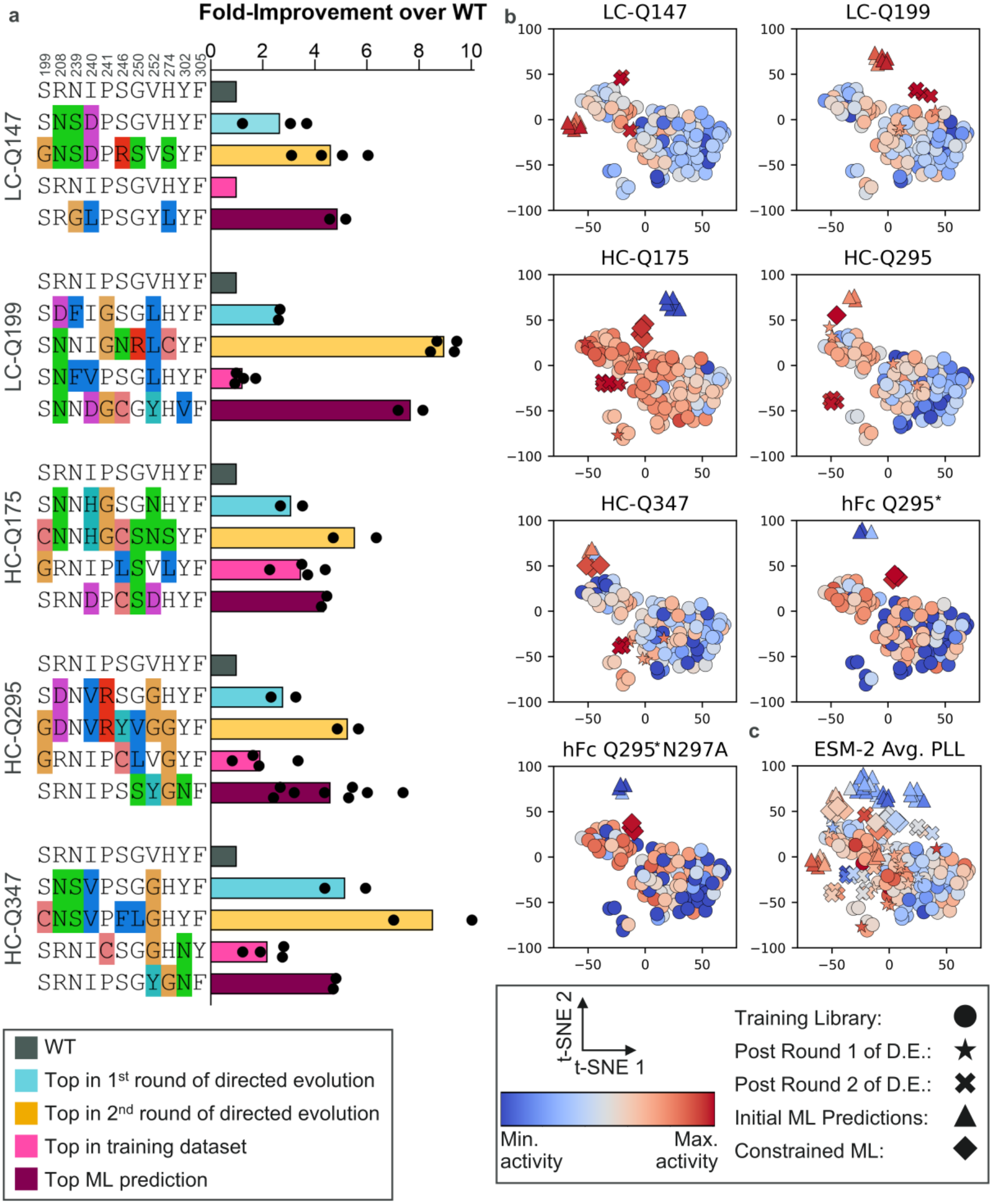
Low-N ML and uHTS explored different regions of sequence space. **a,** Top clones from uHTS and low-N ML have comparable activity but carry different sets of mutations. Note that a reversion mutation was observed for uHTS of LC-Q199. Please see Supplementary Table 9 and the Supplemental Discussion for additional details. **b,** t-SNE plot representations of fitness landscape show separate clustering of hit clones by different methods. Enrichment of activity is also in different areas of sequence space depending upon substrate of interest. Note that activities shown are on a log scale to aid in visualization. **c,** Plot of ESM2 pseudo-log likelihood (PLL), a metric often used for zero-shot activity predictions using pLMs, shows different predicted fitness landscape compared to experimental data.

### Cross-substrate transfer learning enables design of MTG variants with enhanced activity and selectivity

The ability to design MTG variants with precisely defined activity against previously unseen substrates would benefit future engineering efforts as it avoids the need for target-specific experimental data. We were curious to see if our dataset of multiple enzyme variants screened against multiple substrates could enable such predictions. Our proof-of-concept efforts focused on a pressing issue in enzymatic bioconjugation: off-target modification.

Off-target modification has been observed with WT MTG. Relevant to ADCs, is that HC-Q3 of trastuzumab can be labeled at high enzyme loadings^41^. This modification is particularly undesirable due to its proximity to CDR1 and likely effects on the antibody’s targeting ability. In the present study, MTG showed strong activity against a peptide consisting of the sequence surrounding HC-Q3 (Supplementary Table 2).

The goal was then to identify new MTG variants with enhanced specificity for glycosylated IgG1 at HC-Q295 while concurrently reducing activity against the HC-Q3 peptide. To do this, a new model was trained for prediction of the activity of MTG variants when given previously unseen peptide sequences using the original dataset of 111 clones screened against six different peptides (Supplementary Figure 12). The same *in silico* directed evolution approach was then applied to predict new MTG variants with higher activity against HC-Q295 of glycosylated IgG1 (through use of a model trained on our hFc Q295* screening data) and lower activity against the HC-Q3 peptide (via activity predictions from cross-substrate transfer learning) (Supplementary Figure 12). A library was then designed based upon these predictions and screened.

The designed library was enriched for highly selective clones (Figure 3F). All designed clones demonstrated lower activity against the HC-Q3 peptide compared to WT with a large proportion (68%) also having higher activity against hFc Q295*. Of note, is the N239Y, I240Y, S246C, G250S, V252L mutant. This contains just a single additional mutation (N239Y) compared to our top MTG variant which was designed solely for hFc Q295* activity. This new mutant has comparable hFc Q295* activity to the previous best ML-designed mutant but ∼10% of the activity against HC-Q3 (or ∼6% as compared to the WT) within the screening assay (Figure 3F).

### ML and uHTS explore different regions of sequence space

Given the similar activities of the top clones from uHTS and Low-N MLDE, we next examined how these clones differed. First, sequences were aligned and analyzed (Figure 4A). This revealed surprisingly few overlaps with respect to mutations found in both the top hit from uHTS and ML for a given substrate. In some cases, mutations with opposing properties are found when comparing these hits. For example, after uHTS screening for activity against HC-Q295, V252 is mutated to a small Gly residue while MLDE resulted in the introduction of a large, aromatic Tyr residue. Comparison of the sequence logos from these different methods also shows that the hits further differ from both the training library and the natural diversity of MTG sequences (Supplementary Figure 13).

t-SNE sequence clustering shows that clones from different rounds of screening and different approaches cluster separately (Figure 4B), suggesting that these two approaches have reached different local fitness maxima in a hilly landscape. As well, activities against different substrates are also often encoded in different areas of sequence space (Figure 4B). Further examination of the substrate scope of our hits also suggests a degree of substrate-specific specialization (Supplementary Table 3, Supplementary Figure 14ab, Supplementary Discussion).

We next evaluated how zero-shot predictions by a protein language model (pLM) would compare with either of our engineering methods. Through their training on vast swaths of sequence data, pLMs are thought to be able to capture many aspects of protein function implicitly^42^. Examination of the same t-SNE plots colored by average pseudo-log-likelihoods (PLLs) - a scoring metric used for zero-shot predictions by pLMs - as determined using ESM2^43^, shows a different profile from the actual activity profiles for all substrates tested (Figure 4c). Comparison of the average PLLs for each substrate showed some correlations that were reasonably strong for some substrates, with most only having modest correlations (Supplementary Figure 15) (Supplementary Discussion). Similar results were also observed for the residue level PLLs for each substrate (Figures S16-S23).

### Labeling of a Native Glycosylated Antibody using an Engineered MTG Variant

ELISA-based screening was conducted against three protein substrates (intact trastuzumab, hFc Q295*, and hFc Q295* N297A) with all hits from uHTS and MLDE (Supplementary Table 6). Most clones showed limited activity on these protein substrates with many showing less activity than the WT. Such results indicate that over the course of engineering, these variants have specialized to act on the peptide substrates used for screening. The read-outs from screening against hFc Q295* were comparable in all cases to the read-outs from screening against trastuzumab, suggesting that observable modifications are still due to modification at Q295 and that hFc Q295* is a reliable proxy substrate for modification of intact antibodies. And so, the hit which was optimized for activity on hFc Q295* (MTG*^hFcQ295ML^*) showed the best activity on trastuzumab with ∼2-fold improvement compared to the WT.

To better understand these differences in activity, kinetic characterization of the purified enzymes was performed (Supplementary Table 7). Kinetic characterization of WT MTG and MTG^hFcQ295ML^ revealed that there is a ∼1.7-fold increase in k_cat_/K_M,app_ of MTG^hFcQ295ML^ with respect to trastuzumab compared to WT and a seemingly lower K_M, app_ (although we could not achieve sufficiently high substrate concentrations to determine true values) (Figure 5a, Supplementary Figure 24). Characterization of these two variants with respect to the biotinylated K-tag amine donor (RSKLG)^44^ showed that MTG^hFcQ295ML^ underwent a complete loss of the substrate inhibition that was observed with the WT (K_i,app_ ∼ 1000 uM for WT) along with a concomitant 6.4-fold increase in K_M,app_ (Figure 5b, Supplementary Table 7). Despite these changes in affinity, there was essentially no change in the k_cat,app_ for MTG^hFcQ295ML^ compared to WT.

**Figure 5.**
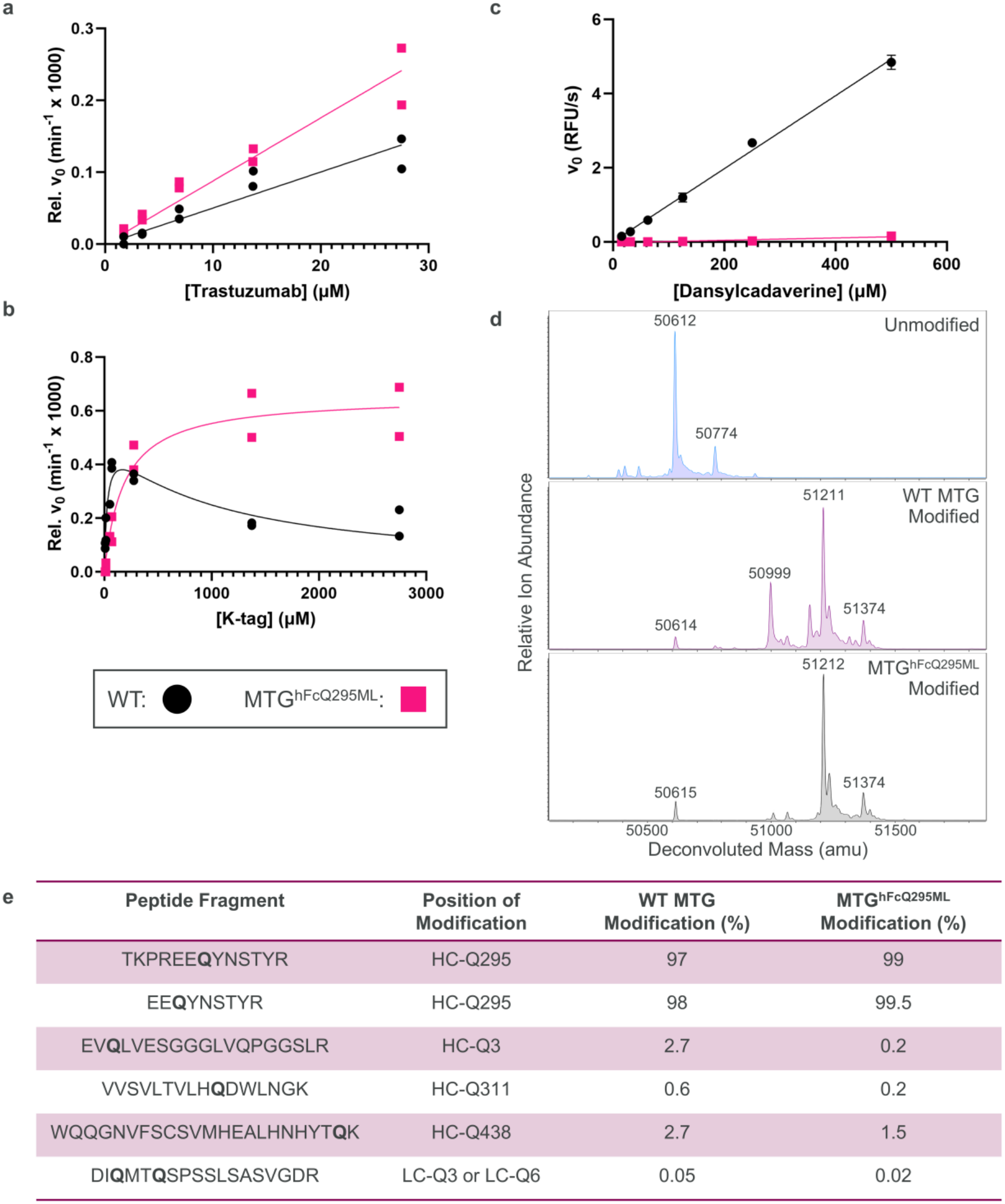
Labeling of native glycosylated trastuzumab using engineered MTG. **ab,** Kinetic characterization of MTG when labeling native trastuzumab with biotinylated K-tag (biotin-RSKLG). **c,** Kinetics of labeling of casein with dansylcadaverine in a model MTG reaction. **d,** Intact mass spectra of trastuzumab heavy chain under reducing conditions before and after MTG modification. Note that while a mass shift of 624.71 Da is expected upon azido K-tag conjugation, a 599 Da shift was instead observed. This can be attributed to reduction of the azide group (−26 Da). See also non-reducing intact MS in Supplementary Figure 27. **e,** Peptide mapping of MTG-modified trastuzumab provides insight into site-specific modifications. Positions of modification were confirmed by either HCD or ETHCD fragmentation of the indicated tryptic peptides. Extent of modification was determined based on the ion abundances of the modified vs. un-modified peptides.

We then sought to better understand the substrate scope of the engineered enzyme. A small set of model amine substrates for MTG were screened for conjugation efficiency with trastuzumab (Supplementary Figure 25ab). In all cases, we observed substantially lower conjugation efficiency by MTG^hFcQ295ML^ compared to the WT. The MTG variants were also assayed using a model reaction whereby dansylcadaverine is incorporated into casein^45^. In this reaction, only trace activity was detected from the evolved variant despite robust activity from the WT (∼30-fold difference in k_cat_/K_M, app_) (Figure 5c). Furthermore, evaluation of the activity of MTG^hFcQ295ML^ against peptide substrates shows that it has substantially lower activity than the WT against all substrates tested (Supplementary Table 2).

A K-tag peptide was prepared with an N-terminal azide functional group rather than a biotin label to test conjugation efficiency. This is a more relevant substrate for ADC generation as the azide handle can be modified via click chemistry to attach the desired drug to the antibody^12^. Under initial rate conditions, the MTG^hFcQ295ML^ variant acted ∼2-fold faster than the WT (Supplementary Figure 26a), confirming that our evolved variant is recognizing the peptide portion of the K-tag substrate. However, the reaction slowed after yields of ∼70% (or ∼1.4 modifications per antibody) (Supplementary Figure 26b). Intriguingly, when the buffer was changed from PBS pH 7.4 to a low salt Tris buffer there was limited change in the WT but the reaction using MTG^hFcQ295ML^ rapidly proceeded to 90% completion with 1/4^th^ of the enzyme loading compared to reactions in PBS (Supplementary Figure 26c). This amounted to a 4-fold enhancement in activity for MTG^hFcQ295ML^ compared to the WT under these conditions (Supplementary Figure 26a). Further investigation showed that this effect is partly driven by salt concentration (Supplementary Figure 26d). It seems possible that low ionic strength conditions may favor the formation of electrostatic interactions that would otherwise be shielded.

Beyond improved activity, MTG^hFcQ295ML^ also demonstrates enhanced site-specificity over the WT. After reaction optimization we were able to achieve near quantitative modification at HC-Q295 of trastuzumab using both enzymes (with 1/4^th^ of the enzyme loading needed for MTG^hFcQ295ML^) (Figure 5de, Supplementary Figure 27). However, peptide mapping revealed that ∼2.7% of WT modified antibody also carried modification at HC-Q3 whereas 13.5-fold less off-target modification was present when MTG^hFcQ295ML^ was used (Figure 5e, Supplementary Figure 28). We also observed that both MTG variants modified three sites on trastuzumab which have not been described previously. While modification at these sites was modest, in all cases the extent of modification was 2-3-fold lower when MTG^hFcQ295ML^ was used as compared to the WT (Figure 5e). Overall, such results suggest that through MLDE, we have evolved MTG^hFcQ295ML^ to have both higher activity against native trastuzumab at HC-Q295 while also enhancing its specificity with respect to both the amine donor and the site of conjugation.

## Discussion

MTG is a widely used enzyme for bioconjugation, but so far, has proven recalcitrant to engineering^17^. Here, through both uHTS and MLDE, we show that it is possible to readily evolve MTG variants with higher activity and specificity for many substrates. Previous attempts at engineering MTG have largely resulted in only modest improvements^13,17^. Such results suffered from a limited search space due to low-throughput screening methods^13^ or, while using uHTS, lacked a high-throughput secondary validation method – resulting in variants accidentally evolved for intramolecular self-labeling^17^. By using two separate screening methods (FACS and ELISA) we were able to carry out screening and characterization of MTG variants with improved fidelity.

Low-N MLDE provides efficient and effective screening. In the uHTS approach we screened 360,000 clones by FACS across two rounds. By contrast, for low-N MLDE, although we carried out two rounds of design for most substrates tested, we screened an average of only 138 clones per substrate (Supplementary Table 8). And so, despite screening >2000-fold fewer clones by low-N ML, we were able to achieve generally comparable results to that achieved by uHTS. We achieved such improvements with low-N MLDE even when the training library lacked clones with improvement activity compared to WT. Notably, it seems likely that we have reached different local fitness maxima by these methods despite starting from the same initial library. This exploration of entirely different areas of sequence helps to confirm previous work which suggested that MLDE approaches are highly sensitive to the composition of the training library, as removing even a single top performing clone can send predictions in entirely different directions^46^.

Furthermore, we also show that MTG is remarkably programmable. Through low-N MLDE, we could readily design new MTG variants with enhanced activity and selectivity against different peptide sequences, despite the fact that the substrate specificities of WT MTG has long remained difficult to decipher^16,47^. It seems though that the difficulty in programmable engineering of MTG is not at the sequence level, but at a structural level. As shown by our results on peptides, the engineering of MTG for high activity and specificity against a given amino acid sequence, whether through ML or uHTS, can be readily achieved (Figures 2 and 3). However, these MTG mutants were found to have minimal activity on intact protein substrates (Supplementary Table 6). This was true even for the MTG mutants which showed improved activity on the HC-Q295 peptide, encoding the same amino acid sequence as the known modification site on IgG1. Engineering MTG variants to act on new sites in the context of full-length proteins will likely require either new fundamental insights into the requirements for MTG activity and/or substantially larger datasets across multiple protein substrates to train new ML models.

While this study focuses upon MTG, we envision it to be a generalizable roadmap for engineering the specificities of other enzymes used in bioconjugation^48^. Importantly, the comparable results provided by low-N MLDE and uHTS suggest that both can provide highly improved biocatalysts. Low-N MLDE is particularly attractive as it can often be carried out with readily available medium- or high-throughput assays. This avoids the difficulties in developing uHTS assays for different enzymes, while also often providing more detailed read-outs. Indeed, such assays already exist for many enzymes used in bioconjugation^8,49,50^. Expanding the toolbox of enzymes available for bioconjugation will concomitantly expand the sites of conjugation available for generating ADCs – thus opening new avenues in therapeutic development and optimization.

## Supporting information

Supplementary Cloning Data

## Acknowledgements

J.F.W. and Y.W. are/were fellows of the AstraZeneca Postdoctoral Research Programme. J.F.W. would like to thank Jeremy Parker and Christopher Rhodes for early support. All authors would like to further thank Tobias Baumann, Nathaniel Gordon, Francesco Falcioni, and Sayumi Yamazoe for their continued guidance during this study. The authors also thank the Bioconjugation and Discovery Platforms groups at AstraZeneca for use of their mass spectrometer and flow cytometer respectively. Figures were made using BioRender.com. Chemical structures were created using MolDraw (moldraw.com)

## Methods and Materials

### General Materials and Methods

All chemical reagents were of the highest available quality and sourced from standard suppliers. All peptides were sourced from GenScript with >95% purity. Biotinylated peptides were ordered with an N-terminal Biotin-Ahx modification and C-terminal amidation. Azide-modified peptides were ordered with an N-terminal azidoacetic acid modification and C-terminal amidation. All media for yeast (SDCAA, SDCAA agar, SGCAA) were sourced from TekNova. For all PCRs, Invitogen Platinum SuperFi PCR Master Mix was used. All restriction enzymes (XhoI, ZraI, BsaI-HFv2) used were sourced from NEB. Hi-T4 DNA ligase from NEB was used for all ligations. Where appropriate, the NEBuilder HiFi DNA Assembly Master Mix was also sourced from NEB. Primers and genes were prepared by IDT. Kits used for DNA miniprep, PCR clean-up, and gel extraction were from Qiagen. Kanamycin was included at a final concentration of 50 or 100 ug/mL. Chloramphenicol at 34 µg/mL. Carbenicillin at 100 µg/mL. Arabinose at 0.2%. Tetracycline at 5 ng/mL. Yeast culturing was generally carried out as described by Chao *et al.*^51^

### Library Design

Residues chosen for mutagenesis in creating the library came from two sources.

Our primary source of information was the alanine scan carried out by Tagami and colleagues^30^. There they assayed the different alanine mutants against two different substrates. We reasoned that if such mutations were changing specificity, it would not be unexpected to lose some activity against the reference substrates. Based on this we selected certain residues, which upon mutation to Ala, retained at least 20% of activity against at least one substrate screened. These residues are as follows: Y62, W69, Y75, N239. I240, P241, G250, V252, H274, Y278, L285, Y302, F305.

We also examined residues from Dickgeisser *et al.* where the authors made a number of higher order mutants and screened these against both glycosylated antibody and the ZQG peptide^13^. While their main finding was that G250S was key in recognizing glycosylated antibody the authors also found that several other residues modulated activity positively and negatively. The residues selected based upon this study are as follows: S199, R208, S243, S246.

We then sought to cluster the different residues based upon their proximity. To do so, we examined the crystal structure of apo-MTG (PDBID: 1IU4)^29,52^. In general, residues were considered proximal if they were within 4 Å of each other. These were then clustered together to form sublibraries 1-5 used for screening. Residues were considered distant if >4 Å away. Sublibrary 6 contained these more distant active site residues which could not be readily grouped with other selected residues.

### Initial Library Generation

The initial library was generated by overlap extension PCR to generate the needed MTG variants followed by in vivo homologous recombination to generate the complete pYD1 plasmid.

In brief, mutation containing gene fragments were generated using the primers indicated in Supplementary Table 10 and amplified according to the settings in Supplementary Table 11. The outermost primers in each set were pYD1_MTG_uni_fwd and pYD1_MTG_uni_rev. These gene fragments were then purified. In cases where the WT residue is not included in the NDT degenerate codon set a separate PCR was carried out and the WT-containing gene fragment was mixed at the appropriate ratio with the NDT gene fragment. Equivalent volumes of each gene fragments for a given sublibrary were then mixed. This mix of gene fragments (4 µL) was then added to 4 µL of 2x SuperFi PCR master mix and cycled according to the settings shown in Supplementary Table 12. 1 µL of PCR product was then added to a 100 µL PCR with pYD1_MTG_uni_fwd and pYD1_MTG_uni_rev primers. This reaction was then cycled as shown in Supplementary Table 13. The products were then gel purified.

We initially planned on carrying out more extensive sequencing of the libraries and so a UMI-tag was also added to the naïve libraries^53,54^. This was not pursued in part because of the difference in results between the ELISA and flow cytometry assays as shown in Supplementary Figure 6. It seemed possible that relying solely on the FACS assay would not result in useful data for training ML models. Nevertheless, UMI-tagging was performed as follows. UMI were added by PCR in a 100 µL reaction containing 1 ug of insert DNA using the primers pYD1_MTG_UMI_fwd and pYD1_MTG_uni_rev (Supplementary Table 10) according to the cycle settings shown in Supplementary Table 14.

The products were then purified on-column and amplified again using pYD1_MTG_outer_ZraI_fwd and pYD1_MTG_uni_rev according to the cycle conditions shown in Supplementary Table 15.

The inserts were then gel-purified and mixed with a pYD1 vector that had been pre-digested with XhoI/ZraI in a 3:1 insert: vector ratio. These mixtures were then purified and concentrated by isopropanol precipitated with final resuspension in 10 µL of ddH_2_O. 400 µL of electrocompetent EBY100 (prepared according to the protocol from Benatuil *et al*.) were then used and transformed^55^. 1 µL of cells was then plated to confirm titers while the remainder was resuspended in a final volume of 50 mL SDCAA.

Note: each sublibrary was generated individually and then pooled to create the final library used for screening. In all cases the libraries generated contained >3x colonies as compared to the number of expected clones. This is also likely an underestimation of library diversity as a single yeast colony will contain multiple different plasmids after transformation^55^. After transformation the libraries were passaged twice in SDCAA before pooling. Given that each sublibrary had a different expected number of clones (e.g. sublibrary 5 had 156 unique clones while sublibrary 4 was expected to contain 269,568 unique clones), pooling of the libraries was performed based upon the number of expected clones for a given library.

### Second Round Library Generation

For the second round of screening the top hit from each substrate-specific screen was amplified by colony PCR using the pYD1_MTG_outer_ZraI_fwd and pYD1_MTG_uni_rev primers to recover the full-length insert. Where possible, we reused the primers used for generating the naïve library. However, there were some regions where these primers overlapped with mutations now present on the hits. And so, where necessary, new primers encoding the mutations within the hit and the new, desired mutations were designed and used. The sequences for these are shown in Supplementary Table 16. OEPCR and cloning by in vivo homologous recombination was then carried out as in the generation of the naïve library. Because we did not add UMIs to the clones in this round the pYD1_MTG_outer_fwd_shorter primer was used for all amplifications where the pYD1_MTG_uni_fwd primer was used in generating the naïve library.

### ML Hit Library Generation

Please see the Supplementary Cloning Data for a summary of the designed mutations and the primers used for this purpose.

We initially aimed to generate all constructs by Golden Gate cloning. This was carried out as follows. PCRs were carried out to amplify the fragments of interest using the settings shown in Supplementary Table 17 and the fragments were then purified, pooled and used in Golden Gate reactions with BsaI-HFV2 using the thermocycler settings shown in Supplementary Table 18. The products were then amplified using the pYD1_MTG_outer_fwd_shorter and pYD1_MTG_uni_rev primers according to the settings shown in Supplementary Table 19 to generate full-length inserts.

Not all constructs could be generated by Golden Gate assembly and so NEBuilder HiFi assembly was used instead. This was carried out as follows: PCRs were carried out to amplify the fragments of interest and the fragments were then purified, pooled and added to an equivalent volume of NEBuilder HiFi DNA assembly master mix. The reactions were then incubated according to manufacturer’s specifications. The products were then amplified using the pYD1_MTG_outer_fwd_shorter and pYD1_MTG_uni_rev primers to generate full-length inserts.

Regardless of assembly method, completed inserts were combined with pre-digested pYD1 vector, isopropanol precipitated, and resuspended in final volume of 5 µL in ddH_2_O. This DNA was then used to transform 50 µL of chemically competent EBY100 cells prepared using the Zymo Research Frozen-EZ Yeast Transformation II kit according to the manufacturer’s specifications but with the DNA-cell incubation extended to two hours instead of 45 minutes. After incubation, a small aliquot was plated on SDCAA agar to determine titers. In all cases, the libraries contained >3-fold CFU compared to the expected library size. Also, we found that multiple plasmids were still generally contained in a single colony and so titers were higher than estimated. The remaining transformation mixture was spun for 30 s at 13 k rcf, the supernatant removed and then resuspend in 5 mL SDCAA. Cultures were passaged at least twice before plating on SDCAA agar and then picking and arraying into 96-well plates.

### FACS Screen for Activity against Peptides

FACS screening was conducted generally as described by Deweid *et al.* with some modifications.

We observed the auto-activation of MTG when expressed in yeast. MTG expression exhibits toxic effects due to non-specific crosslinking of Gln and Lys residues, and so its activity in natural systems is dependent upon proteolytic activation^56,57^. In the methods paper by Deweid and colleagues, enterokinase was used to active MTG at the cell surface^17^. However, when expressed for our yeast display assay, no external addition of proteases was required for MTG activity, simplifying our screening process (Supplementary Figure 29). For labeling of the cells, monoclonal Anti-V5 antibody – AlexaFluor 488 (ref 740058MP488 lot#3391282) was used for monitoring the expression level while AlexaFluor647-streptavidin (ref S32357 lot# 3092002) was used to monitor MTG activity. Note that cells were only sorted based on activity.

All sorting was done using a Sony SH800 cell sorter using the 100 µM chip. Libraries were screened such that the number of observed events exceeded at least 10-fold the expected library size to maximize the odds of observing all possible variants.

### ELISA Screen for Activity against Peptides using Yeast Surface Displayed MTG

Full area 96-well plates (Falcon, 353072) were filled with 100 µL SDCAA. Cultures were then inoculated either by picking colonies or addition of 10 µL of stored glycerol stock. Plates were then sealed using either Breathe Easier membrane (Diversified Biotech, Z763624) or AeraSeal film (A9224) before being grown to saturation overnight at 30°C with shaking at 800 rpm.

10 µL of overnight culture from each well was then used to inoculate 100 µL of SGCAA in full area 96-well plates, before sealing with a breathable membrane as before. Cultures were then induced for 2 days at 20°C with shaking at 800 rpm.

After two days of induction, cells were washed thrice with 200 µL of PBS pH 7.4 before being resuspended in 55 µL of freshly prepared 5 mM DTT in PBS pH 7.4. Samples were allowed to reduce for 30 minutes to 1 hour to separate MTG-Aga2 from the yeast cell surface. During this time, 25 µL of 100 µM (for screening of naïve library by uHTS) or 50 µM (for all other screens) biotinylated peptide was added to poly-lysine coated plates (Corning, Ref 35461). 25 µL of reduced cell mixture was then added to the peptide solution. Reaction mixtures were incubated for 1 h at room temperature with rocking. After 1 hour, samples were washed 5x with 200 µL PBS-T (PBS pH 7.2 + 0.1% Tween 20). Plates were then blocked by addition of 200 µL 2% BSA in PBS-T and incubation for at least 1 h with rocking at room temperature. Plates were washed 3x with 200 µL PBS-T.

100 µL of 1/10,000 dilution of Pierce High Sensitivity Streptavidin-HRP (Thermo-Scientific REF #21130, LOT ZI399867) (final concentration of 0.1 µg/mL) in PBS-T + 0.5% BSA was then added to each well. Samples were incubated for 30 minutes at room temperature with rocking before being washed 5x with 200 uL PBS-T. ELISA development was carried out by addition of 100 µL of 1-Step™ TMB ELISA Substrate from Thermo-Scientific (catalog # 34021) prepared according to manufacturer’s protocols. Reactions were stopped by addition of 100 µL 1 M H_2_SO_4_ (Supelco/Sigma-Aldrich, Catalog # 1603131003). Samples were then analyzed via absorbance at 450 nm using a Molecular Devices SpectraMax.

### ELISA Screen for Activity against Proteins

Cultures were prepared in the same manner as described for the ELISA against peptides.

The night before the assay, ½ area high-binding 96-well plates (Corning, catalog# 3695) were coated by addition of 50 µL of the protein of interest at either 10 or 100 ng/µL in PBS and then incubating overnight at room temperature. The following morning (day of the assay), the assay plates were washed 3x with 100 µL PBS. Plates were then blocked by addition of 150 uL of Pierce Protein-Free blocking buffer (catalog #37572) and incubation at 37°C for 1 h. After washing 5x with 150 µL PBS, 25 µL of 100 µM biotinylated K-tag (RSKLG) peptide was added to each well.

After reduction in DTT, culture plates were spun down for 1 min at 4000 rpm in a swinging bucket centrifuge. 25 µL of supernatant was then added to the assay plates and mixed thoroughly by pipetting. Plates were then sealed using aluminum sealing tape (Thermo-Fisher, catalog #276014) and incubated overnight at room temperature.

The following day, the plates were washed 5x with 100 µL PBS-T. 50 µL of 1/10,000 dilution of Pierce High Sensitivity Streptavidin-HRP (final concentration of 0.1 ug/mL) in PBS-T + 0.5% BSA was then added to each well. Samples were incubated for 30 minutes at room temperature with rocking before being washed 5x with 100 µL PBS-T. ELISA development was carried out by addition of 50 µL of 1-Step™ TMB ELISA Substrate from Thermo-Scientific (catalog # 34021) prepared according to manufacturer’s protocols. Reactions were stopped by addition of 50 µL 1 M H_2_SO_4_ (Supelco/Sigma-Aldrich, Catalog # 1603131003). Plates were then analyzed via absorbance at 450 nm using a Molecular Devices SpectraMax.

### Cloning of MTG into Vector for Expression in E. coli

We initially focused on the *in vivo* activation procedure described by Rickert and colleagues^57^. In this approach, MTG is co-expressed with the 3C protease and activated *in vivo* – simplifying the production of active MTG (rather than proteolytic activation after/during purification). To start, the pBadT7 3C protease vector was constructed by cloning E. coli codon optimized 3C protease (prepared by IDT as a gblock) into pBad A. This was done by first amplifying pBad A with the primers pbad_3cprotease_fwd and pbad_3cprotease_rev (Supplementary Table 20) and then purifying the resulting product. Insertion of the gblock into the pBad vector was then carried out using NEBuilder HiFi assembly as recommended by the manufacturer. This vector was then transformed into Top10 E. coli and purified by miniprep.

Codon optimized MTG Y14A with a 3C protease site at the end of the pro-domain (this construct will be referred to as MTG WT) was ordered as a gblock from IDT. This sequence exactly matched that described by Rickert *et al*.^57^ The Y14A mutation was included as it enables easier dissociation of the pro-domain and thus more complete activation of MTG. The gblock was initially cloned into pET28a with a C-terminal His tag. pET28a was first amplified using the primers pet28_mtg_fwd and pet28_mtg_rev (Supplementary Table 20). MTG was then inserted into pET28a using NEBuilder HiFi assembly before transformation into Top10 E. coli and subsequent plasmid purification by miniprep.

To prepare the pBadT7 3C protease + MTG-6xHis construct we amplified the pBad 3C protease vector using the primers pbadt7_rev and pbadt7_fwd, as well as amplifying the MTG-6xHis insert (with T7 promoter and T7 terminator) using the primers T7_MTG_T7term_fwd and T7_MTG_T7term_rev (Supplementary Table 20). These were then cloned again using NEBuilder HiFi assembly as described above.

For recombinant expression with dispase activation, pET28a MTG WT was amplified with MTG_10xHisTag_insertion_fwd and MTG_10xHisTag_insertion_rev to introduce an additional 4xHis residues onto the C-terminal 6xHis tag (Supplementary Table 20).

After screening in yeast, it was necessary to transfer MTG^hFcQ295ML^ from pYD1 into pET28a for recombinant expression. To do so, MTG^hFcQ295ML^ was amplified from pYD1 using MTG_pyd1_to_pET28_fwd and MTG_pyd1_to_pET28_rev (Supplementary Table 20). pET28a with the 10xHisTag was amplified using pET28_for_MTGpyd1_fwd and pET28_for_MTGpyd1_rev. These PCR products were then mixed and transformed directly into E. coli for cloning by *in vivo* assembly in Top10 *E. coli*^58^.

### Initial Cloning of MTG into pYD1 for Yeast Surface Display

MTG was amplified from pET28a MTG WT using the primers MTG_to_pYD1_fwd and MTG_to_pYD1_rev (Supplementary Table 20). At the same time, Aga2 was amplified from pYD1 using primers Aga2_N_V5_fwd and Aga2_N_V5_rev. The pYD1 vector was amplified using primers pYD1_vector_aga2psignalp_rev and pYD1_vector_fwd. The PCR products were then mixed, ligated using NEBuilder HiFi assembly, and transformed into Top10 E. col. Once the correct sequence was verified the plasmid was then transformed into chemically competent EBY100 yeast.

### Preparation of pYD1 for Yeast Surface Display Library Generation

We wanted to use restriction enzyme digestion to generate linear pYD1 for cloning during library generation. To do so with the UMI tags that were initially used, we needed to introduce additional restriction enzyme cut sites. And so, we amplified pYD1 MTG WT with pYD1_Insert_removal_ZraI_Xho1_Fwd and pYD1_Insert_removal_ZraI_Xho1_Rev (Supplementary Table 20). This PCR product was then directly transformed into Top10 E. coli, miniprepped and then sequenced to confirm that the correct construct was generated.

### Recombinant Expression of MTG in E. coli

We tested two different methods for expression and activation of MTG.

For the *in vivo* activation approach, we co-transformed BL21-A1 cells with the pBadT7 3C protease + MTG-6xHis construct described in the Rickert *et al.* study^57^. Cells were then grown in MagicMedia E. coli expression medium (Invitrogen, catalog #K6803) until OD600 ∼ 6, at which point arabinose was added. The temperature of the shaker was then changed to 18C for overnight expression. Cultures were then pelleted at 4000 rcf for 20 minutes at 4C in a swinging bucket centrifuge. Supernatant was discarded and purification was then carried out as described in the section **MTG Purification**.

While we found that this method worked for the WT, the yields were generally low (<5 mg/L of culture) and we found that many non-WT MTG variants did not express at all by this method or suffered from incomplete activation. And so, it was not pursued for expression of MTG^hFcQ295ML^.

We instead focused on the expression of inactive Pro-MTG with subsequent activation using Dispase II. As Dispase II is known to cleave within the His-tag^59^, leading to difficulties with purification by Ni-NTA chromatography, we re-cloned MTG to have a 10x-His tag. With this construct, even if some His residues are removed, the tagged MTG will still have sufficient affinity to bind to the Ni-NTA column.

To carry this out, BL21(DE3) cells were co-transformed with pET28a MTG-10xHis with pGKJE8 and plated on LB + Kan + CM. A single colony was picked for an overnight culture in LB + Kan + CM before large scale expression in MagicMedia supplemented with kanamycin + chloramphenicol + Arabinose + tetracycline. Cells were grown for 7 hours at 30°C before the temperature was lowered to 18°C for a 48-hour expression. Cultures were then pelleted at 4000 rcf for 20 minutes at 4°C in a swinging bucket centrifuge. Supernatant was discarded and purification was then carried out as described in the section **MTG Purification**.

### MTG Purification

Cell pellets were resuspended in cell lysis mixture (for a 100 mL culture, 10 mL B-PER (catalog #78266), 10 mL PBS pH 7.4, 0.5 mg/mL lysozyme (Thermo-Fisher, catalog #89833), 0.5 uL Pierce Universal DNA nuclease (catalog # 88700), 5 mM imidazole). The cells were then allowed to lyse for 45 minutes at room temperaturewith end-over-end rotation. Cell debris and insoluble protein were removed by centrifugation at 10,000 rcf for 30 minutes at 4°C. The supernatant was then decanted. 1 mL of Dispase II (Sigma-Aldrich, catalog# D4693-1G) at 20 mg/mL was then added (c_f_ = 1 mg/mL) along with CaCl_2_ to a final concentration of 2 mM to the supernatant (note that this step was not performed where MTG was activated in vivo instead). The solution was then incubated for 1 h at room temperature with rocking before addition of pre-washed Cytiva Ni-Sepharose excel agarose resin (catalog# 17371202) (250 µL). This mixture of resin and supernatant was incubated for an additional 15 minutes at room temperature with rocking before being transferred to a Pierce 10 mL centrifuge column (catalog #89898) for purification by gravity flow. Resin was washed 3 x with 5 mM imidazole in PBS pH 7.4. MTG was then eluted by addition of 400 mM imidazole in PBS pH 7.4. Purified protein was concentrated and buffer exchanged into either PBS pH 7.4 + 1% glycerol + 1 mM EDTA or 20 mM Tris pH 8.0 + 1% glycerol + 1 mM EDTA using a 10 kDa MWCO Amicon centrifugal filter. Purified protein was then snap frozen in LN_2_ before long-term storage at −80°C.

### Preparation of hFc Q295* and hFc Q295* N297A

Gene fragments corresponding to hFc Q295* and hFc Q295* N297A with intact hinge cysteines were ordered from IDT and cloned into a proprietary vector. In these constructs, all Gln residues with the exception of Q295 were mutated to Asn or Ser (if the mutation to Asn would result in a potential N-glycosylation site). The proteins were then transiently expressed in HEK 293 cells and purified using POROS™ CaptureSelect™ FcXP Affinity Resin (Cat. # A56249) according to the manufacturer’s recommendations.

### Glutamate Dehydrogenase Assay to Measure MTG Activity against Peptides

The glutamate dehydrogenase assay was carried out following the protocol from Oteng et al. ^60^. Peptide concentrations were held at 100 µM while enzyme concentrations were held at 1 µM.

### Dansylcadaverine-Casein Incorporation Assay

A series of dilutions of dansylcadaverine (Sigma-Aldrich, D4008) was made up in PBS pH 7.4 + 1 mg/mL N,N-dimethylated casein from bovine milk (Sigma-Aldrich, C9801). MTG variants were diluted to a concentration of 788 nM in PBS pH 7.4 (final concentration in assay of 394 nM). 50 µL aliquots of the dansylcadaverine/casein solutions were then pipetted into black Corning 96-well half area plates (catalog #3694). 50 µL of MTG solution was then added to each well and the change in dansylcadaverine fluorescence (EX: 350 nm, EM: 500 nm) was then measured over time. Initial velocities were calculated within the linear range for all samples.

The concentration of dansylcadaverine initially tested ranged from 15.652 µM to 2000 µM. However strong inner filter effects were observed above 1000 µM and so concentrations above this were not included in the analysis.

### Mass Spectrometric Determination of Conjugation Efficiency

Reactions for kinetics were carried out at concentrations indicated in Supplementary Table 7 in PBS pH 7.4. For reactions focused on yield, [MTG] was held at either 27.5 µM (reactions in PBS) or 6.87 µM (in Tris buffer), while trastuzumab was held at 6.87 µM (equivalent to 1 mg/mL) and the azido K-tag at 275 µM. Reactions were then carried out at the temperature and duration indicated. For analysis, 3 µL of 500 mM DTT was added to 10 µL of sample. If needed, samples were diluted such that [Antibody] was at 1 mg/mL prior to DTT addition. Samples were then run using either an Agilent 1290 Infinity II HPLC or an Agilent 1260 Infinity III HPLC with a ZORBAX RRHD 300Å StableBond Diphenyl, 2.1 x 50 mm, 1.8 µm column and detection using an Agilent 6230 TOF LC/MS. Data was then analyzed using Agilent MassHunter. DAR was determined based on the peak heights for the peaks corresponding to the heavy chain + G0F glycan, heavy chain + G1F glycan (+162 Da), modified heavy chain + G0F, modified glycosylated heavy chain + G1F.

### Peptide Mapping

Trastuzumab was first modified with the azido K-tag under optimized conditions (1 mg/mL Trastuzumab (6.87 uM), 275 uM azido K-tag peptide, and MTG (WT at 27.5 uM and MTG^hFcQ295ML^ at 6.87 uM) in 20 mM Tris pH 8.0). The reaction was allowed to proceed overnight at 37°C with end-over-end rotation. Trastuzumab was then purified from the reaction mixture using POROS™ CaptureSelect™ FcXP Affinity Resin (Cat. # A56249) according to the manufacturer’s recommendations before concentration using a 0.5 mL 10 kDa MWCO Amicon.

∼50 ug of antibody (either WT-modified, MTG^hFcQ295ML^-modified, or unmodified) was denatured with 5 M guanidinium HCl, before treatment with DTT, and then iodoacetamide capping. The buffer was then exchanged to 50 mM Tris pH 8.0, the antibody digested with trypsin for 1.5 h before quenching with 1% formic acid. The digest was run on the Orbitrap Eclipse with HCD and ETHCD, using an Acquity Peptide BEH column. Known conjugation sites at HC-Q3 and HC-Q295 were examined manually while PMI-Byosphere was used to search for a 385 Da modification on any Q in the protein. This 385 Da conjugate corresponds to the SKLG-NH_2_ modification as the N-terminal azido-acetyl-Arg was cleaved by trypsin. Extent of modification was determined based on the ratio of the abundance of modified vs. un-modified peaks. All indicated modified peaks were not observed in the un-modified antibody sample.

### ML Model Selection for Single Substrate Hit Prediction

We tested three different encodings/embeddings: Georgiev physicochemical encodings^61^, one hot encoding and ESM-2 embeddings (esm2_t6_320d, 8M parameters)^43^.

Scikit-learn was used for all model testing and application. We tested the following regressors alone and in combinations of two regressors using a voting regressor: random forest regressor, histogram gradient boosting regressor, K-nearest neighbors regressor, ridge regressors, Bayesian ridge regressor, bagging decision tree regressor, bagging Bayesian ridge regressor, bagging ridge regressor, bagging K-nearest neighbors, bagging histogram gradient boosting regressor, and ridge regressor with built in cross validation.

Our primary metric of interest for model selection was normalized discounted cumulative gain (NDCG) as this metric prioritizes highly active clones^62^. As well, we included data on hits from the first round of uHTS within the validation dataset where available to bias towards finding a model capable of predicting the activity of improved variants. In general, we found that a combination of a linear ridge regressor with a decision tree-based regressor often provided improved performance for both NDCG and Spearman correlations (Supplementary Table 5). With respect to the features used we found that use of embeddings from the protein language model ESM-2 provided comparable performance as using the physicochemical amino acid encodings described by Georgiev^61^ and simple one-hot encoding. We elected to proceed with the Georgiev encodings since the performances were similar, and unlike one hot encoding, would also allow for prediction of activities of residues which were not included in the training data. The final voting regressor chosen was combination of bagging histogram gradient boosting regressor and ridge regressor with cross validation (Supplementary Figure 12).

In the absence of included first round hits in the validation, a very similar regressor set (Random Forest regressor with Bayesian ridge regressor) showed a slight but non-significant edge over the bagging histogram gradient boosting regressor and ridge regressor with cross validation (0.88 ± 0.05 as compared to 0.87 ± 0.05). Note that while the hit data was used for model selection, it was not used to train the final model (Supplementary Table 5).

### ML Model Selection for Cross-Substrate Activity Prediction

Model selection was carried out in a similar manner to single substrate hit prediction. Given the success of the Georgiev encodings in our previous efforts, we only evaluated these for the model. The same regressors and regressor combinations were tested as in the single substrate ML model generation. Because the initial screen was conducted so that per substrate data was relative to the WT and only internally consistent, we applied a multiplier to the different per substrate activities based upon the activity of the WT against that substrate. This allowed activity comparisons across substrates. For each regressor/regressor combination tested we split the dataset according to the screening substrate; holding out a single substrate for validation, training the model on the remaining substrates and then evaluating based on the predictions for the held-out substrate (Supplementary Figure 19). The metric of interest for this work was the Spearman correlation as the goal was to be able to accurately modulate HC-Q3 activity (and so it is necessary to have accurate predictions at both high and low levels of activity). The final voting regressor chosen was combination of k-nearest neighbors regressor and a bagging histogram gradient boosting regressor as it offered the highest average Spearman correlation minus standard deviation across the different folds.

### In Silico Directed Evolution to Identify New Hits

Inspired by the *in silico* directed evolution approach from Biswas et al. ^25^ we used an evolutionary algorithm to explore sequence space and identify hits. In brief, we treated the search problem much like a conventional directed evolution effort: a pool of clones was generated in silico by mutating a starting clone at 1-4 sites, these mutated clones were then scored by the activity regressor, the top scoring clone was then taken as the new starting clone, and the process was repeated as needed (Supplementary Figure 30). Although the total search space amounted to >10^11^ different sequences with mutations across 11 different residues, most runs converged on a single solution within ∼2000 sequences (Supplementary Figure 31). A similar process was carried out where also constraining the models to ≤4 mutations. The only change being that if an introduced mutation would result in 5 mutations to a given sequence, the WT residue was introduced at that position instead (Supplementary Figure 32).

The allowed mutations differed depending upon position. Within the initial library the maximum number of amino acids observable at a given position was 12 (or 13 if the WT residue was not included in the NDT set). We allowed mutation to all 20 amino acids if at least 11 different amino acids were observed in the training data. For cases where there were < 11 different amino acid mutations at a given position in the training data we only allowed mutations that were found in the training data. The allowed mutational sets are thus as follows:

S199: RSIGCDNV

R208: all 20 aa

N239: all 20 aa

I240: all 20 aa

P241: all 20 aa

S246: SRGCLVN

G250: GRDVLIFS

V252: all 20 aa

H274: YHVSGDLIR

Y302: YNVHG

F305: YF

After *in silico* directed evolution, we then generated libraries based upon the mutations enriched in the top 10-20 clones with the highest predicted activity. We used degenerate codons to generate these libraries and so this generally resulted in the cloning of 8-24 clones being produced. Individual colonies from each library were arrayed into 96-well plates with a high degree of coverage to help ensure that all clones were observed.

### Cross Substrate Activity Prediction Model and Hit Selection

We carried out the hit selection via *in silico* directed evolution as described above. The only change was that the top clone was chosen in each round as the clone with the highest predicted hFc Q295* activity where the activity against HC-Q3 was also lower than in the previous round (Supplementary Figure 33).

### Zero-Shot Predictions using ESM-2

To evaluate zero-shot variant scoring, pseudo-log likelihood values were calculated using ESM-2 (esm2_t33_650M_UR50D)^43^ using the provided code.

