## Supplementary Information for "Ultrahigh-throughput screening and Low-N Machine Learning Deliver Comparable but Distinct Biocatalysts for Conjugation"

jacob.wardman@astrazeneca.com

megan.rice@astrazeneca.com

This file includes:

Supplementary Discussion

Supplementary Tables S1 – S20

Supplementary Figures S1 – S33

Supplementary References

### Supplementary Discussion

#### *Local Fitness Maxima in the MTG Landscape*

Both our uHTS and MLDE results suggest that the fitness landscape of MTG is dotted with many local fitness maxima (Figure 4ab). For example, in our uHTS screening of LC-Q199, after the second round of screening we observed reversion mutations at position R208 and N239. The top hit from the first round of screening (and thus the template for the second round) contained R208D and N239F at these positions but the top performing hit from the second round contained R208N and a reversion at N239. To explore this, we examined the sequences of the top 21 wells within the plate from the second round of screening and uncovered 8 unique clones. R208N predominated in these hits (6/8 clones) while N239F was only observed in a minority (2/8) (Supplementary Table 9). It seems likely that these R208N, N239-containing clones were introduced into the library via a crossover with one of the libraries we produced for other substrates. Notably, sequencing of the library prior to screening showed that R208D and N239F were dominant. Suggesting then that a very small population of R208N, N239 -containing mutants came to prominence during sorting owing to their enhanced activity. Indeed, the best clone with both R208D and N239F retained was ranked $8^{th}$ in the set and had only ~60% of the activity of the top hit.

#### *Substrate scope of Engineered Enzymes*

Given the sequence-level diversification, we also sought to explore the extent of functional diversification that occurred over the course of engineering. To do so, we assayed all hit clones against a panel of peptide substrates including different engineered Q-tags as well as the complete set of IgG1-derived peptides used for screening before. Across both methods, we observed improvements to both activity and specificity. In general, the screened-for substrates were often the best substrate for the enzyme (Supplementary Figure 14a) if not very good substrates for the enzyme (Supplementary Figure 14b). And so, it seems that we did not generate broadly promiscuous enzymes but instead produced enzymes with enhanced specificity. Curiously, this occurred even though we only carried out activity-based screens and did not screen for any changes in specificity (with the exception being the variants designed to have low activity against the HC-Q3 peptide).

Improvements in specificity are likely a driver in the observed activity improvements as well. Given that the yeast-expressed MTG was activated *in vivo*, it seems possible that there were some toxic side effects due to non-specific crosslinking[1,2]. Such toxicity is reflected in the lower levels of expression generally observed by flow cytometry with WT MTG (Figure 3b). And so, it is possible that essential native yeast proteins acted as natural counter selection substrates, thus helping to drive specialization against our substrates of interest. In a similar vein, such an approach has previously been used intentionally for the directed evolution of CRISPR-Cas9 variants with enhanced specificity[3].

##### *Effectiveness of Zero-Shot Predictions by ESM-2*

We generally observed poor-to-modest correlations between our observed fitness landscapes and that predicted by the pseudo-log-likelihood values provided by ESM-2 (Figure 4bc)[4]. Given the fact that the fitness landscapes differ for each of the substrates tested (Figure 4b), it was not expected that the zero-shot fitness predictions would be accurate for all of them, but we were surprised by which substrate-activity pairs showed the best correlation. The strongest correlation was observed with LC-Q147 (Spearman correlation of 0.474) while the Q-tag showed the weakest correlation (0.045) (Supplementary Figure 15). It seems possible that the poor correlation for the Q-tag dataset reflects the limited similarity between engineered Q-tags for MTG and its natural substrates[5]. Recent work by Woolley *et al.*[6] has also suggested that the underperformance of zero-shot predictions by pLMs for protein engineering is widespread. Such underperformance is related to the multiple properties of proteins (e.g. activity, specificity, solubility, etc), and the inability of the pLMs to account correctly for new-to-nature functions or even improved function compared to natural variants[6].

### Supplementary Tables

**Supplementary Table 1. Characteristics of sites chosen as targets for screening as peptides.** Solvent accessible surface areas were calculated using the Shrake Rupley algorithm[7] in BioPython using 1HZH[8] as the reference structure. Values indicated are for the Gln residue in each chain. Sequences shown are the peptide sequences used in this study.

| Site | Sequence | Solvent Accessible Surface Area | Secondary Structure |
| --- | --- | --- | --- |
| LC-Q124 | PSDE**Q**LKSG | 3.509, 1.071 | Helix |
| LC-Q147 | EAKV**Q**WKVD | 54.442, 82.944 | Sheet |
| LC-Q160 | SGNS**Q**ESVT | 66.968, 67.770 | Sheet/loop |
| LC-Q199 | EVTH**Q**GLSS | 115.271, 122.780 | Loop |
| HC-Q175 | PAVLQSSLY | 25.862, 19.595 | Loop |
| HC-Q295 | PREE**Q**YAST | 39.544, 29.515 | Loop |
| HC-Q342 | KAKG**Q**PREP | 153.663, 112.662 | Loop |
| HC-Q347 | PREP**Q**VYTL | 43.829, 45.420 | Sheet/loop |
| HC-Q386 | ESNG**Q**PENN | 118.158, 95.690 | Sheet/loop |

**Supplementary Table 2. Enzyme kinetics of purified MTG against different peptides as determined using the glutamine dehydrogenase assay.** The Steffen and M48 peptides are derived from previous screening efforts to identify sequences that WT MTG has high activity against, whereas Oteng derived from a study looking at transglutaminase from *Bacillus subtilis*[9–11]. Note that values are estimations of $k_{cat}/K_M$ based upon $v_0$ at a single low [Substrate]. # indicates MTG activated by co-expression with 3C protease while * indicates MTG activated by digestion using Dispase II and were assayed under slightly different conditions. 3C protease activated MTG was assayed using an excess of glycine methyl ester as an amine donor while Dispase II activated MTG samples were assayed using an excess of glycine ethyl ester and in the presence of 10 mM DTT.

| Peptide Name | Peptide Sequence | WT# $k_{cat}/K_{M, approx.}$ ($mM^{-1}$ $s^{-1}$) | WT* $k_{cat}/K_{M, approx.}$ ($mM^{-1}$ $s^{-1}$) | $MTG^{hFcQ295ML}$* $k_{cat}/K_{M, approx.}$ ($mM^{-1}$ $s^{-1}$) |
| --- | --- | --- | --- | --- |
| **Q-tag** | GGLL**Q**GAGG | 2.5 ± 0.2 | 1.43 ± 0.04 | 0.71 ± 0.02 |
| **Steffen** | DYAL**Q**GGGG | 2.07 ± 0.19 | 1.65 ± 0.07 | 1.16 ± 0.01 |
| **Oteng** | GYAH**Q**AHYG | 2.5 ± 0.2 | 1.38 ± 0.04 | 0.55 ± 0.01 |
| **M48** | GWAL**Q**RPHG | 2.4 ± 0.3 | 1.29 ± 0.03 | 0.60 ± 0.03 |
| **LC-Q124** | PSDE**Q**LKSG | 0.2 ± 0.2 | 0 ± 0.02 | 0 ± 0.03 |
| **LC-Q147** | EAKV**Q**WKVD | 0.8 ± 0.2 | 0.73 ± 0.04 | 0.25 ± 0.02 |
| **LC-Q160** | SGNS**Q**ESVT | 0.1 ± 0.2 | 0.20 ± 0.09 | 0.02 ± 0.05 |
| **LC-Q199** | EVTH**Q**GLSS | 0.89 ± 0.18 | 0.23 ± 0.02 | 0.09 ± 0.03 |
| **HC-Q3** | EV**Q**LVESG | 2.27 ± 0.18 | 0.82 ± 0.02 | 0.24 ± 0.01 |
| **HC-Q175** | PAVL**Q**SSLY | 2.9 ± 0.4 | 1.36 ± 0.08 | 0.96 ± 0.17 |
| **HC-Q295** | PREE**Q**YAST | 2.23 ± 0.19 | 0.27 ± 0.02 | 0.15 ± 0.02 |
| **HC-Q342** | KAKG**Q**PREP | 0.1 ± 0.2 | 0.05 ± 0.02 | 0.01 ± 0.02 |
| **HC-Q347** | PREP**Q**VYTL | 2.14 ± 0.19 | 1.16 ± 0.03 | 0.36 ± 0.01 |
| **HC-Q386** | ESNG**Q**PENN | 0.1 ± 0.2 | 0 ± 0.03 | 0.02 ± 0.07 |

**Supplementary Table 3. Peptide substrate scope of hit enzymes in yeast ELISA.** All values were normalized to WT with the Q-tag substrate. uHTS indicates hit from uHTS. ML indicates hit from MLDE. Values shown are the average of three replicates. Values shown in bold indicate the substrate that the hit was screened against. Note that the hFc/Q3 ML clone was engineered to have low activity against HC-Q3 whereas the rest were engineered to have high activity against their screened substrates. The Steffen and M48 peptides are derived from previous screening efforts to identify sequences that WT MTG has high activity against, whereas Oteng derived from a study looking at transglutaminase from *Bacillus subtilis*[9–11].

| | WT | 124 uHTS | 147 uHTS | 147ML | 160 uHTS | 199 uHTS | 199ML | 175 uHTS | 175ML | 295 uHTS | 295ML | 342 uHTS | 347 uHTS | 347ML | hFc Q295* ML | hFc Q295* N297A ML | hFc/Q3 ML |
|---|---|---|---|---|---|---|---|---|---|---|---|---|---|---|---|---|---|
| **Q-tag** | 1.0 | 1.0 | 2.2 | 0.2 | 1.6 | 2.6 | 2.2 | 2.7 | 2.3 | 1.5 | 1.3 | 1.5 | 2.2 | 0.6 | 2.2 | 1.1 | 1.2 |
| **Steffen** | 1.0 | 1.1 | 2.2 | 0.3 | 2.2 | 2.6 | 2.3 | 2.7 | 2.8 | 1.6 | 1.4 | 2.0 | 2.2 | 0.7 | 2.0 | 0.9 | 1.2 |
| **Oteng** | 1.0 | 1.0 | 2.1 | 1.2 | 2.6 | 2.8 | 2.4 | 2.6 | 1.9 | 0.6 | 1.9 | 1.4 | 2.5 | 1.3 | 1.7 | 0.8 | 1.0 |
| **M48** | 1.4 | 0.7 | 2.5 | 1.4 | 1.9 | 2.9 | 1.9 | 2.8 | 2.0 | 1.4 | 1.6 | 2.7 | 2.1 | 1.2 | 1.2 | 1.2 | 0.9 |
| **LC-Q124** | 0.1 | **0.5** | 0.1 | 0.1 | 0.1 | 0.0 | 0.1 | 0.0 | 0.0 | 0.0 | 0.2 | 0.0 | 0.0 | 0.1 | 0.0 | 0.0 | 0.0 |
| **LC-Q147** | 1.0 | 1.2 | **2.4** | **1.2** | 2.5 | 0.5 | 2.0 | 0.9 | 0.2 | 0.0 | 1.4 | 0.2 | 0.0 | 0.9 | 0.7 | 0.6 | 0.2 |
| **LC-Q160** | 0.0 | 0.0 | 0.0 | 0.0 | **0.9** | 0.0 | 0.0 | 0.0 | 0.0 | 0.0 | 0.0 | 0.0 | 0.0 | 0.0 | 0.0 | 0.0 | 0.0 |
| **LC-Q199** | 0.5 | 0.9 | 0.6 | 0.1 | 1.9 | **1.8** | **2.4** | 1.6 | 0.3 | 0.7 | 0.7 | 0.1 | 1.8 | 0.4 | 1.0 | 0.2 | 0.2 |
| **HC-Q3** | 0.3 | 0.6 | 0.2 | 0.5 | 1.4 | 0.5 | 0.3 | 0.9 | 0.0 | 1.5 | 0.8 | 0.0 | 1.8 | 0.6 | 0.1 | 0.1 | **0.0** |
| **HC-Q175** | 1.2 | 1.3 | 2.2 | 0.8 | 2.8 | 2.4 | 2.6 | **2.8** | **2.5** | 1.5 | 2.1 | 1.9 | 2.3 | 1.2 | 1.6 | 0.8 | 1.0 |
| **HC-Q295** | 0.6 | 0.8 | 0.8 | 0.4 | 1.6 | 1.0 | 0.6 | 1.0 | 0.3 | **1.4** | **1.5** | 0.2 | 1.5 | 0.8 | 1.3 | 0.4 | 0.3 |
| **HC-Q342** | 0.1 | 0.1 | 0.2 | 0.1 | 0.2 | 0.1 | 0.1 | 0.0 | 0.1 | 0.0 | 0.2 | **0.3** | 0.1 | 0.1 | 0.1 | 0.1 | 0.0 |
| **HC-Q347** | 0.7 | 1.0 | 0.4 | 0.9 | 2.2 | 1.9 | 0.7 | 0.4 | 0.1 | 0.9 | 0.9 | 0.0 | **2.4** | **1.2** | 0.5 | 0.1 | 0.1 |
| **HC-Q386** | 0.0 | 0.0 | 0.0 | 0.0 | 0.0 | 0.0 | 0.0 | 0.0 | 0.0 | 0.0 | 0.0 | 0.0 | 0.0 | 0.0 | 0.0 | 0.0 | 0.0 |
| **No Substrate** | 0.0 | 0.0 | 0.0 | 0.0 | 0.0 | 0.0 | 0.0 | 0.0 | 0.0 | 0.0 | 0.0 | 0.0 | 0.0 | 0.0 | 0.0 | 0.0 | 0.0 |

**Supplementary Table 4. Spearman’s rank correlation coefficients for all pairwise combinations of substrates tested.**

| | Q-tag | LC-Q147 | LC-Q199 | HC-Q175 | HC-Q295 | HC-Q347 | hFc Q295* | hFc Q295* N297A |
|---|---|---|---|---|---|---|---|---|
| **Q-tag** | 1 | 0.570 | 0.683 | 0.739 | 0.524 | 0.390 | 0.512 | 0.514 |
| **LC-Q147** | | 1 | 0.717 | 0.549 | 0.622 | 0.408 | 0.483 | 0.525 |
| **LC-Q199** | | | 1 | 0.537 | 0.724 | 0.611 | 0.555 | 0.555 |
| **HC-Q175** | | | | 1 | 0.518 | 0.297 | 0.422 | 0.422 |
| **HC-Q295** | | | | | 1 | 0.686 | 0.687 | 0.607 |
| **HC-Q347** | | | | | | 1 | 0.400 | 0.373 |
| **hFc Q295*** | | | | | | | 1 | 0.797 |
| **hFc Q295* N297A** | | | | | | | | 1 |

**Supplementary Table 5. Top performing regressor-encoding/embedding pairs identified during model selection.** The top performing encoding/embedding for each metric is highlighted in bold. Note that the indicated standard deviation represents the deviation across substrates not across folds within the cross validation. In the screen for an optimal regressor set, data from first round uHTS hits was included to prioritize the ability of the regressor set to extrapolate to improved clones. The metrics for a search using Georgiev encodings but without hit data are also included for completeness.

| Metric | Physical Encoding (Georgiev) | | Protein Language Model Embeddings (ESM2) | | One Hot Encoding | | Physical Encoding (Georgiev) without Hit data in Validation | |
| --- | --- | --- | --- | --- | --- | --- | --- | --- |
| **RMSE** | 0.7 ± 0.3 | Bayesian Ridge + Ridge_CV | **0.6 ± 0.3** | **Bagging Bayesian Ridge + Bayesian Ridge** | **0.6 ± 0.3** | **Ridge regression + Bagging Bayesian ridge** | 0.34 ± 0.14 | Random Forest |
| **Spearman rho** | **0.70 ± 0.10** | **Random forest + Bayesian Ridge** | 0.56 ± 0.19 | Random Forest + Bayesian Ridge | 0.65 ± 0.08 | Random Forest + Ridge_CV | 0.61 ± 0.06 | Random Forest |
| **NDCG** | **0.89 ± 0.06** | **Bagging Hist. Grad. Boosting + Ridge_CV** | 0.84 ± 0.07 | Bayesian Ridge | 0.88 ± 0.06 | Bagging Bayesian Ridge + Ridge_CV | 0.88 ± 0.05 | Random Forest + Bayesian Ridge |
| **Recall@k=3** | 0.59 ± 0.14 | Random Forest | 0.50 ± 0.13 | Bayesian Ridge | **0.61 ± 0.10** | **Bagging Bayesian Ridge + Ridge_CV** | 0.63 + 0.04 | Random Forest + Bayesian Ridge |

**Supplementary Table 6. Protein substrate scope of hit enzymes as determined by ELISA.** Surface displayed hits were assayed against intact proteins using the approach shown in Supplementary Figure 9. All values were normalized to WT with trastuzumab. uHTS indicates hit from uHTS. ML indicates hit from MLDE. Values shown are the average of three replicates. Values shown in bold indicate the substrate that the hit was screened against.

| | WT | Empty Plasmid | 124 uHTS | 147 uHTS | 147ML | 160 uHTS | 199 uHTS | 199ML | 175 uHTS | 175ML | 295 uHTS | 295ML | 342 uHTS | 347 uHTS | 347ML | hFc Q295* ML | hFc Q295* N297A ML | hFc/Q3 ML |
|---|---|---|---|---|---|---|---|---|---|---|---|---|---|---|---|---|---|---|
| **Trastuzumab** | 1.00 | 0.62 | 0.82 | 0.80 | 0.83 | 0.70 | 0.97 | 0.69 | 0.80 | 0.72 | 1.09 | 0.93 | 0.84 | 0.96 | 0.84 | 1.58 | 0.89 | 0.99 |
| **hFc Q295*** | 1.00 | 0.61 | 0.84 | 0.88 | 0.79 | 0.69 | 1.03 | 0.66 | 0.76 | 0.68 | 1.13 | 0.97 | 0.79 | 1.06 | 0.88 | **1.79** | 0.89 | **1.03** |
| **hFc Q295* N297A** | 1.53 | 0.69 | 1.13 | 1.38 | 1.11 | 0.81 | 1.97 | 0.83 | 0.91 | 0.92 | 1.50 | 1.71 | 0.98 | 1.45 | 1.36 | 3.01 | **1.77** | 1.58 |
| **No Substrate Control** | 0.60 | 0.28 | 0.45 | 0.53 | 0.43 | 0.30 | 0.56 | 0.32 | 0.36 | 0.30 | 0.69 | 0.49 | 0.39 | 0.50 | 0.43 | 1.00 | 0.56 | 0.66 |

**Supplementary Table 7. Kinetic characterization of MTG variants against trastuzumab and the biotinylated K-tag.** All reactions were carried out using 6.87 uM MTG variant in PBS pH 7.4 at 37°C in an overnight reaction. For characterization of activity against the K-tag, trastuzumab concentrations were held at 6.87 µM while [K-tag] was varied from 6.9 to 2750 uM. For characterization of activity against trastuzumab, [K-tag] was held at 550 µM while trastuzumab was varied from 1.7 µM to 101 µM. However, only the data from 1.7 to 27.5 µM was used to determine $k_{cat}/K_{M, app}$.

| | **K-tag** | | | **Trastuzumab** |
|---|---|---|---|---|
| **MTG Variant** | $\mathbf{k_{cat,app}}$ <br> $\mathbf{(min^{-1} * 1000)}$ | $\mathbf{K_{M, app}}$ <br> **(µM)** | $\mathbf{K_{i, app}}$ <br> **(µM)** | $\mathbf{k_{cat}/K_M}$ <br> $\mathbf{(s^{-1}\ M^{-1})}$ |
| **WT** | 0.51 ± 0.08 | 28 ± 11 | 1000 ± 400 | 0.084 ± 0.006 |
| $\mathbf{MTG^{hFcQ295ML}}$ <br> **(I240Y, S246C, G250S, V252L)** | 0.65 ± 0.04 | 180 ± 50 | Not detectable | 0.146 ± 0.008 |

**Supplementary Table 8. Summary of number of clones screened in each round of MLDE.**

| **Substrate** | **LC-Q147** | **LC-Q199** | **HC-Q175** | **HC-Q295** | **HC-Q347** | **hFc Q295*** | **hFc Q295* N297A** |
| --- | --- | --- | --- | --- | --- | --- | --- |
| **Initial Library** | 111 | 111 | 111 | 111 | 111 | 111 | 111 |
| **Un-constrained ML Design** | 24 | 16 | 24 | 12 | 16 | 20 | 12 |
| **Constrained ML Design** | 0 | 0 | 12 | 16 | 8 | 16 | 16 |
| **Total number of clones from ML-Design Rounds** | 24 | 16 | 36 | 28 | 24 | 36 | 28 |
| **Total number of clones screened** | 135 | 127 | 147 | 139 | 135 | 147 | 139 |
| **Average number of clones screened across all rounds and substrates** | **138.43** | | | | | | |

**Supplementary Table 9. Sequencing of hits from the second round of uHTS against LC-Q199 reveals a number of crossover and reversion mutations.** Note that 21 wells were sequenced, however only eight unique clones were found.

| Well ID | S199 | R208 | N239 | I240 | P241 | S246 | G250 | V252 | H274 | Y302 | F305 | Activity | Rank |
|---|---|---|---|---|---|---|---|---|---|---|---|---|---|
| F10 | S | N | N | I | G | N | R | L | C | Y | F | 9.40 | 1 |
| F9 | G | N | F | I | G | F | C | L | H | Y | F | 8.62 | 2 |
| D8 | S | N | N | I | G | I | C | L | H | Y | F | 8.62 | 3 |
| G5 | S | N | N | I | G | N | R | L | C | Y | F | 8.56 | 4 |
| G10 | G | N | F | I | G | F | C | L | H | Y | F | 8.41 | 5 |
| G11 | S | N | N | I | G | F | G | L | S | Y | F | 8.33 | 6 |
| D9 | S | N | N | I | G | F | G | L | S | Y | F | 8.17 | 7 |
| G9 | S | N | N | I | G | N | R | L | C | Y | F | 8.12 | 8 |
| D6 | S | N | N | I | G | N | R | L | C | Y | F | 8.02 | 9 |
| F6 | S | N | N | I | G | N | R | L | C | Y | F | 7.95 | 10 |
| D3 | S | N | N | I | G | I | C | L | H | Y | F | 7.84 | 11 |
| C11 | S | N | N | I | G | R | S | L | S | Y | F | 7.83 | 12 |
| C7 | G | N | F | I | G | F | C | L | H | Y | F | 7.71 | 13 |
| C6 | G | N | F | I | G | F | C | L | H | Y | F | 7.67 | 14 |
| E3 | S | N | N | I | G | I | C | L | H | Y | F | 7.59 | 15 |
| F5 | G | N | F | I | G | F | C | L | H | Y | F | 7.58 | 16 |
| G8 | S | N | N | I | G | C | Y | L | Y | Y | F | 7.37 | 17 |
| F2 | G | N | F | I | G | F | C | L | H | Y | F | 7.34 | 18 |
| E2 | S | N | N | I | G | N | R | L | C | Y | F | 6.85 | 19 |
| E11 | S | D | N | I | G | H | V | L | Y | Y | F | 5.85 | 20 |
| F7 | S | D | F | I | G | N | Y | L | S | Y | F | 5.63 | 21 |
| WT | S | R | N | I | P | S | G | V | H | Y | F | 1.00 | NA |

### Supplementary Table 10. Primers used in construction of the initial library.

| Primer | Sequence |
| --- | --- |
| pYD1_MTG_uni_rev | TGAAAAGTATATTGTATTTTGTACGAGCTAAAAG |
| pYD1_MTG_uni_fwd | TTAGCTCTACCACAGTGTGTGAAC |
| pYD1_MTG_outer_ZraI_fwd | ACAGCTATGACCATGATTACGCCAAG**GACGTC**CTCGGAATTAACCCTCACTAAAGGGAAC |
| Sublibrary1 Y62X_Fwd | GCAGCGTGAATGGTTGAGT**NDT**GGGTGTGTGGGTGTG |
| Sublibrary1_Y278X_L285X_FWD | GGACTCATGGAAACCAT**NDT**CATGCACCCAATGGGTCC**NDT**GGGGCAATGCACGTATATG |
| Sublibrary1_Y62_rev | ACTCAACCATTCACGCTGCTCCTCGG |
| Sublibrary1_Y278_rev | ATGGTTTCCATGAGTCCATACAGTTTTGTC |
| Sublibrary2_Y62X_W69X_rev | CTGCCCACTATTCAC**AHN**CGTCACACCCACACACCC**AHN**ACTCAACCATTCACGCTG |
| Sublibrary2_Y62X_W69wt_rev | CTGCCCACTATTCAC CCA CGTCACACCCACACACCC **AHN** ACTCAACCATTCACGCTG |
| Sublibrary2_Y75X_P76X_FWD | GTGAATAGTGGGCAG**NDTNDT**ACAAACAGACTAGCATTCGC |
| Sublibrary2_Y75X_P76wt_FWD | GTGAATAGTGGGCAG **NDT** CCG ACAAACAGACTAGCATTCGC |
| Sublibrary3_Y302X_D304X_F305X_FWD | TTAGGAACTGGTCCGAAGGG**NDT**TCT**NDTNDT**GATCGTGGTGCCTATGTAATAACGTTC |
| Sublibrary3_P241wt_Rev | GCCCTCTCCTGGAGATGTCGGGGAACG**CGG**GATGTTCCTATCTCTACTCATGTC |
| Sublibrary3_P241X_Rev | GCCCTCTCCTGGAGATGTCGGGGAACG**AHN**GATGTTCCTATCTCTACTCATGTC |
| Sublibrary3+4_V252X_fwd | TCCCCGACATCTCCAGGAGAGGGCTTC**NDT**AACTTTGACTATGGGTGG |
| Sublibrary3_Y302X_F305X_FWD | TTAGGAACTGGTCCGAAGGG**NDT**TCTGAT**NDT**GATCGTGGTGCCTATGTAATAACGTTC |
| Sublibrary3_Y302_REV | CCCTTCGGACCAGTTCCTAAATTTTGACTC |
| Sublibrary4_R208_REV | GTCTTGGCCACTCCAGAAGTG |
| Sublibrary4_R208X_FWD | CACTTCTGGAGTGGCCAAGAC**NDT**AGCTCAAGCGCGGATAAGAGAAAG |
| Sublibrary4_N239X_I240X_P241WT_rev | CTCCTGGAGATGTCGGGGAACGCGG**AHNAHN**CCTATCTCTACTCATGTCCACCAGTCCAG |
| Sublibrary4_N239X_I240X_P241X_rev | CTCCTGGAGATGTCGGGGAACG**AHNAHNAHN**CCTATCTCTACTCATGTCCACCAGTCCAG |
| Sublibrary5_P241wt_S243X_fwd | GACATGAGTAGAGATAGGAACATCCCGCGT**NDT**CCGACATCTCCAGGAGAG |
| Sublibrary5_P241X_S243X_fwd | GACATGAGTAGAGATAGGAACATC**NDT**CGT**NDT**CCGACATCTCCAGGAGAG |
| Sublibrary5_P241_rev | GATGTTCCTATCTCTACTCATGTCCACCAG |
| Sublibrary6_S199X_fwd | CAGGATGAAGGCAGTTATCTAC**NDT**AAACACTTCTGGAGTGGCC |
| Sublibrary6_S246X_G250X_fwd | CATCCCGCGTTCCCCGACA**NDT**CCAGGAGAG**NDT**TTCGTTAACTTTGACTATGGGTGGTTTG |

| | |
| --- | --- |
| Sublibrary6_H274X_fwd | GACGCTGACAAAACTGTATGGACT**NDT**GGAAACCATTATCATGCACCC |
| Sublibrary6_S199_rev | GTAGATAACTGCCTTCATCCTGCTTG |
| Sublibrary6_H274_rev | AGTCCATACAGTTTTGTCAGCGTC |
| Sublibrary6_246_rev | GTCGGGGAACGCGGGATGTTCC |
| pYD1_MTG_UMI_fwd | AATTAACCCTCACTAAAGGGAAC NNNWS NNNWS NNNWS NNNWS NNNWS CAGCA NNNWS NNNWS NNNWS NNNWS NNNWS TTAGCTCTACCACAGTGTGTGA |

**Supplementary Table 11. Thermocycler settings used for initial fragment generation for OEPCR.**

| Step | Temp | Duration |
| --- | --- | --- |
| 1 | 98 | 30" |
| 2 | 98 | 10" |
| 3 | 65 | 10" |
| 4 | 72 | 2'30” |
| 5 | 72 | 5' |
| 6 | 4 | Hold |

Repeat steps 2-4, 30x.

### Supplementary Table 12. Thermocycler settings used for OEPCR.

| Step | Temp | Duration |
| --- | --- | --- |
| 1 | 98 | 30" |
| 2 | 98 | 10" |
| 3 | 60 | 10" |
| 4 | 72 | 1' |
| 5 | 72 | 5' |
| 6 | 4 | Hold |

Repeat steps 2-4, 20x.

### Supplementary Table 13. Thermocycler settings used for OEPCR.

| Step | Temp | Duration |
| --- | --- | --- |
| 1 | 98 | 30" |
| 2 | 98 | 10" |
| 3 | 64 | 10" |
| 4 | 72 | 1’ |
| 5 | 72 | 5' |
| 6 | 4 | Hold |

Repeat steps 2-4, 30x.

**Supplementary Table 14. Thermocycler settings used for UMI-tagging of library.**

| Step | Temp | Duration |
| --- | --- | --- |
| 1 | 98 | 30" |
| 2 | 98 | 10" |
| 3 | 64 | 10" |
| 4 | 72 | 1' |
| 5 | 72 | 5' |
| 6 | 4 | Hold |

Repeat steps 2-4, 2x.

### Supplementary Table 15. Thermocycler settings used for final extension of UMI-tagging of library.

| Step | Temp | Duration |
| --- | --- | --- |
| 1 | 98 | 30" |
| 2 | 98 | 10" |
| 3 | 64 | 10" |
| 4 | 72 | 1' |
| 5 | 72 | 5' |
| 6 | 4 | Hold |

Repeat steps 2-4, 10x.

**Supplementary Table 16. New primers used for generation of the library for the second round of uHTS.**

| Primer | Sequence |
| --- | --- |
| 124C7_Sublibrary6_S246X_G250X_fwd | TGTTCCGCGTTCCCCGACANDTCCAGGAGAGNDTTTCTATAACTTTGACTATGGGTGGTT |
| 124C7_Sublibrary6_S246rev | GTCGGGGAACGCGGAACATTCC |
| 147B10_Sublibrary6_S246X_G250X_fwd | TGATCCGCGTTCCCCGACANDTCCAGGAGAGNDTTTCGTTAACTTTGACTATGGGTGGTT |
| 147B10_S246_REV_V2 | GTCGGGGAACGCGGATCACTCC |
| 160C11_Sublibrary6_S246X_G250X_fwd | TCGTCCGCGTTCCCCGACANDTCCAGGAGAGNDTTTCTATAACTTTGACTATGGGTGGTT |
| 160C11_Sublibrary6_S246rev | GTCGGGGAACGCGGACGATTCC |
| 199C9_Sublibrary6_S246X_G250X_fwd | TATTGGTCGTTCCCCGACANDTCCAGGAGAGNDTTTCCTTAACTTTGACTATGGGTGGTT |
| 199C9_Sublibrary6_S246rev | GTCGGGGAACGACCAATATTCC |
| 175G2_Sublibrary6_S246X_G250X_fwd | TCATGGTCGTTCCCCGACANDTCCAGGAGAGNDTTTCAATAACTTTGACTATGGGTGGTT |
| 175G2_Sublibrary6_S246rev | GTCGGGGAACGACCATGATTCC |
| 295C7_Sublibrary6_S246X_G250X_fwd | TGTTCGTCGTTCCCCGACANDTCCAGGAGAGNDTTTCggtAACTTTGACTATGGGTGGTT |
| 342E7_Sublibrary4_N239X_I240X_P241X_rev | CTCCTGGAAGTGTCGGGGAACGAHNAHNAHNCCTATCTCTACTCATGTCCACCAGTCCAG |
| 342E7_Sublibrary4_N239X_I240X_P241WT_rev | CTCCTGGAAGTGTCGGGGAACGCGGAHNAHNCCTATCTCTACTCATGTCCACCAGTCCAG |
| 342E7_Sublibrary3+4_V252X_fwd | TCC CCG ACA CTT CCA GGA GAG GAT TTC NDTAACTTTGACTATGGGTGG |
| 347G8_Sublibrary6_S246X_G250X_fwd | TGTTCCGCGTTCCCCGACANDTCCAGGAGAGNDTTTCGGTAACTTTGACTATGGGTGGTT |
| 347G8_Sublibrary6_S246_rev_v2 | GTCGGGGAACGCGGAACACTCC |
| pYD1_MTG_outer_fwd_shorter | ACAGCTATGACCATGATTACGCC |

**Supplementary Table 17. Thermocycler settings used for mutagenesis in ML-library cloning.**

| Step | Temp | Duration |
| --- | --- | --- |
| 1 | 98 | 30" |
| 2 | 98 | 10" |
| 3 | 60 | 10" |
| 4 | 72 | 2' |
| 5 | 72 | 5' |
| 6 | 4 | Hold |

Cycles 2-4, 30x.

**Supplementary Table 18. Thermocycler settings used for Golden Gate cloning.**

| Step | Temperature | Duration |
| --- | --- | --- |
| 1 | 37 | 10' |
| 2 | 16 | 1' |
| 3 | 37 | 1' |
| 4 | 37 | 5 |
| 5 | 16 | 10' |
| 6 | 65 | 10' |
| 7 | RT | hold |

Repeat steps 2-3, 50x

**Supplementary Table 19. Thermocycler settings used for amplification of full-length inserts for ML-assisted screening.**

| Step | Temp | Duration |
| --- | --- | --- |
| 1 | 98 | 30" |
| 2 | 98 | 10" |
| 3 | 64 | 10" |
| 4 | 72 | 1' |
| 5 | 72 | 5' |
| 6 | 4 | Hold |

Cycles 2-4, 30x.

**Supplementary Table 20. Primers used for initial cloning of MTG constructs.**

| Name | Sequence |
| --- | --- |
| pet28_mtg_fwd | CCGGGCAGCGGTTCCCACCACCACCACCACCAC |
| pet28_mtg_rev | CTCCGTTGCCGGGTTTCATGGTATATCTCCTTCTTAAAGT |
| pbad_3cprotease_fwd | AGAAGCAGTATTTTGTAGAGAAATAACGAAGCTTGGCTGTTTTG |
| pbad_3cprotease_rev | CAAATTCTGTATTCGGGCCCATAGCTCGGATCCCCATCGA |
| T7_MTG_T7term_fwd | TTGCTGGCCTTTTGCTCAGATCCCGCGAAATTAATACGACT |
| T7_MTG_T7term_rev | ACCTCTGACACATGCAGCCATTCGCCAATCCGGATATAGT |
| pbadt7_rev | AGTCGTATTAATTTCGCGGGATCTGAGCAAAAGGCCAGCAA |
| pbadt7_fwd | ACTATATCCGGATTGGCGAATGGCTGCATGTGTCAGAGGT |
| MTG_10xHisTag_insertion_fwd | ACCATCATCACCATTGAGATCCGGCTGCTAACAAAGCCCG |
| MTG_10xHisTag_insertion_rev | CAATGGTGATGATGGTGGTGGTGGTGGTGGTGGGAAC |
| MTG_to_pYD1_fwd | GTTTTAGCAGCCGGTGCC CATATG AAACCCGGCAACGGAGCC |
| MTG_to_pYD1_rev | CCACTCCCGCCTGACCCAGACCC GCTAGC CGGCCAACCCTGTTTCACCTTATC |
| Aga2_N_V5_fwd | GGTCAGGCGGGAGTGGTGGGTCAGGAGGT CCAATTCCAAATCCATTATTGG |
| Aga2_N_V5_rev | GTTATCAGATCTCGAGCTATTA ACTAGCCTGCAGAGCGTAGTCTG |
| pYD1_vector_aga2psignalp_rev | GGCACCGGCTGCTAAAACTGAAGCAATAACAGAAAATATTG |
| pYD1_vector_fwd | TAATAGCTCGAGATCTGATAACAACAGTGTAGATG |
| pYD1_Insert_removal_ZraI_Xho1_Fwd | AAGGACGTCCTCGGCGTTAATAGCTCGAGATCTGATAACAACAGTGTAGATGTAAC |
| pYD1_Insert_removal_ZraI_Xho1_Rev | GAGGACGTCCTTGGCGTAATCATGGTCATAGCTGTTTCCTGTGTGAAATTG |
| MTG_pyd1_to_pET28_fwd | CATGAAACCCGGCAACGGAG |
| MTG_pyd1_to_pET28_rev | CGGCCAACCCTGTTTCACCTTATC |
| pET28_for_MTGpyd1_fwd | GATAAGGTGAAACAGGGTTGGCCG |
| pET28_for_MTGpyd1_rev | CTCCGTTGCCGGGTTTCATG |

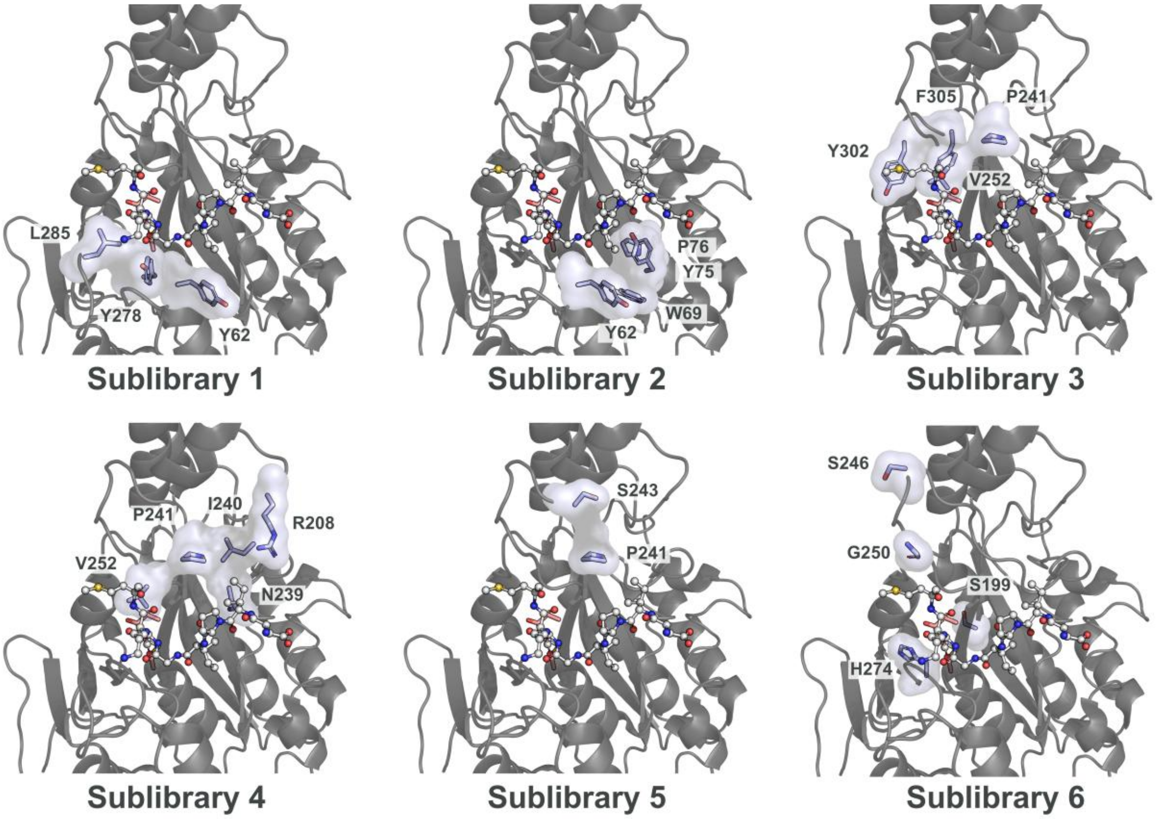


**Supplementary Figure 1. Residues selected for mutagenesis during library generation.** Residues within each sublibrary were subjected to simultaneous semi-site-saturation mutagenesis using NDT degenerate codons. Structure shown is that of mature MTG with a covalently bound peptide inhibitor (shown in white). PDBID: 6GMG[12,13].

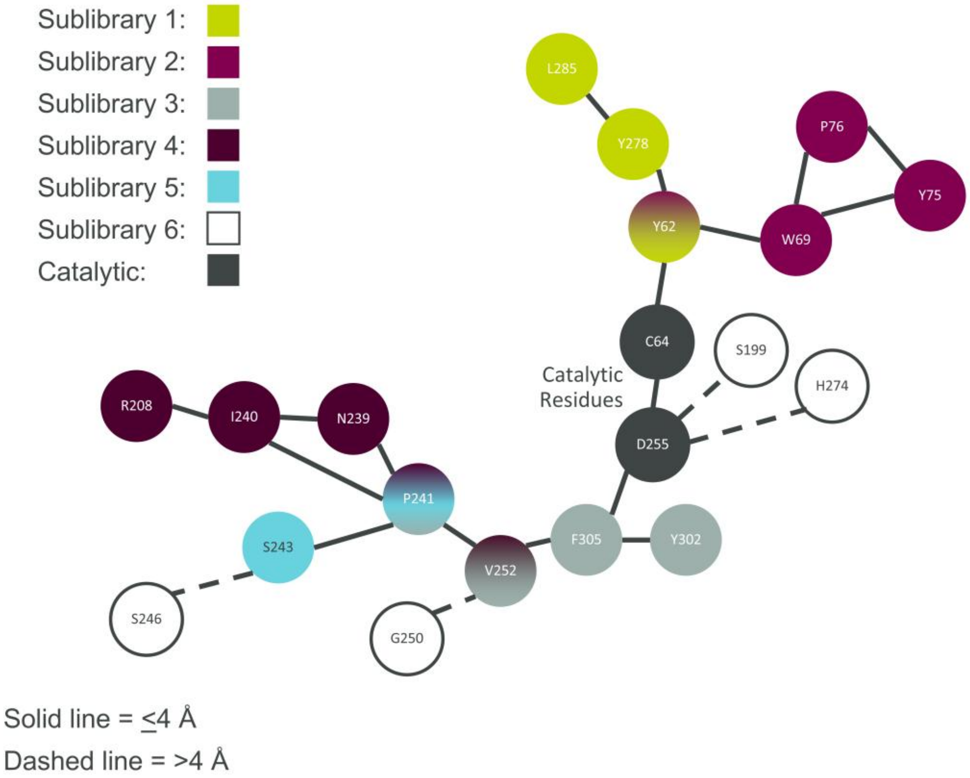


**Supplementary Figure 2. Distances between residues chosen for mutagenesis.** Distances were measured in Pymol based on the structure of mature apo-MTG (PDBID: 1IU4)[13,14].

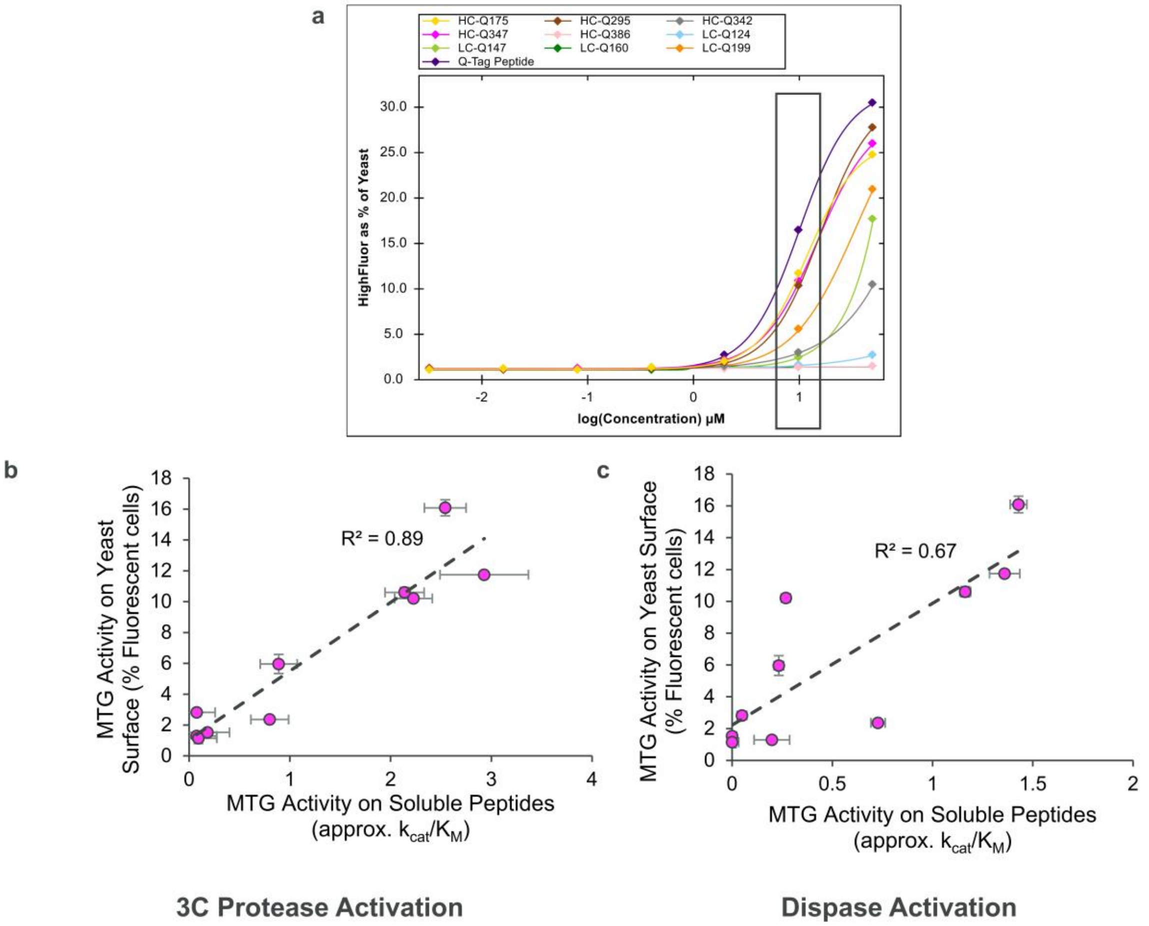


**Supplementary Figure 3. Comparison of the activity of WT MTG in the flow cytometry assay and as a recombinantly expressed enzyme. a,** Substrate titrations show differences in activity of WT MTG against peptide substrates. Box indicates datapoints used in panels b and c. **bc,** Comparison of activity observed in flow cytometry vs. activities observed during kinetic characterization of WT MTG against peptide substrates. Note that there are some differences in specificity depending upon the protease used for activation during recombinant expression.

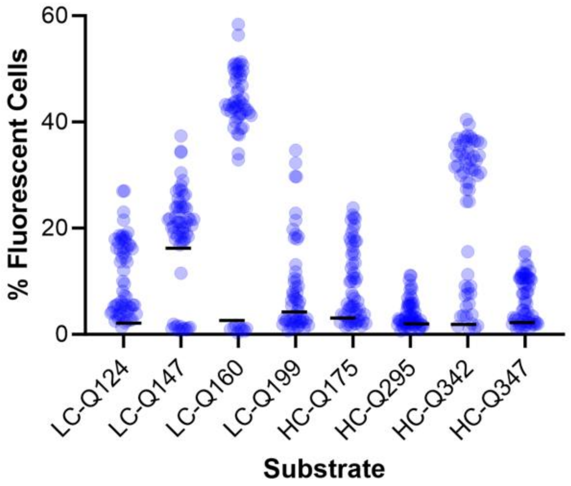


**Supplementary Figure 4. Flow cytometric analysis of individual clones after two rounds of FACS using the initial library.** Each data point indicates the activity of a single well. Black line indicates WT-level activity.

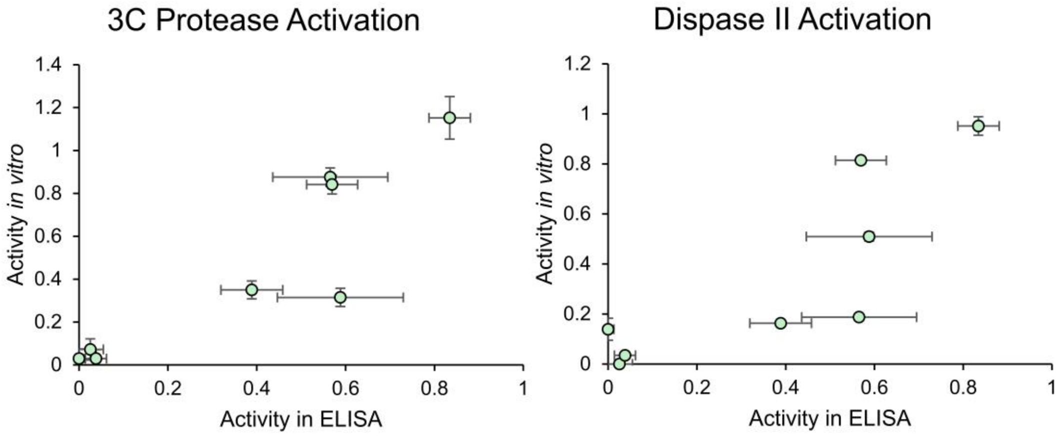


**Supplementary Figure 5. Comparison of activity observed via ELISA using WT-MTG expressed on yeast cells vs. WT activity of recombinantly expressed and purified MTG using the glutamine dehydrogenase assay.**

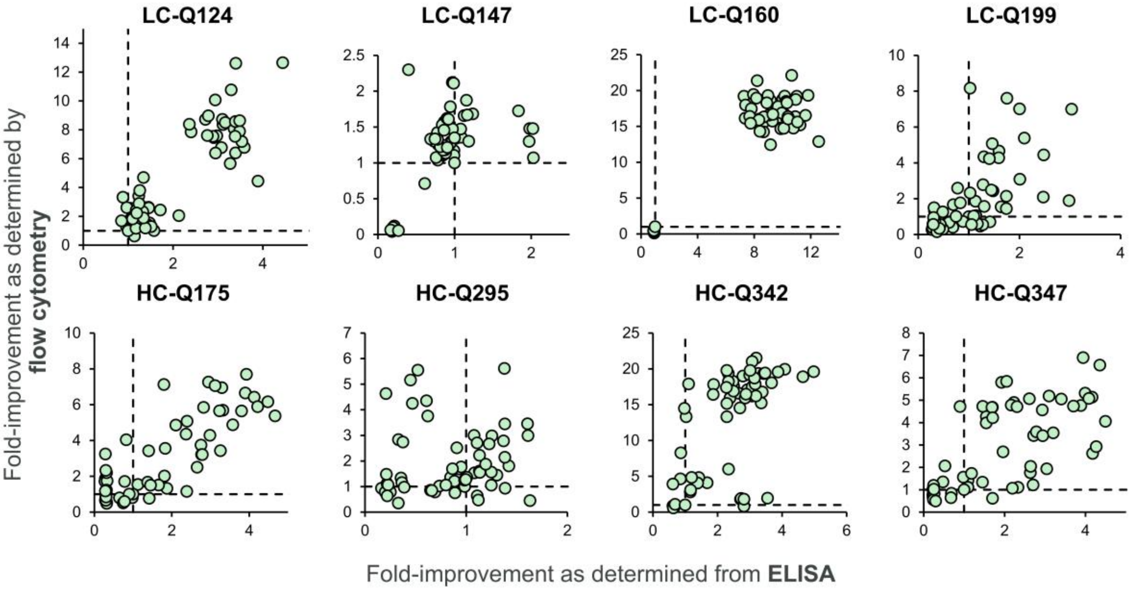


**Supplementary Figure 6. FACS enriches for improved MTG variants as determined by two separate assays.** Dashed lines indicate activity of WT in both assays. Each data point indicates a single well in a plate.

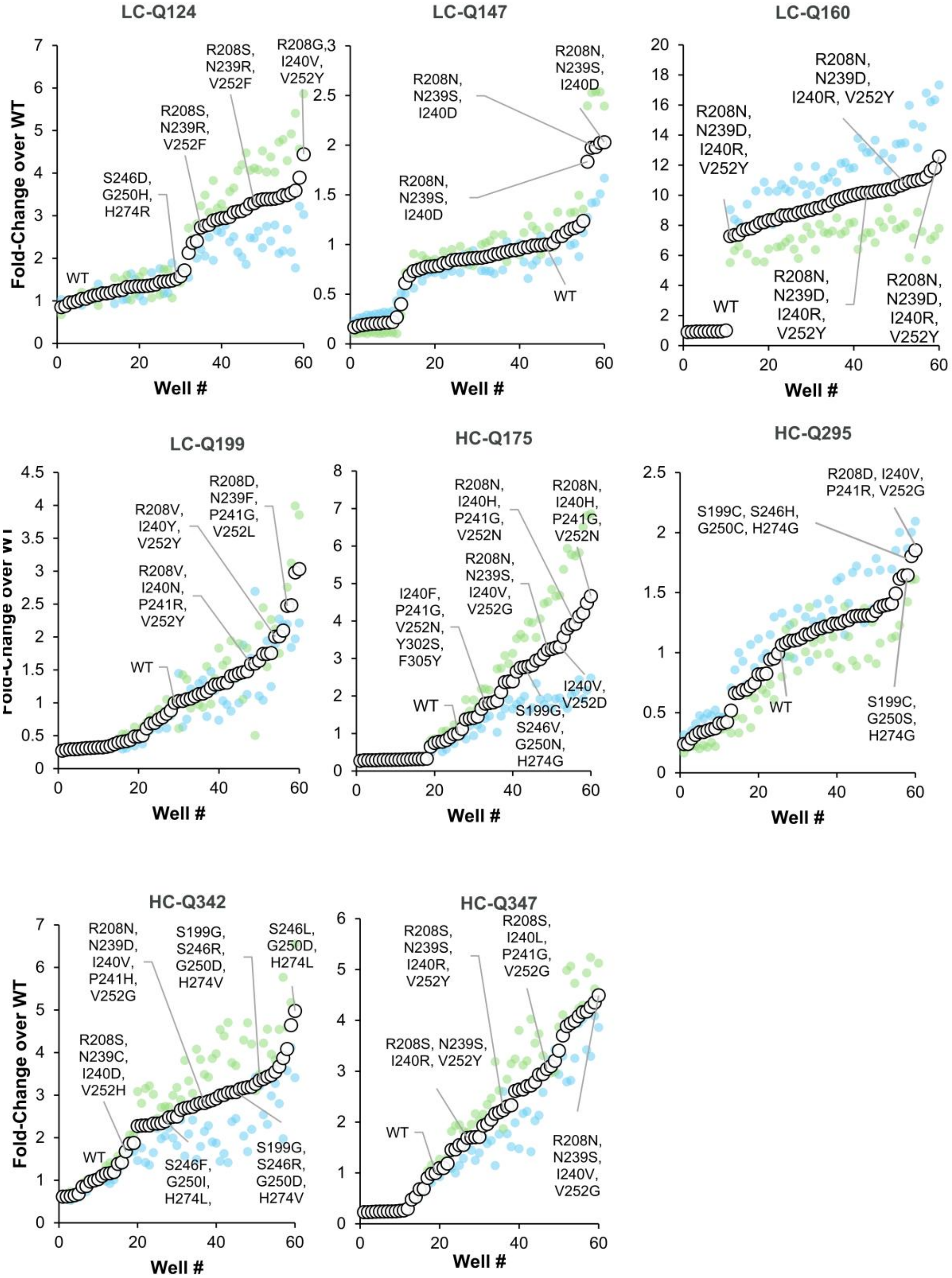


**Supplementary Figure 7. ELISA validation of enriched clones from FACS of initial library shows diverse hits.** Green and blue data points indicate individual replicates. White data points are the average of the two.

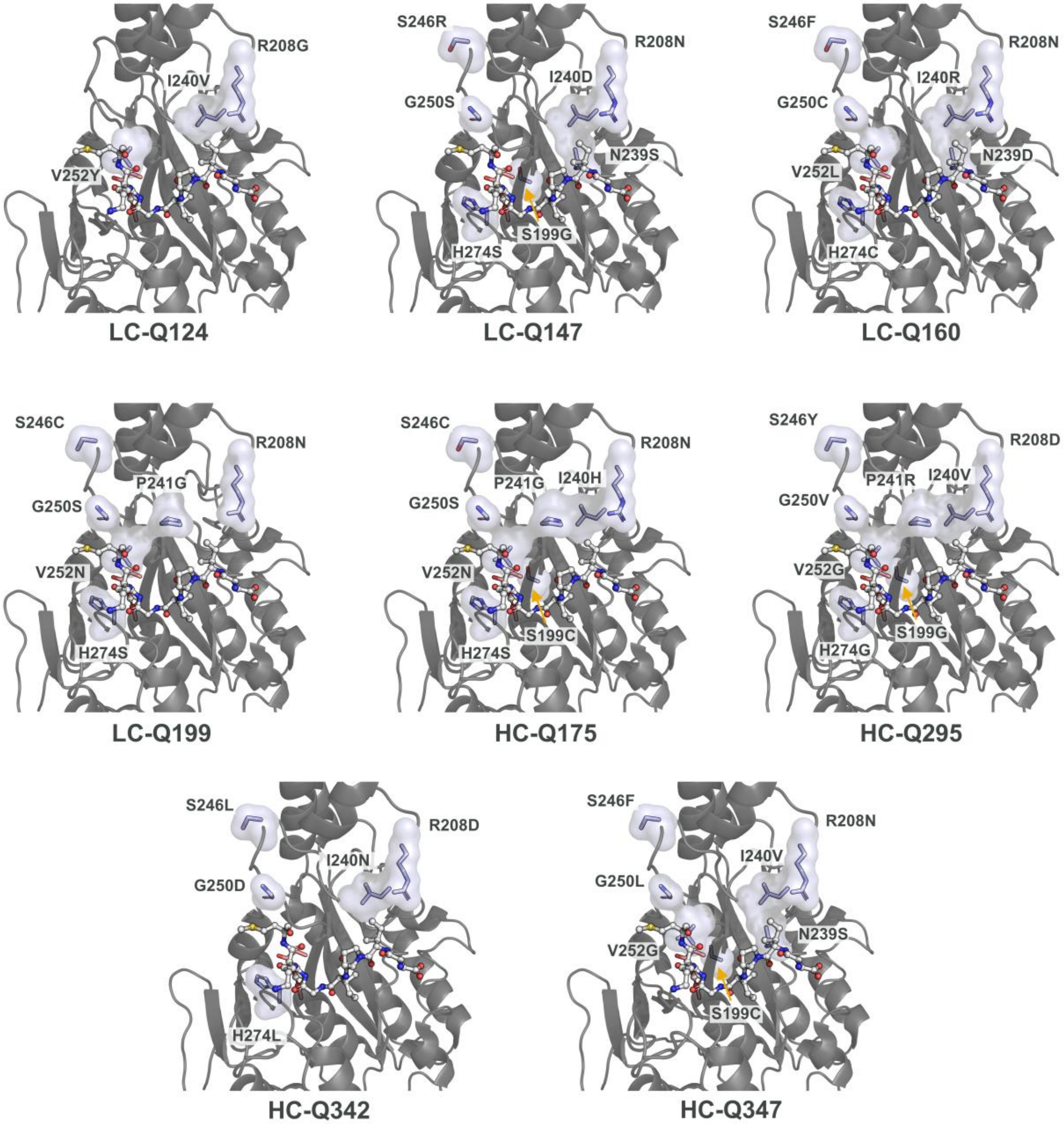


**Supplementary Figure 8. Location of residues mutated in the hits identified by uHTS after two rounds of diversification and screening.** PDBID: 6GMG[12,13]. Note that residues shown are that of the WT.

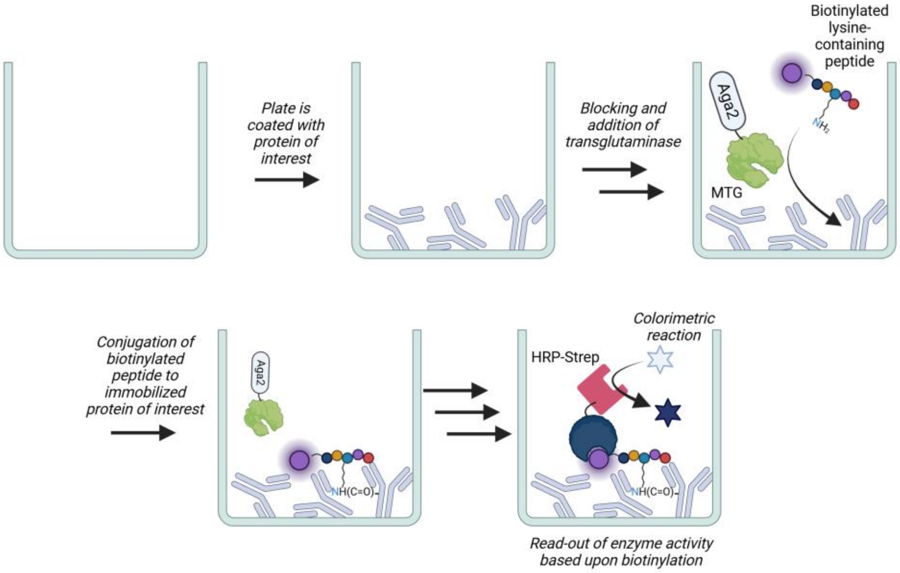


**Supplementary Figure 9. ELISA-based screen to monitor modification of intact proteins by MTG.** In brief, the protein of interest is immobilized into the wells of a 96-well plate. MTG is released from the cell surface of yeast by DTT reduction and is then added to the well along with a biotinylated K-tag containing peptide (Biotin-RSKLG). After incubation, the plate is then washed, and horseradish peroxidase-streptavidin (HRP-Strep) is added. The streptavidin binds the biotinylated protein, and the extent of biotinylation can then be read-out through measuring the activity of the attached horseradish peroxidase.

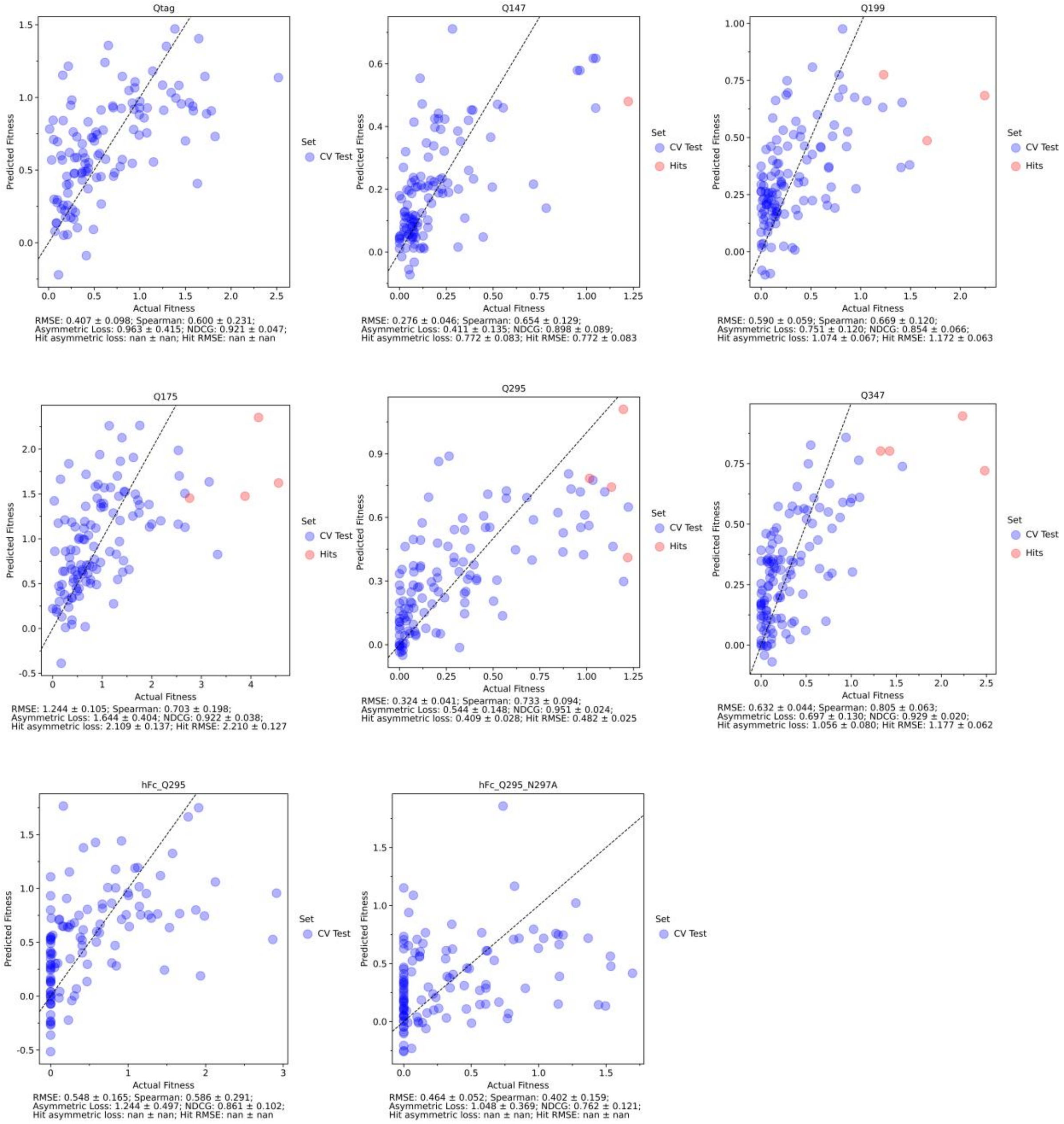



**Supplementary Figure 10. Performance of the chosen model in predicting activities of clones during cross validation (blue data points) and of the round 1 hits from uHTS when all training library data is used (red).** Note that metrics indicated for hits come from each round of cross validation while the data points plotted for the hits come from models trained on all data within the training library.

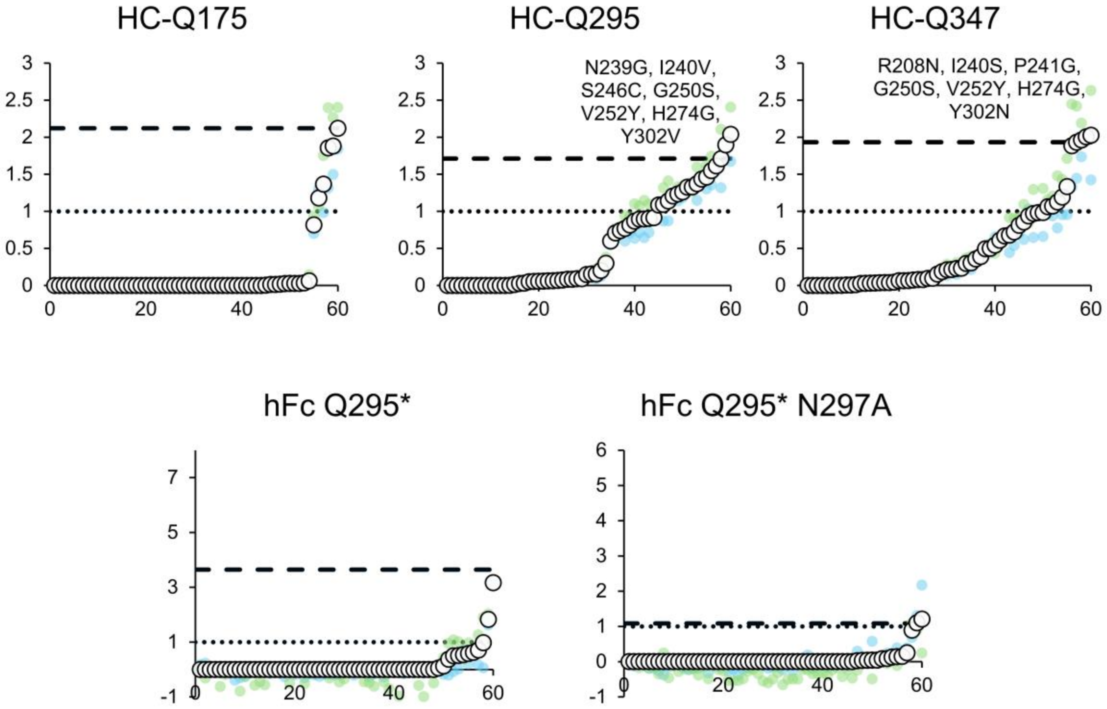


**Supplementary Figure 11. Validation of initial ML predictions for HC-Q175, HC-Q295, HC-Q347, hFc Q295*, and hFc Q295* N297A.** Blue and green dots indicate individual replicates, white dots are the average of the two. Note that for HC-Q175, hFc Q295* and hFc Q295* N297A, the top performing clone was the top clone from within the training library which was being used as a control.

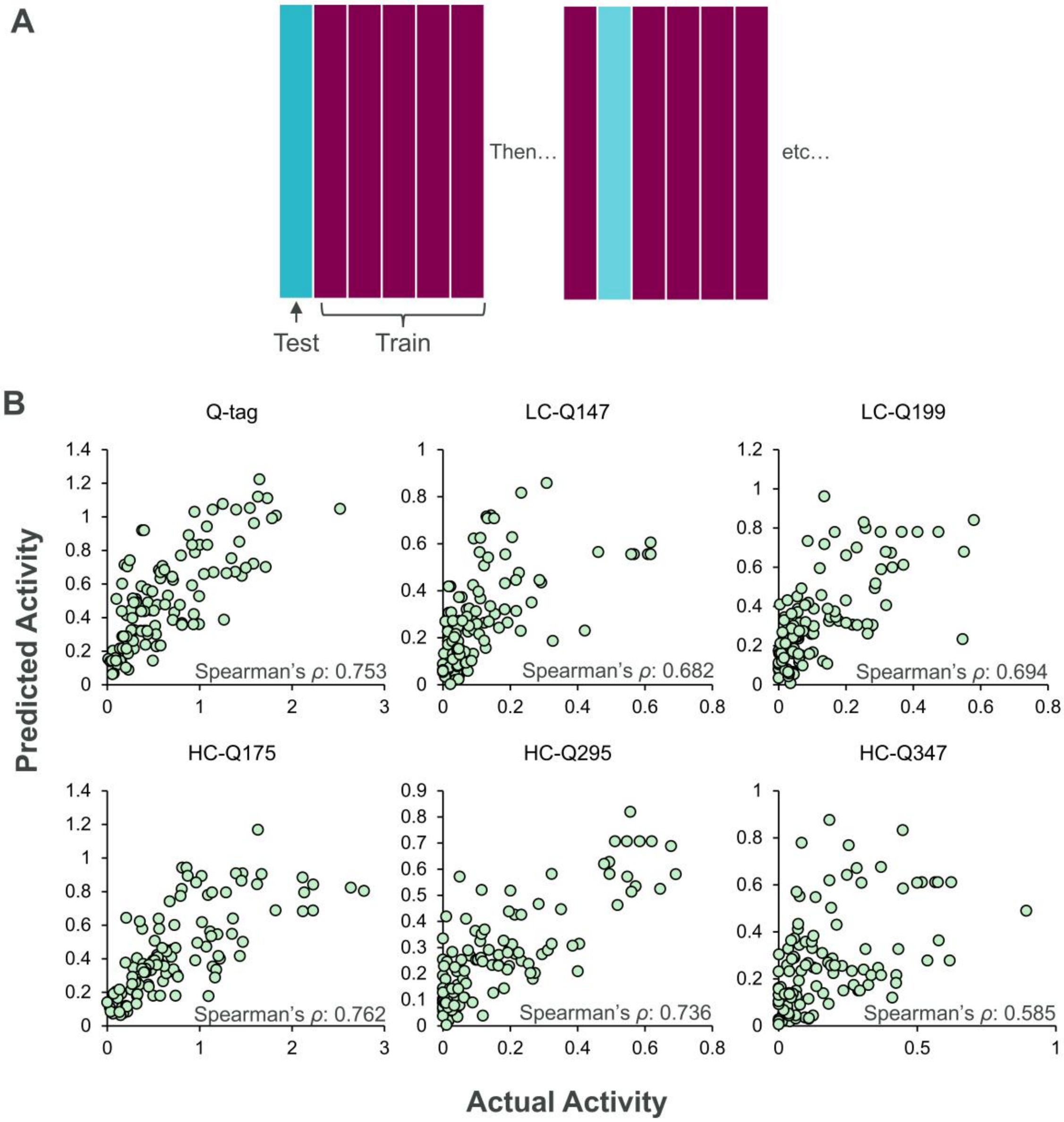



**Supplementary Figure 12. Training models for cross substrate prediction of activity of MTG variants against peptide substrates. a,** Scheme for selecting models capable of predicting activity of MTG variants on unseen substrates. **b,** Performance of chosen model in predicting activity of library against peptide substrates when left out from training.

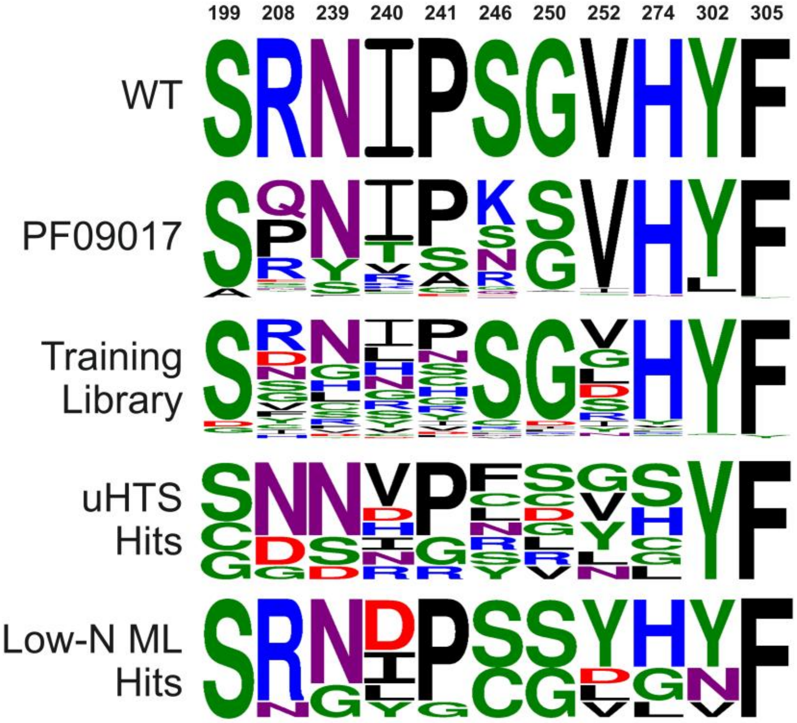


**Supplementary Figure 13. Sequence logo of microbial transglutaminase variants from diverse sources.** PF09017 is the protein family to which MTG belongs. All sequences (110) were downloaded from the Pfam database[15] and aligned with Clustal Omega[16]. Numbering indicates position equivalent to WT MTG with signal peptide removal. Sequence logo of hits comes solely from the top hit for each substrate. Sequence logos were generated using Weblogo[17].

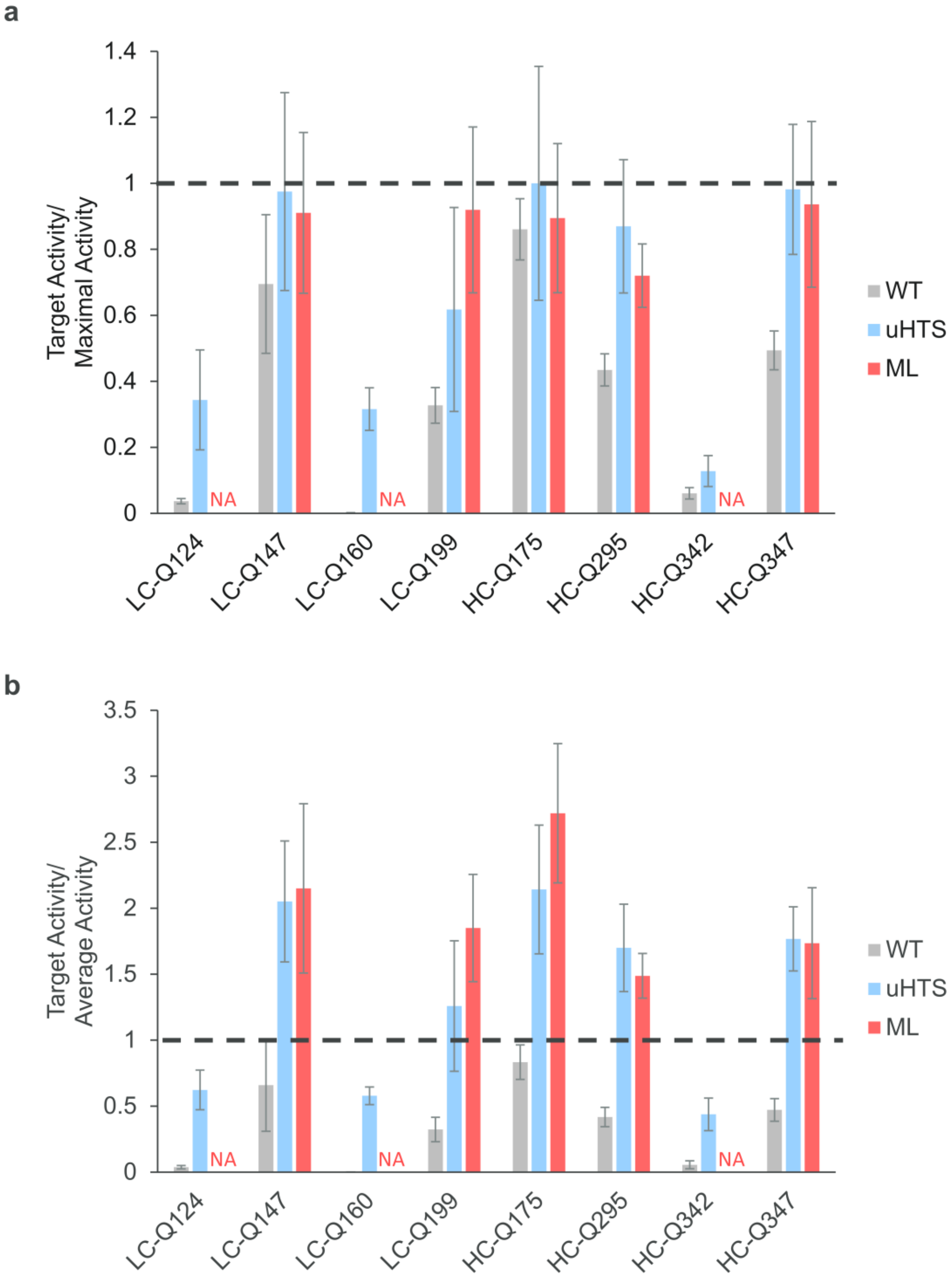



**Supplementary Figure 14. Engineering has shifted the specificity of MTG towards the target substrates.** The substrate scope data in Table S3 was used. Target activity was either divided by the observed activity of the best substrate in the panel for a given enzyme (panel **a**) or by the average activity across all substrates for a given enzyme (panel **b**).

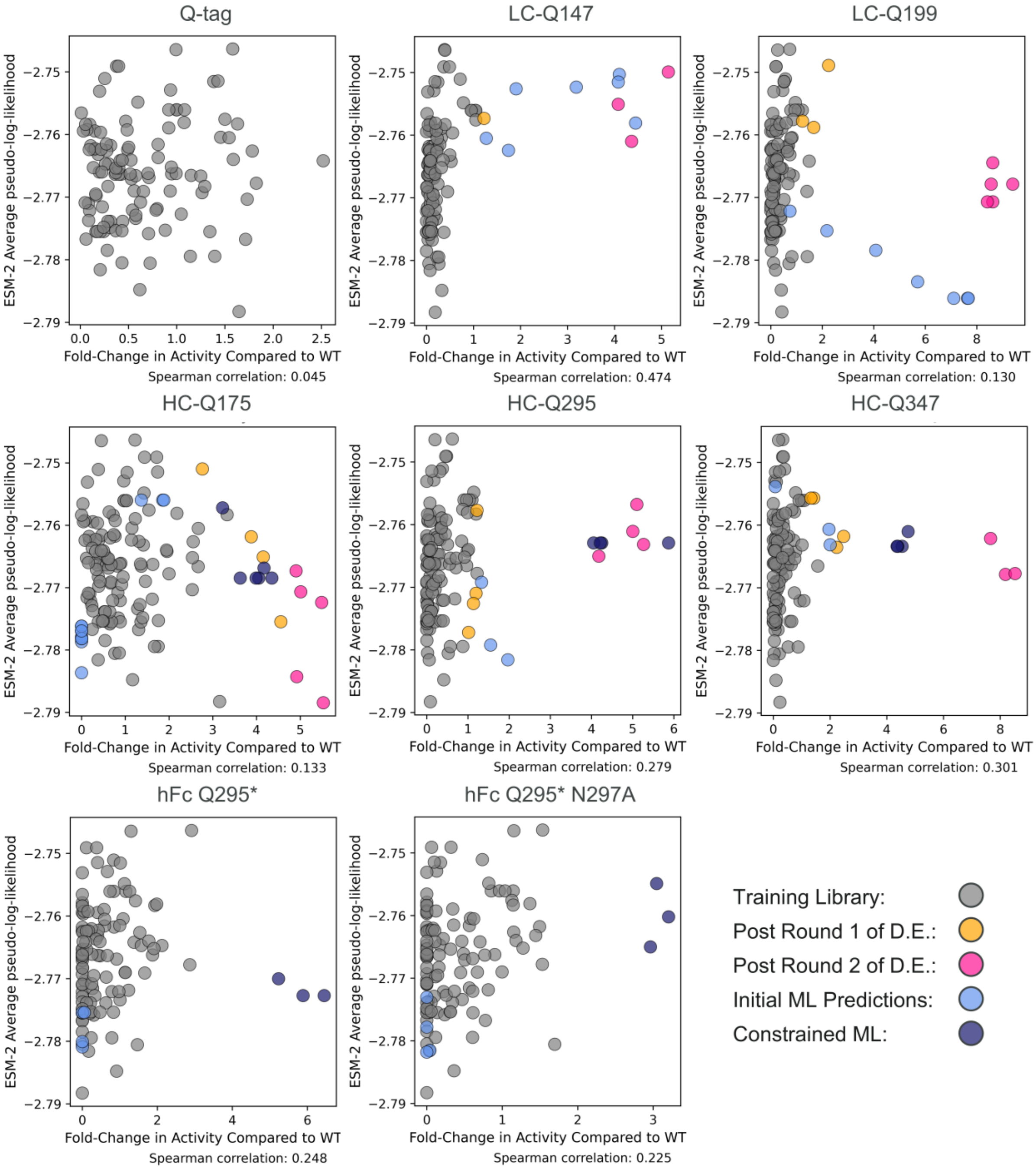


**Supplementary Figure 15. Comparison of zero-shot activity predictions by the pLM, ESM-2 against experimental results.** Average pseudo-log-likelihood values were determined for each sequence using ESM-2 650M.

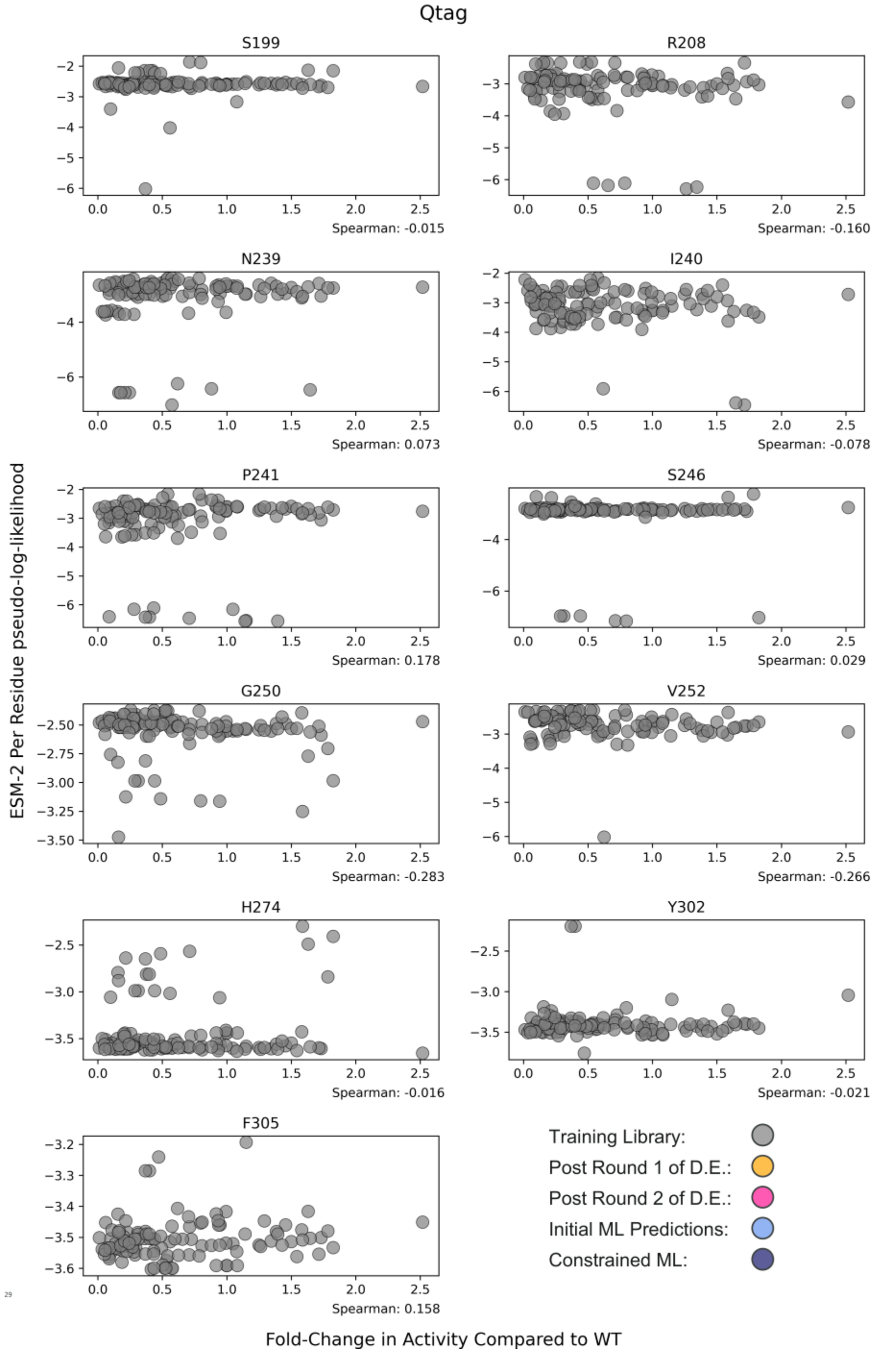


**Supplementary Figure 16. Comparison of zero-shot activity predictions by the pLM, ESM-2 at the residue level against experimental results for the Q-tag peptide substrate.** Per-residue pseudo-log-likelihood values were determined for each sequence using ESM-2 650M.

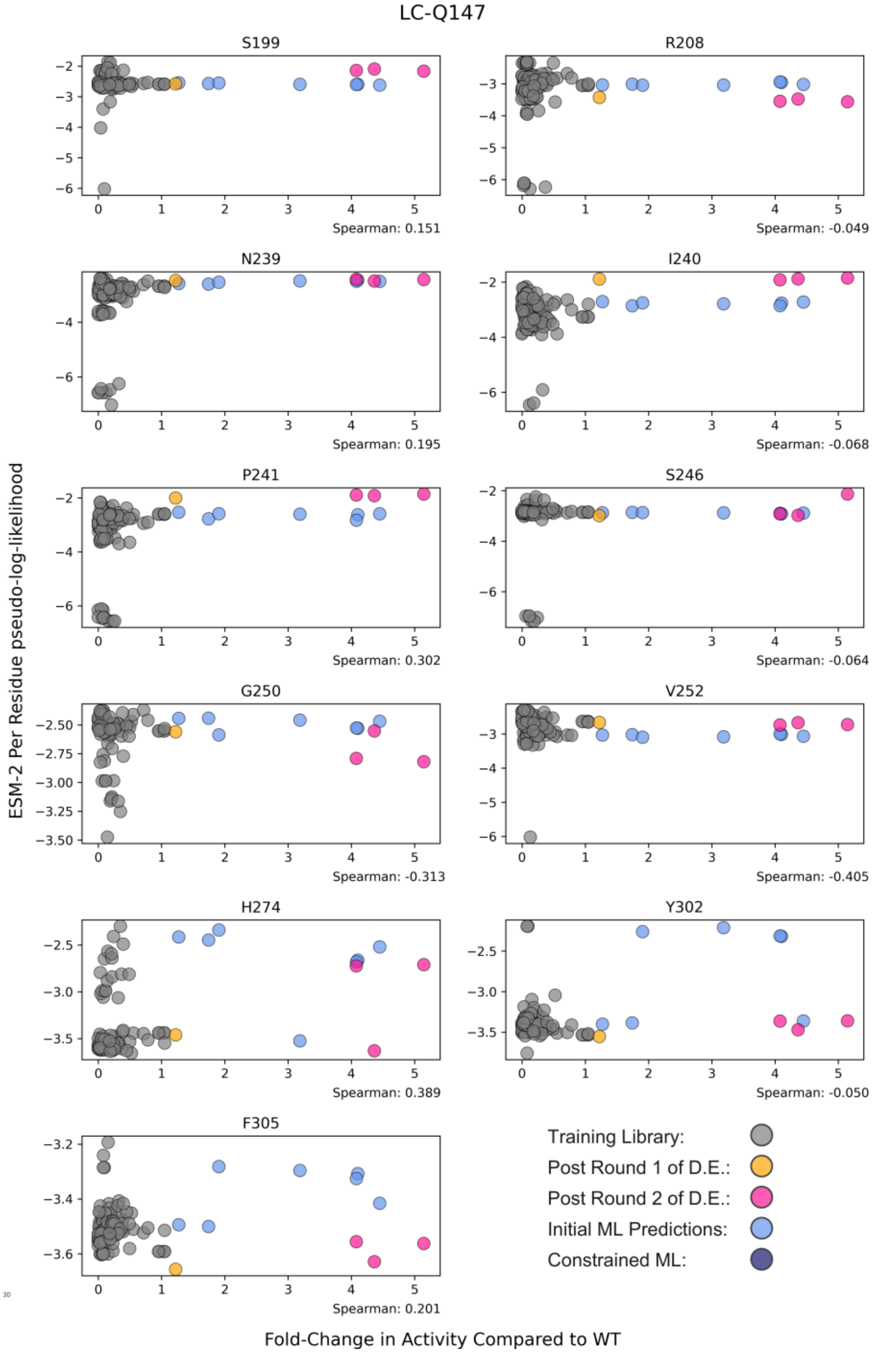


**Supplementary Figure 17. Comparison of zero-shot activity predictions by the pLM, ESM-2 at the residue level against experimental results for the LC-Q147 peptide substrate.** Per-residue pseudo-log-likelihood values were determined for each sequence using ESM-2 650M.

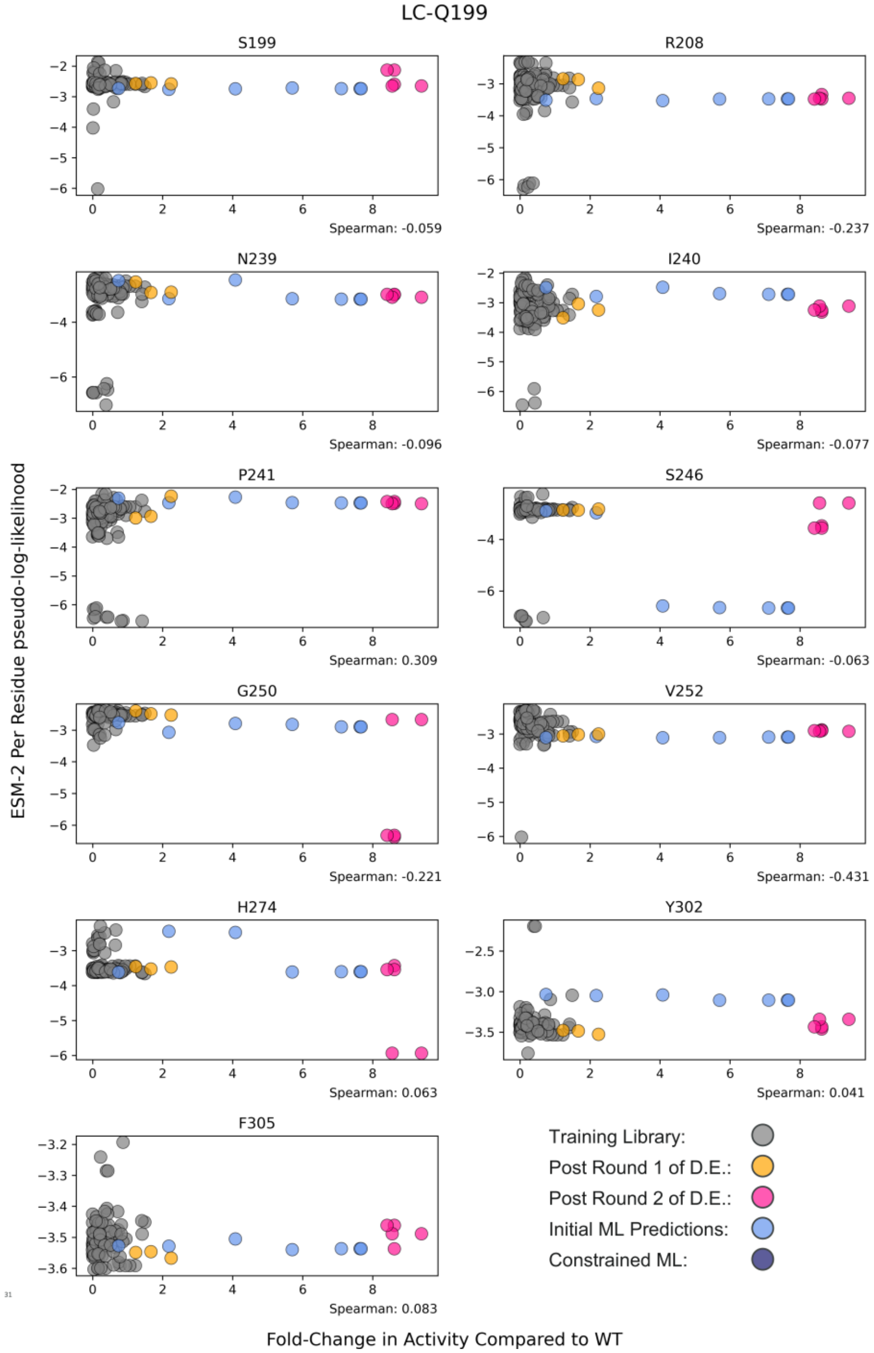


**Supplementary Figure 18. Comparison of zero-shot activity predictions by the pLM, ESM-2 at the residue level against experimental results for the LC-Q199 peptide substrate.** Per-residue pseudo-log-likelihood values were determined for each sequence using ESM-2 650M.

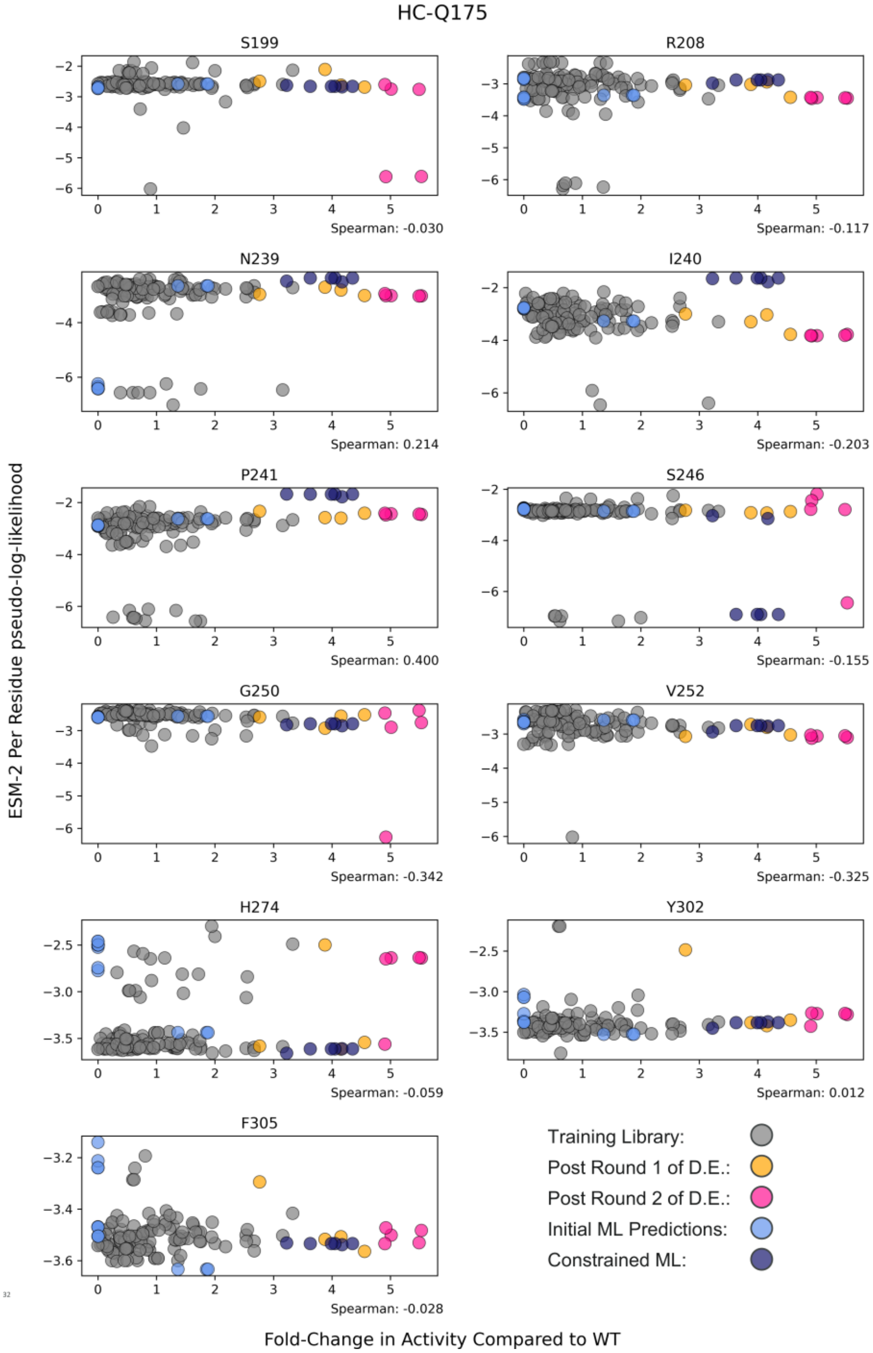


**Supplementary Figure 19. Comparison of zero-shot activity predictions by the pLM, ESM-2 at the residue level against experimental results for the HC-Q175 peptide substrate.** Per-residue pseudo-log-likelihood values were determined for each sequence using ESM-2 650M.

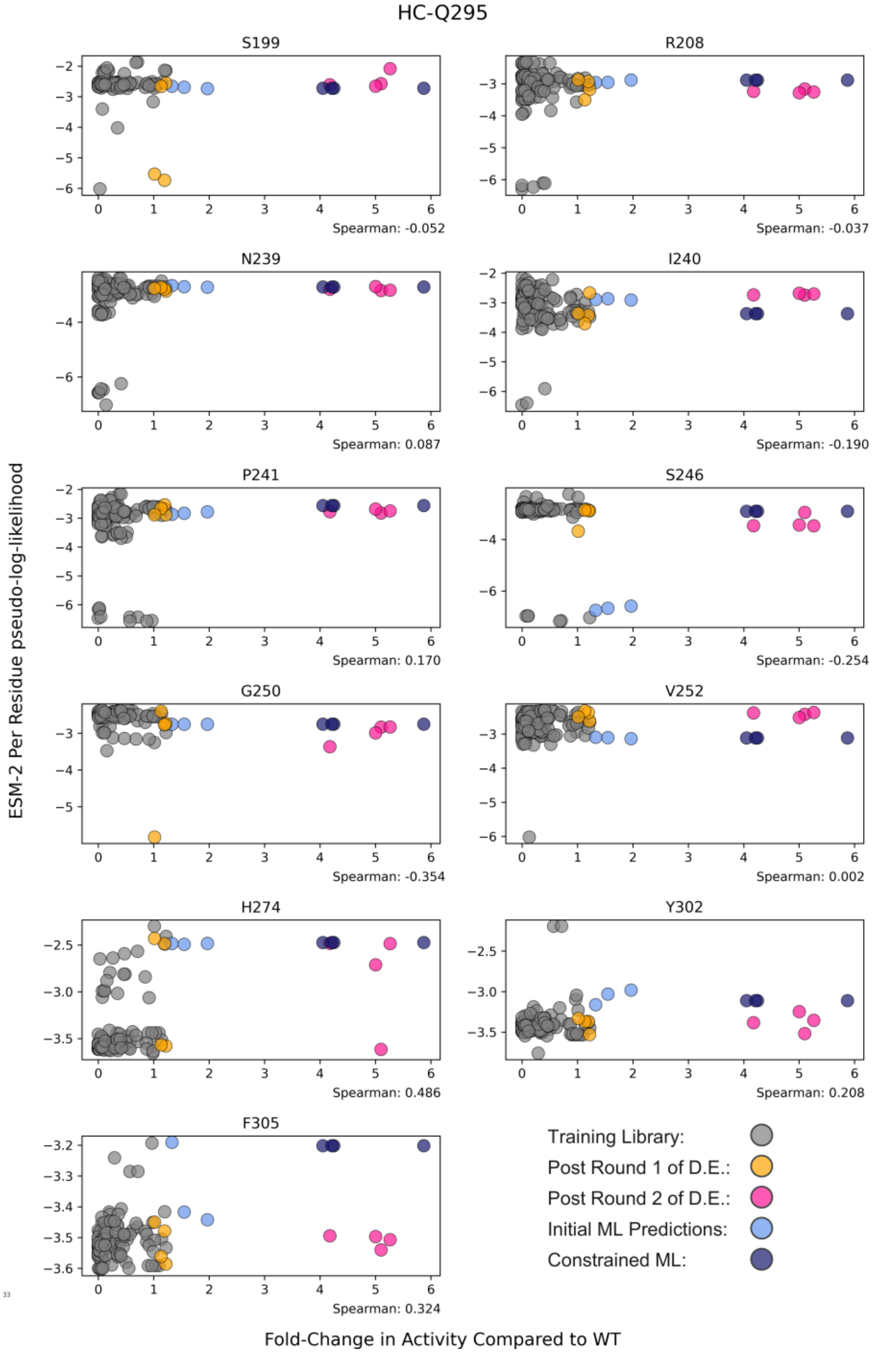


**Supplementary Figure 20. Comparison of zero-shot activity predictions by the pLM, ESM-2 at the residue level against experimental results for the HC-Q295 peptide substrate.** Per-residue pseudo-log-likelihood values were determined for each sequence using ESM-2 650M.

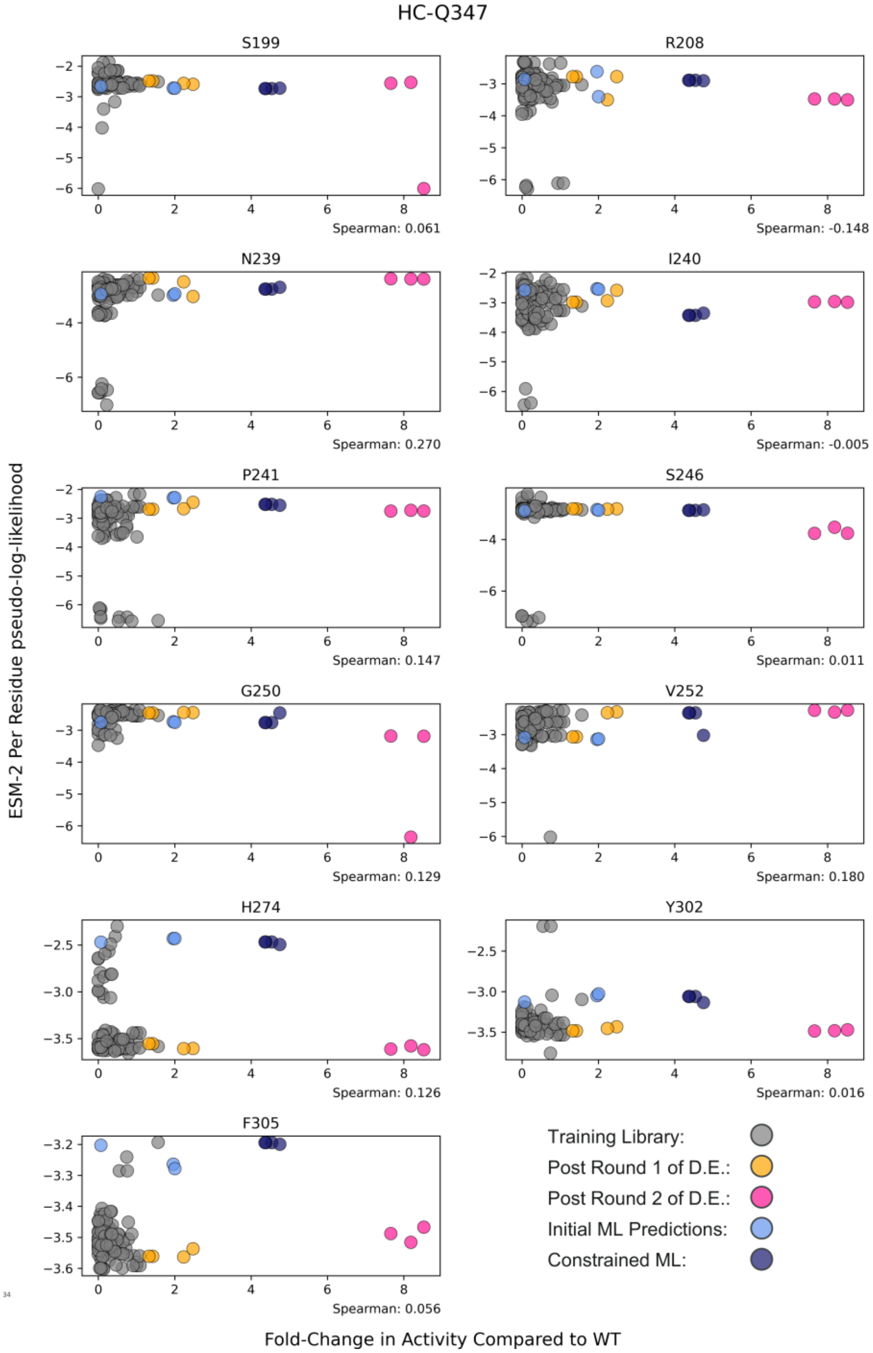


**Supplementary Figure 21. Comparison of zero-shot activity predictions by the pLM, ESM-2 at the residue level against experimental results for the HC-Q347 peptide substrate.** Per-residue pseudo-log-likelihood values were determined for each sequence using ESM-2 650M.

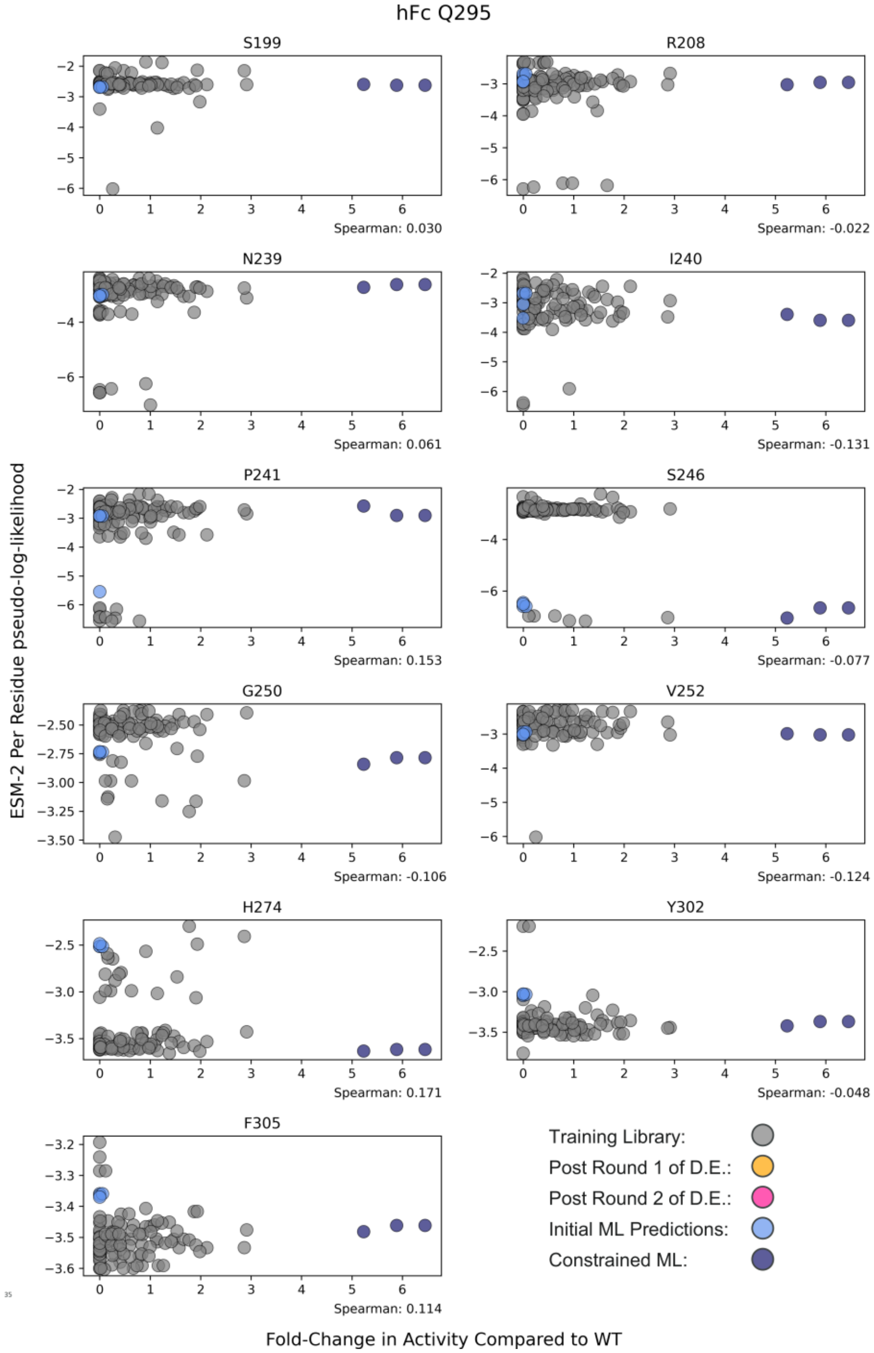


**Supplementary Figure 22. Comparison of zero-shot activity predictions by the pLM, ESM-2 at the residue level against experimental results for the hFc Q295* substrate.** Per-residue pseudo-log-likelihood values were determined for each sequence using ESM-2 650M.

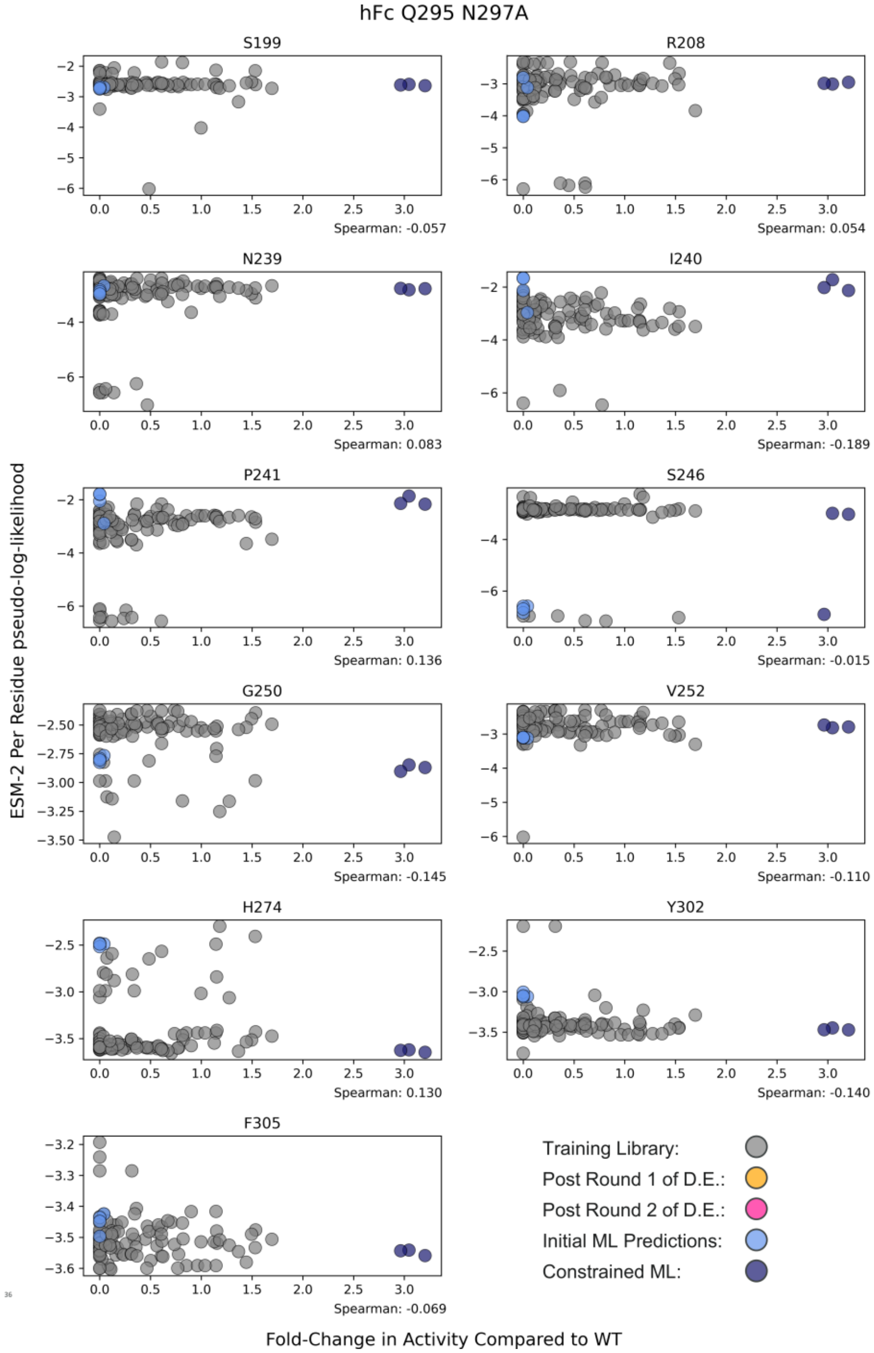


**Supplementary Figure 23. Comparison of zero-shot activity predictions by the pLM, ESM-2 at the residue level against experimental results for the hFc Q295* N297A substrate.** Per-residue pseudo-log-likelihood values were determined for each sequence using ESM-2 650M.

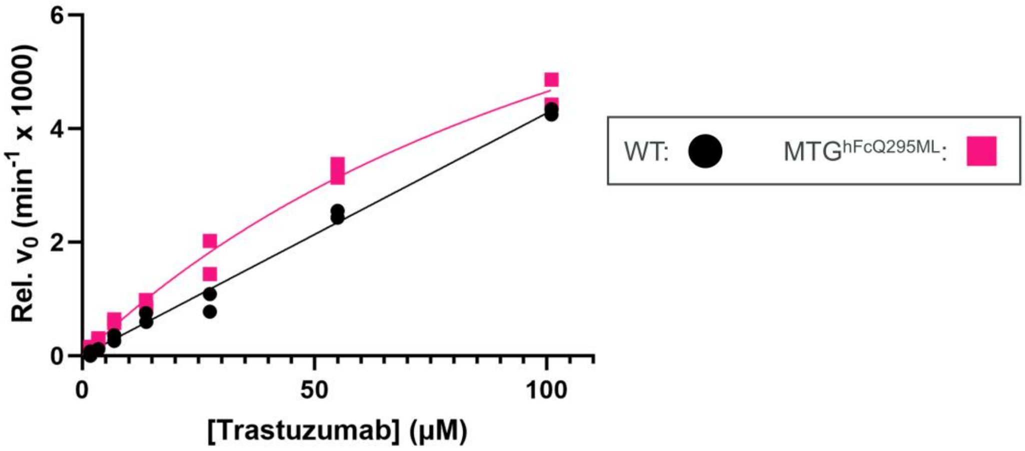


**Supplementary Figure 24. Extended kinetics of MTG variants against trastuzumab using biotin K-tag as the amine donor.**

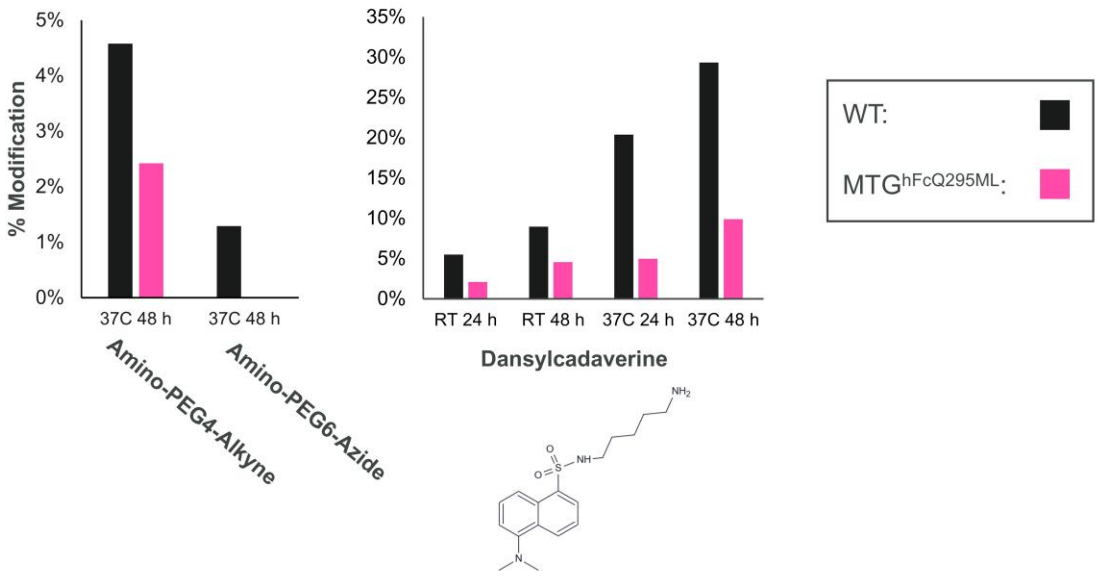



**Supplementary Figure 25. Conjugation of trastuzumab with various amine donors under different conditions.** All reactions were carried out in PBS pH 7.4 with 6.87 µM trastuzumab, 27.5 µM MTG variant, and 275 µM amine donor. Reactions were carried out for the duration and temperature indicated in the graphs. RT = Room temperature.

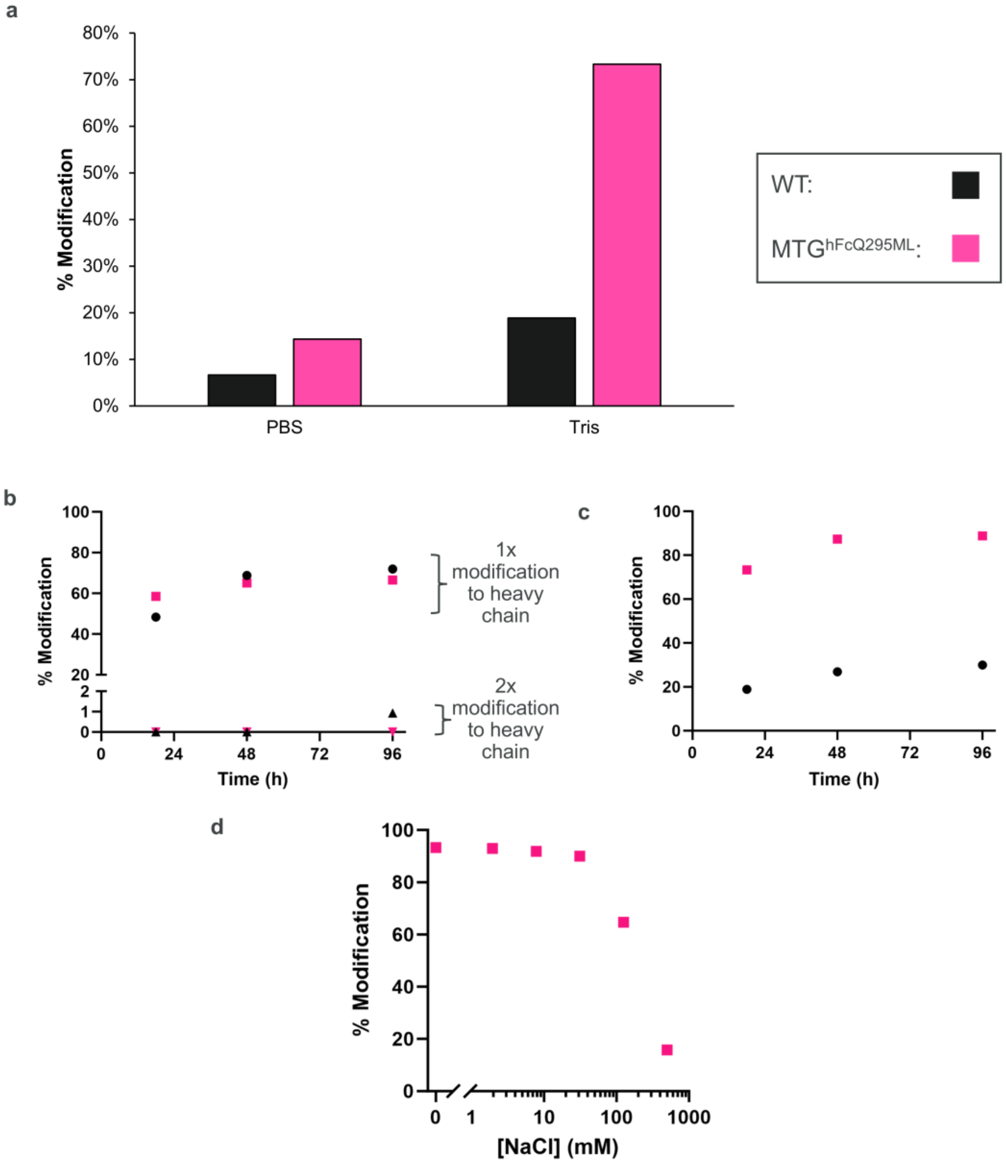



**Supplementary Figure 26. Conjugation of the azido K-tag to trastuzumab under different conditions.** **a**, Reactions were carried out using 6.87 µM trastuzumab, 6.87 µM MTG variant, and 275 µM azido K-tag in the indicated buffer. Reactions were allowed to proceed overnight at 37°C before analysis by LC-MS. In panels b and c, reactions with 6.87 µM trastuzumab and 275 µM azido K-tag were carried out in either PBS pH 7.4 with 27.5 µM MTG (panel **b**) or 20 mM Tris pH 8.0 with 6.87 µM MTG variant (panel **c**) and incubated at 37°C for the indicated durations of time. **d,** Evaluating effects of NaCl on MTG-mediated trastuzumab conjugation. Reactions were carried out using 6.87 µM trastuzumab, 6.87 µM MTG variant, and 275 µM azido K-tag with varying amounts of NaCl dissolved in 20 mM Tris pH 8.0. Reactions were incubated overnight at 37°C before analysis.

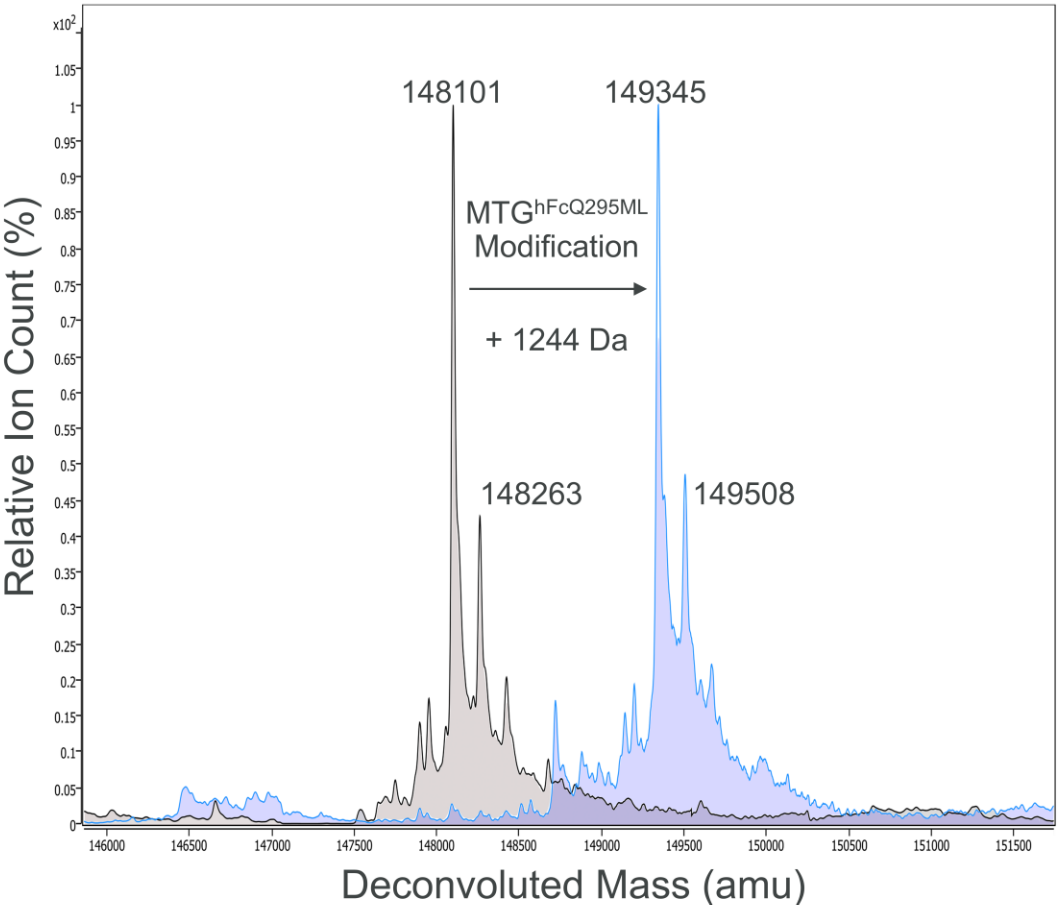


**Supplementary Figure 27. Intact mass spectra of trastuzumab after azido K-tag conjugation using $MTG^{hFcQ295ML}$.** Note expected mass change of 1249 (2 x 624.71) Da after conjugation of azido K-tag to each heavy chain. Additional peak shown corresponds to addition of hexose (+162 Da) to one heavy chain.

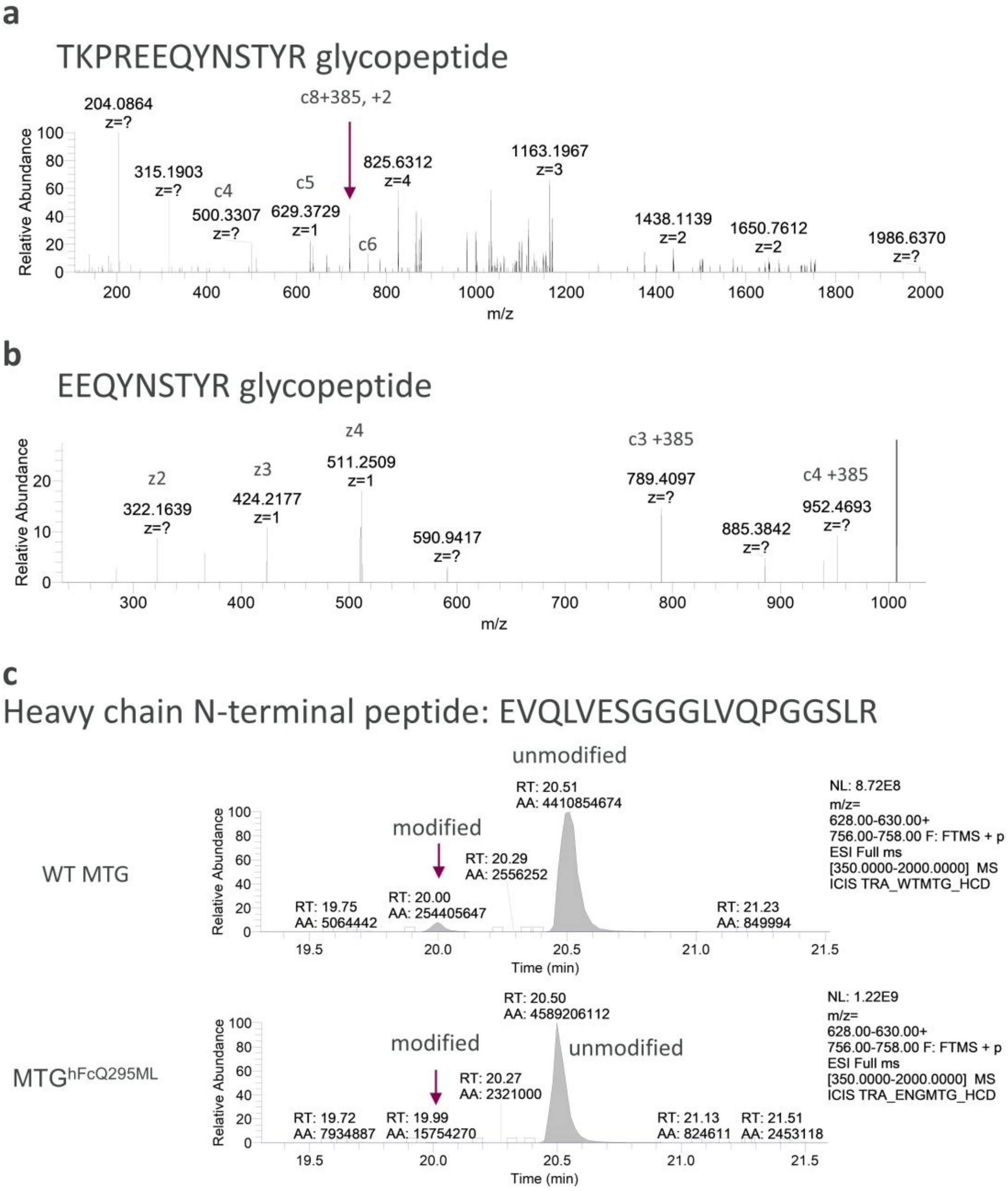


**Supplementary Figure 28. ab,** ETHCD spectra used to determine extent and site of modification at HC-Q295. Peaks for the peptide fragments indicated were determined including the G0F glycan. In panel a, ETHCD fragments show unmodified c fragment ions out to TKPREE and the unmodified z ion for STYR. In panel b, ETHCD fragments show modified c ions for EEQ and EEQY and unmodified z ions for S/T/YR. Peaks corresponding to the modified peptide are not observed in the untreated antibody sample. **c**, Chromatogram showing abundance of peptides corresponding to the modified and un-modified N-terminal heavy chain peptide. HCD fragments confirmed modification at Q3 via modified b ions for EVQ and EVQL and unmodified y ions through SGGLVQPGGSLR.

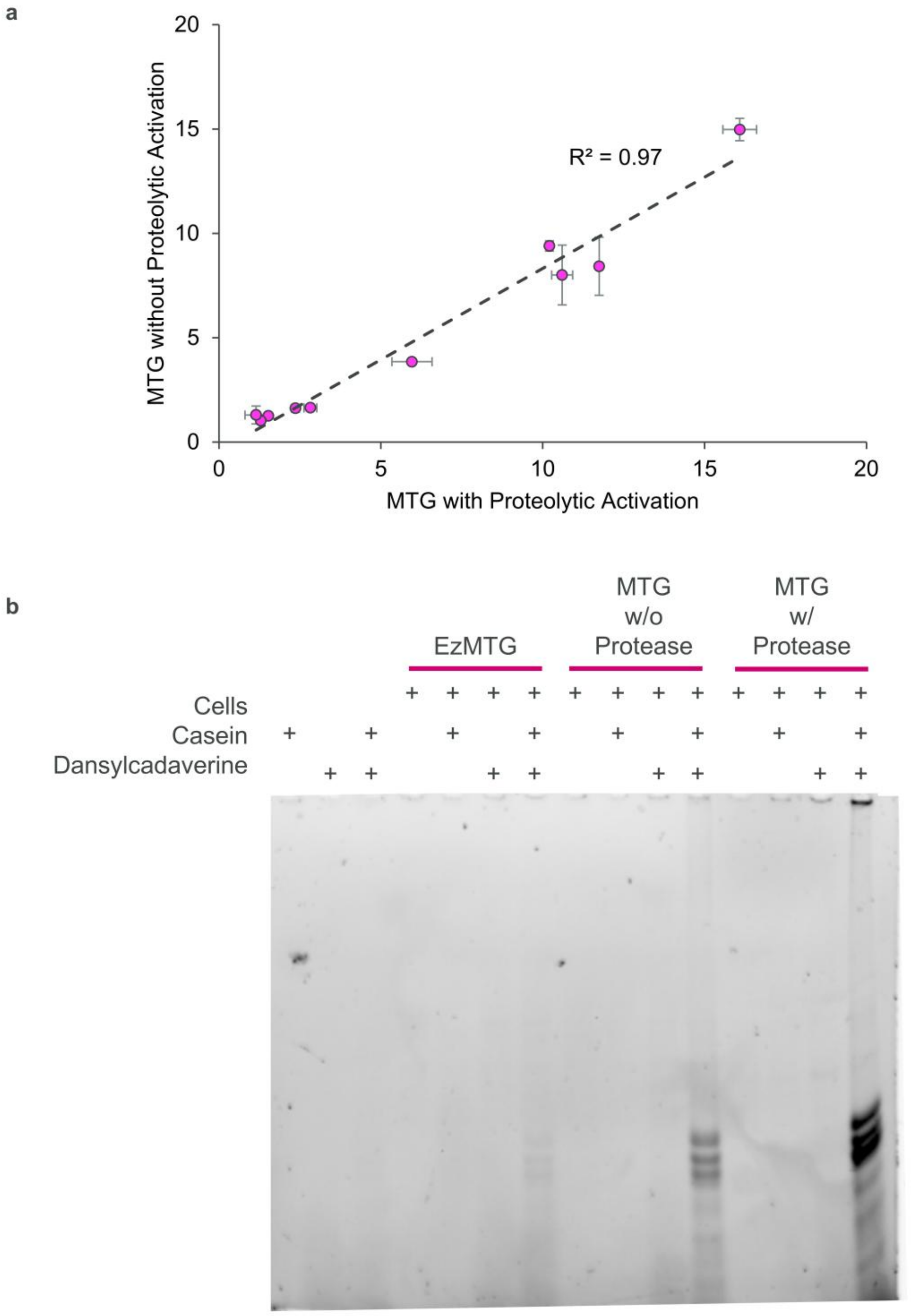


**Supplementary Figure 29. Yeast-expressed MTG does not require proteolytic activation.** **a,** Comparison of activities observed by flow cytometry when cells are pre-incubated with Prescission protease or un-treated. **b,** Labeling of casein with dansylcadaverine using yeast surface expressed MTG. We tested pro-MTG with and without proteolytic activation using Prescission protease along with the constitutively active EzMTG variant (K10D, Y12G).

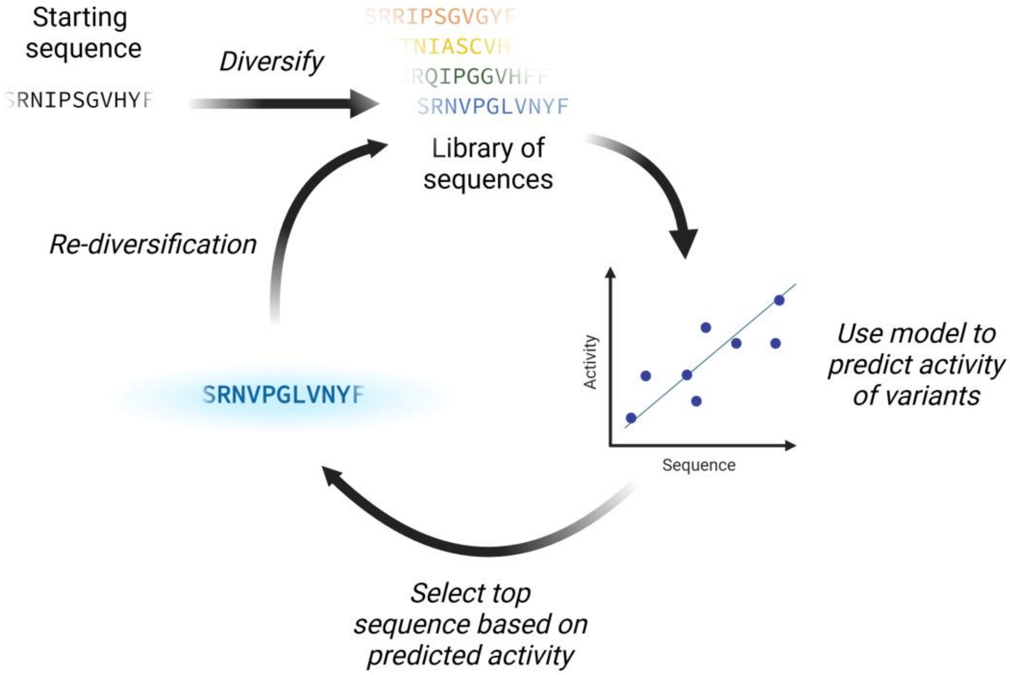


**Supplementary Figure 30. *In silico* directed evolution workflow.**

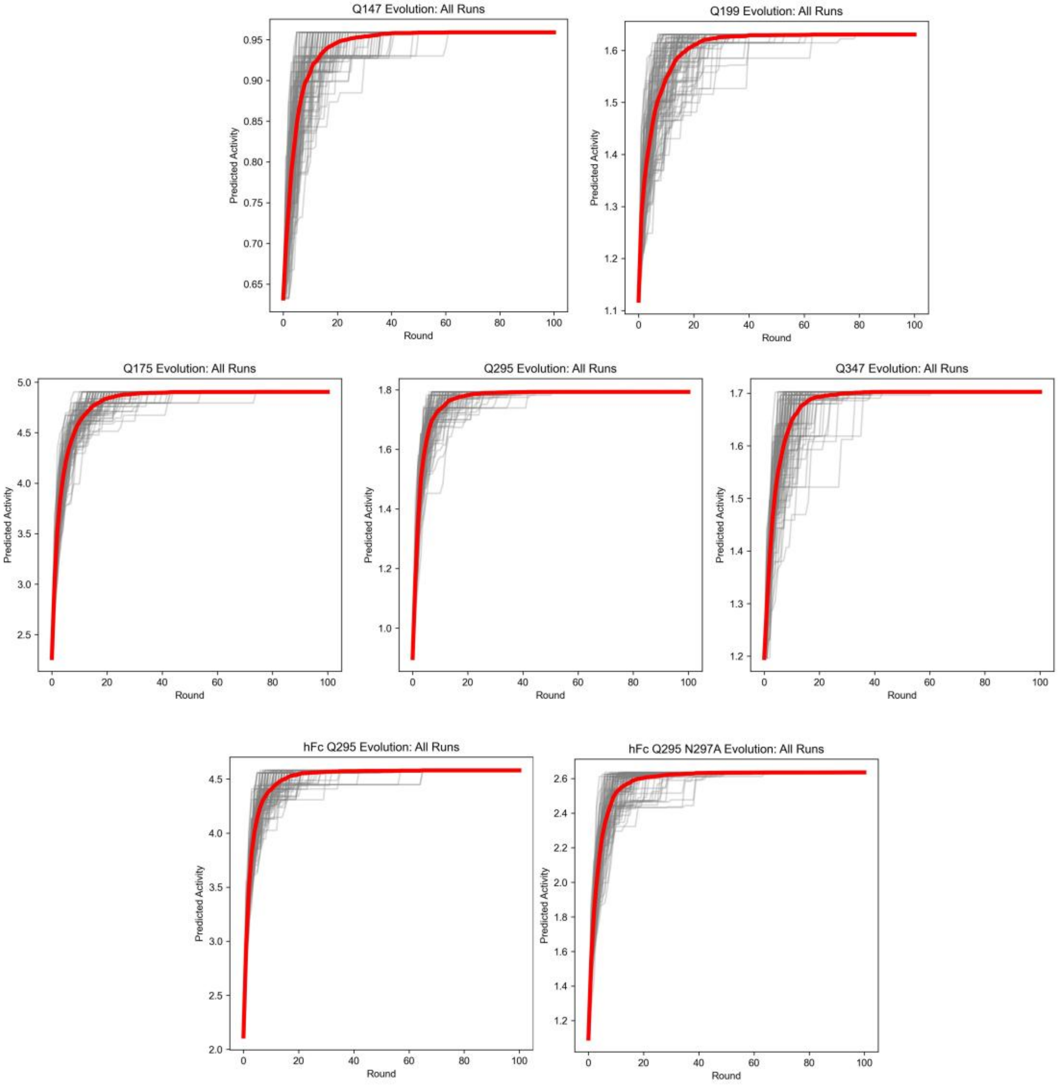



**Supplementary Figure 31. *In silico* directed evolution rapidly identifies putative fitness peaks.** Sequence space of $1.3 \times 10^{11}$ variants was explored using in silico directed evolution. In each round of in silico directed evolution, 100 mutants were generated and scored and the variant with the highest activity was then used as the template for the next round. 100 rounds were performed for each run with 100 runs (black line) being performed for each substrate. Red line indicates mean activity across all runs.

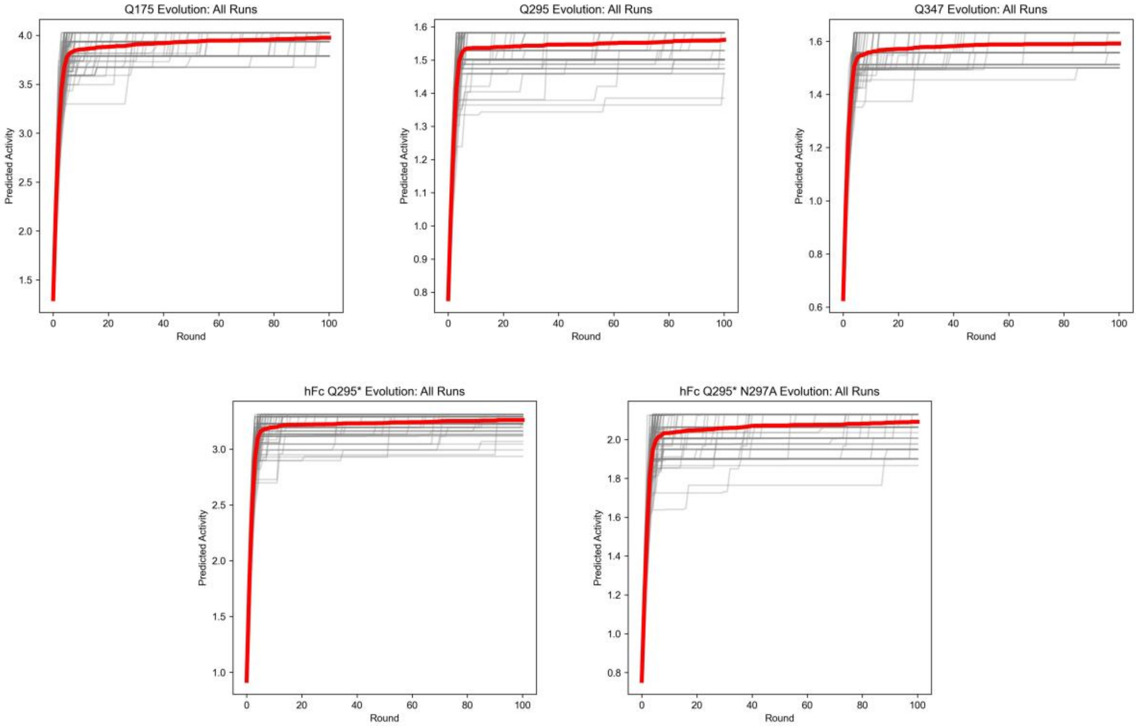


**Supplementary Figure 32. *In silico* directed evolution with mutational limit of 4.** In silico directed evolution was carried out as in Supplementary Figure 30. However, to limit the number of mutations, whenever a mutation was to be introduced which would result in >4 mutations, a reversion to WT mutation was introduced instead.

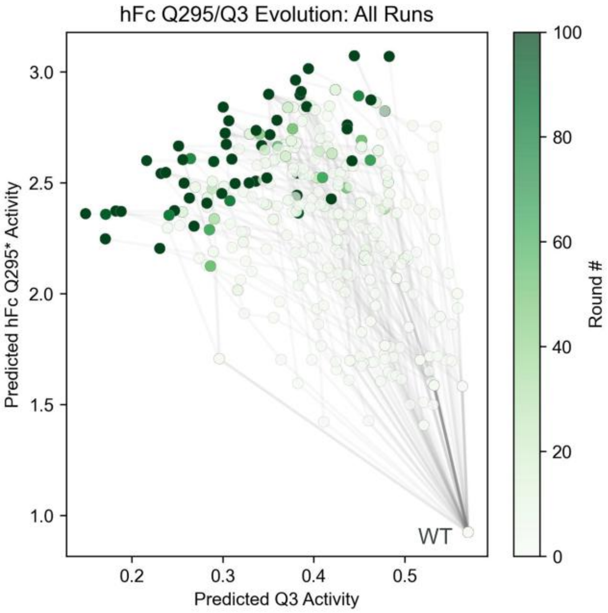


**Supplementary Figure 33. *In silico* directed evolution of MTG variants with enhanced hFc Q295* activity but diminished HC-Q3 activity**. In silico directed evolution was carried out as before. In this case though the clone with the highest hFc Q295* activity that also had lower HC-Q3 activity compared to the parent was selected as the top clone in each round. Gray lines indicate the trajectory for each run. Circles indicate individual mutants which were predicted across the rounds of evolution.
